# Fetal-like Cell-Surface Signatures in Glioblastoma-Associated Myeloid Lineages Reveal Novel Candidate Targets for Precision Therapeutics

**DOI:** 10.64898/2026.12.01.770458

**Authors:** Siddhartha Singh, Rashmi Mishra

## Abstract

Glioblastoma (GBM) is a lethal, treatment-resistant malignancy whose microenvironment is shaped by glioblastoma-associated myeloid cells (GAMs), including microglia and macrophages, which can constitute up to half of the tumour mass. Through immunoregulatory signalling and extracellular matrix (ECM) remodelling, GAMs contribute to the tumour evolution and maintenance. These functions parallel those of immunoregulatory fetal myeloid populations, raising the possibility that GAMs harbour fetal-associated transcriptional programmes and therapeutically accessible cell-surface targets. We hypothesised that identifying these programmes and their surface components could inform selective modulation of tumour-supportive myeloid functions while preserving beneficial immune populations. We investigated this hypothesis across 1,145 primary and recurrent low-grade glioma (LGG) and GBM cases from The Cancer Genome Atlas (TCGA). Differentially expressed genes underwent unbiased Metascape cell-type enrichment analysis; enriched signatures were contextualised using developmental single-cell reference atlases, spatial transcriptomic datasets and normal-tissue expression resources. Fetal-associated cell-type signatures were prominent, particularly in GBM. We developed a Developmental Shift Index (DSI) to summarise fetal-associated enrichment across cohorts. Relative to primary LGG (100%), DSI reached 209.9% in primary GBM and 234.6% in recurrent GBM. Further analyses identified fetal-associated myeloid signatures in the GBM microenvironment, with single-cell and spatial analyses providing context for their distribution within the microenvironment. Computational screening identified 132 candidate surface-associated targets, prioritised using transcriptomic enrichment, prevalence-related measures and pharmacological tractability. The highest-composite-score candidates were VSIG4, CD163, ADORA3, CD74, MS4A6A, FCGR3A, CXCR4, CYBB, MS4A7 and FPR1. These candidates represent complementary myeloid-associated functions that may contribute to immune evasion, myeloid cell accumulation, metabolic adaptation, and tissue remodelling, thereby supporting a tumour-permissive microenvironment. Their pharmacological tractability suggests opportunities for selective pathway blockade, receptor modulation or enhancement of antitumour effector functions, rather than a uniform agonist- or antagonist-based approach. Collectively, these findings identify an oncofetal dimension of GBM microenvironmental organisation and provide an integrative framework for prioritising cell-surface targets for myeloid-informed precision therapy.

## 1. INTRODUCTION

Glioblastoma (GBM) is among the most aggressive primary malignancies of the central nervous system ^1–3^. Under the fifth edition of the WHO Classification of Tumours of the Central Nervous System (WHO CNS5), glioblastoma is classified as an IDH-wildtype, adult-type diffuse glioma (CNS WHO grade 4)^2^. Despite multimodal treatment comprising maximal safe surgical resection, radiotherapy, and temozolomide-based chemotherapy, clinical outcomes remain poor, with limited durable therapeutic benefit^4–6^. Although genomic and transcriptomic investigations have substantially advanced our understanding of GBM-associated oncogenic alterations, tumour evolution, and cellular states, therapeutic approaches directed predominantly at tumour-intrinsic abnormalities have not overcome the challenges of disease progression and recurrence^3,7–9^. These limitations highlight the need to investigate tumour-extrinsic determinants of GBM biology, particularly the cellular and molecular interactions within the tumour microenvironment (TME) that contribute to disease progression, immune evasion, and therapeutic resistance^4,9–11^.

The GBM TME represents a heterogeneous and dynamically organised ecosystem comprising malignant cells, immune populations, vascular components, stromal elements, and the extracellular matrix (ECM)^4,12,13^. Among its immune constituents, glioblastoma-associated microglia and macrophages (GAMs) constitute a major cellular population and, in certain contexts, account for a substantial proportion of the tumour mass, approaching 50%^11–13^. Through reciprocal interactions with malignant cells and other microenvironmental components, GAMs influence tumour development and progression by modulating inflammatory and immunosuppressive signalling, ECM remodelling, metabolic adaptation, and tissue organisation^4,9,11,13^. Importantly, GAMs do not represent a functionally homogeneous population but comprise diverse and plastic myeloid states influenced by cellular origin, including brain-resident microglia and bone marrow-derived macrophages (BMDMs), as well as recruitment and signals from distinct tumour-associated niches^4,10,13,14^. This cellular and functional heterogeneity enables GAMs to participate in multiple aspects of GBM biology, positioning them as important regulators of tumour–microenvironment interactions and potential therapeutic targets^4,11–13^.

However, therapeutic strategies involving indiscriminate GAM depletion or broad suppression of myeloid populations present substantial biological and therapeutic challenges ^11,13–15^. Microglia and macrophages perform essential physiological functions, including neural homeostasis, immune surveillance, tissue repair, and clearance of cellular debris ^13,14,16^. Consequently, interventions that fail to distinguish tumour-associated myeloid states from their physiological counterparts may compromise beneficial immune and tissue-maintenance functions^13,14,17^. Furthermore, the cellular heterogeneity, phenotypic plasticity, and adaptive or compensatory responses of myeloid populations may further restrict the efficacy and specificity of such interventions^4,11,13,15^. A more selective therapeutic approach, therefore, requires identifying molecular features that distinguish disease-associated myeloid populations from physiologically maintained cellular states^4,10,13,18^. Defining these features could provide opportunities to target tumour-associated functions or selectively reprogramme pathogenic myeloid states while preserving their essential homeostatic activities^13,17^.

Despite growing recognition of the importance of microenvironmental cellular heterogeneity in GBM, the therapeutically relevant transcriptional signatures and associated programmes underlying disease-related cellular remodelling remain incompletely understood^4,10,13^. In particular, it remains insufficiently explored whether glioma progression and recurrence are accompanied by the enrichment of transcriptional signatures/programmes that extend beyond conventional annotations of established cell types and activation states^4,7,9^. Comparative interrogation of cell-type-associated transcriptional signatures across low-grade glioma (LGG) and high-grade GBM, including primary and recurrent disease, could therefore reveal previously under-recognised patterns of cellular representation and molecular reprogramming^9,19^.

In this context, developmental biology provides a complementary conceptual framework for interpreting these potentially unexplored transcriptional programmes^3,20^. Recent breakthroughs in single-cell transcriptomics have introduced a paradigm shift: cancer progression frequently mirrors conserved embryonic and fetal developmental trajectories ^7,18,20^. This process-termed **oncofetal reprogramming** or **“immune fetalization“**—posits that malignant cells secrete developmental morphogens, lipid mediators, and growth factors that actively regress surrounding mature stromal and immune elements into primitive, fetal-like functional phenotypes ^18,21,22^. During early mammalian development, fetal macrophages and perivascular stromal populations are intrinsically programmed to facilitate rapid tissue morphogenesis, physiological angiogenesis, matrix remodeling, and, crucially, maternal-fetal immunological tolerance^16,18,23^. Several of these biological processes also characterise tumour-associated microenvironments, and developmental transcriptional programmes have been implicated in the molecular plasticity and progression of multiple malignancies ^21,22,24^. These observations suggest that tumour-associated cellular populations may acquire or enrich for transcriptional features resembling those observed in developmental reference populations^4,18^. Importantly, the detection of fetal-associated gene signatures within adult tumours does not establish the presence of bona fide fetal cells, developmental lineage conversion, or reversal of cellular identity^18,21^. Rather, such signatures may reflect the re-emergence or enrichment of shared molecular programmes associated with particular developmental and tumour-associated cellular states^18,22,24^. Consequently, determining their cellular relevance requires integrating cell-type enrichment analyses with developmental single-cell reference atlases and complementary single-cell and spatial transcriptomic evidence^10,18^. Equally important, identifying candidate therapeutic targets within these programmes requires consideration of their expression in normal tissues, since developmental or tumour-associated molecular signatures alone do not establish tumour selectivity or therapeutic suitability^17,18,22^.

Hence, we hypothesised that glioblastoma cells co-opt these ancestral developmental programmes to re-create a privileged, immunotolerant fetal niche, thereby evading host immune surveillance and sustaining invasive growth^3,7,18,21,22^. Fetal-associated transcriptional programmes could be retained or enriched in specific tumour-associated cellular populations, particularly myeloid lineages, and may encompass cell-surface-associated molecular features with potential therapeutic relevance^4,13,18,22^. We further considered that these signatures could exhibit differential representation across glioma subtypes and disease stages, reflecting differences in the molecular organisation of the tumour microenvironment^4,9,10,19^. Investigating this predefined hypothesis required an integrated analytical framework combining cell-type-associated transcriptional enrichment, developmental single-cell reference atlases, and complementary single-cell and spatial transcriptomic evidence to establish the cellular context and biological relevance of the identified signatures^4,10,13,18^.

In this study, **the uniqueness and conceptual novelty of the inquiry lie in our investigation of** cell-type-associated transcriptional alterations across four glioma cohorts representing primary and recurrent LGG and GBM^19^. Following differential gene expression analysis, we employed exploratory Metascape-based cell-type enrichment analysis and identified **385 unique cellular transcriptional signatures** associated with cellular remodelling across four distinct clinical states: Primary Low-Grade Glioma (LGG), Recurrent LGG, Primary Glioblastoma (GBM), and Recurrent GBM^11^. This cross-cohort design enabled us to trace the precise trajectory of microenvironmental regression from low-grade homeostatic baselines to high-grade “fetal-like” states. We subsequently integrated developmental single-cell reference atlases and a **Developmental Shift Index (DSI)** to investigate and **quantify fetal-associated enrichment patterns,** rather than relying on qualitative cell-type cataloguing. DSI is a novel quantitative metric that formalises the stoichiometric balance between adult homeostatic/progenitor states and primitive fetal programs across disease progression, enabling the quantitative index of microenvironmental fetalization. Complementary single-cell and spatial transcriptomic datasets were further examined to contextualise these signatures within specific cellular populations and their microenvironmental distribution. Finally, we extended this analysis towards **therapeutic target discovery by identifying and prioritising candidate cell-surface-associated molecules**, incorporating tumour-associated expression, representation within developmental signatures, normal-tissue expression, and pharmacological tractability. Through this integrated analytical framework, we sought to investigate the relationships among fetal-like transcriptional programmes, GBM-associated myeloid populations, and potentially actionable cell-surface signatures, rather than non-selectively ablating immune populations. By linking fetal-like surface markers directly to clinical-stage monoclonal antibodies (mAbs), antibody-drug conjugates (ADCs), CAR-T cell platforms, and small molecules, using druggability scores and exploratory ligand-receptor docking, we provide a blueprint for selective microenvironmental normalisation-re-educating immunosuppressive fetal states toward adult, immunocompetent phenotypes.

Therefore, by integrating fundamental developmental neuro-immunology, rigorous computational metrics, and actionable clinical oncology, this study provides a basis for identifying previously underappreciated developmental features of the glioma microenvironment and for prioritising candidate molecular vulnerabilities to inform the development of more selective, myeloid-informed precision therapeutic strategies.

## 2. MATERIALS AND METHODS

### 2.1. Data sources, Primary cohort Processing and Differential Gene-Expression Analysis

Bulk RNA-sequencing profiles and clinical annotations were accessed from The Cancer Genome Atlas (TCGA; https://www.cancer.gov/about-nci/organization/dcb/research-programs/past-programs/tcga) through the UCSC Xena Browser (https://xenabrowser.net/; accessed on September 26, 2025) ^19,25^. The original TCGA-LGG and TCGA-GBM dataset labels and sample-type annotations were used to define four analytical groups: primary low-grade glioma (LGG; n = 516), recurrent LGG (n = 14), primary glioblastoma (GBM; n = 602), and recurrent GBM (n = 13), comprising **1,145 reported tumour expression profiles**. Non-neoplastic brain tissue profiles (n=6 from TCGA GBMLGG and n=12 from TCGA GBM cohorts) served as the reported reference group. The cohort definitions and available clinical annotations are summarized in **Table 1** and Clinical Data detailes are provided in **Supplementary Materials S1 and S2.**

**Table 1.** Reported transcriptomic cohort composition.

| Cohort | Reported expression profiles (n) | Original TCGA label |
|---|---|---|
| Primary LGG | 516 | TCGA-LGG |
| Recurrent LGG | 14 | TCGA-LGG |
| Primary GBM | 602 | TCGA-GBM |
| Recurrent GBM | 13 | TCGA-GBM |

Each tumour cohort was compared with non-neoplastic reference samples using the UCSC Xena differential-expression analysis tool, which is adapted from the Ma’ayan laboratory’s Bulk RNA-seq analysis Appyter (https://appyters.maayanlab.cloud/#/Bulk_RNA_seq). The pipeline employed limma-voom (Linear Models for Microarray Data–variance modelling at the observational level) to identify differentially expressed genes (DEGs)^25–28^. The exported tables showing DEGs contained log2 fold change (log₂FC), average expression (AveExpr), moderated test statistics (t), nominal *p*-values (P.Value), Benjamini–Hochberg-adjusted *p*-values (adj.P.Val), and log-odds statistics **(B) (see Supplementary Material S3).**

### 2.2. Cell-Type Enrichment and Developmental Annotation

Cell-type signature enrichment was performed independently for each cohort using Metascape (version 3.5; https://metascape.org/gp/index.html ; accessed on October 6, 2025) ^11^. The submitted upregulated gene lists were selected from the cohort-specific differential-expression outputs using log_2_FC > 1.5 and nominal *p* < 0.05. The available cell-type-associated reference annotations were queried **without restricting the initial screen to fetal-developmental gene sets.** The cohort-specific enrichment outputs and nominal enrichment *p*-values are supplied in **Supplementary Material S4**. The negative logarithm of the nominal *p*-value, −log_10_(P), was retained as a measure of overrepresentation significance, not cell abundance.

Inspection of these results highlighted fetal- and embryonic-associated reference signatures, motivating an atlas-informed developmental annotation step. The four cohorts together yielded 844 cohort-specific (pLGG, rLGG, pGBM, and rGBM) enriched-term records representing **385** unique signatures **(Supplementary Material S5).** Repeated occurrences of the same signature in different cohorts were preserved as separate cohort-specific enrichment records, while each unique signature received one reference annotation. Utilizing reference frameworks from high-resolution single-cell human developmental atlases (including the Descartes Fetal Cell Atlas ^20^, Fan Embryonic Cortex Atlas ^29^, and Zhong Prefrontal Cortex Atlas ^30^, signatures were mapped – First, signatures were assigned to five major biological macro-compartments: Immune, Neural/Glial, Stromal/Mesenchymal, Vascular/Endothelial, and Epithelial/Other. Second, a hierarchical keyword-matching algorithm assigned each signature a developmental maturity state: Fetal/Immature (e.g., embryonic, yolk-sac, progenitor) and Adult/Mature (e.g., homeostatic, differentiated, resting). This curated Master Annotation Atlas **(Supplementary Material S6)**

### 2.3. Developmental Signature Enrichment and Developmental Shift Index

For each clinical cohort ‘**c’ (pLGG, rLGG, pGBM, and rGBM)**, enriched signatures were mapped to the developmental labels in the master annotation. The cumulative enrichment score ‘**E’** for category ‘**k’** ( Fetal , Adult) was defined by summing the negative logarithms of the nominal Metascape enrichment *p*-values[-log10(p)] for terms assigned to that category:

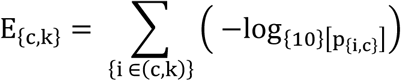

The resulting Fetal/Embryonic volume is denoted **F(c)**. A complementary descriptive matrix was calculated:

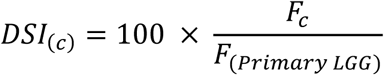

The **Developmental Shift Index (DSI)** thus expresses cumulative fetal-associated enrichment relative to primary LGG, assigned a baseline of 100%. For example, if in **recurrent GBM cohort**, the cumulative fetal-associated enrichment score was calculated by summing the −log₁₀(p) values of all signatures classified as Fetal/Embryonic, yielding **F(c) = 2,494.3**. For the baseline-normalized DSI, the recurrent GBM fetal score was divided by the primary LGG fetal score **(1,063.2)** and multiplied by 100, yielding **DSI = (2,494.3/1,063.2) × 100 = 234.60%.** Thus, recurrent GBM exhibited approximately a 2.35-fold higher cumulative fetal-associated enrichment than primary LGG, reflecting the magnitude of the enrichment score rather than the proportion of fetal-like cells within the tumour. Again, if the baseline-normalized values were **100.00% for primary LGG, 8.45% for recurrent LGG, 209.89% for primary GBM, and 234.60% for recurrent GBM.** A DSI of 209.89% corresponds to 2.0989 times the primary-LGG fetal-associated score, or an increase of 109.89% relative to that baseline; it does not indicate that 209.89% of tumour cells are fetal-like.

Where individual term-level comparisons were displayed, signature divergence was defined as the difference in the respective −log_10_(p) scores between a specified GBM and LGG cohort, Δ*S_i_* = *S*_(*i*,*GBM*)_ − *S*_(*i*,*LGG*)_. For example, for the *ZHONG PFC C1 OPC* signature, the −log₁₀(p) enrichment scores were **72.76 in GBM** and **58.00 in LGG**. Signature divergence was therefore calculated as **Δ = 72.76 − 58.00 = +14.76**. The positive value indicates stronger statistical enrichment of this signature in the specified GBM cohort relative to the corresponding LGG cohort, whereas a negative value would indicate stronger enrichment in LGG. Cohort-specific score contributions and calculations were reconstructed from the **annotations in Supplementary Material S4 and S6, with the** outputs in **Supplementary Material S7**. Because cumulative significance scores depend on the number and overlap of retained terms and on the properties of the submitted gene lists, **DSI was treated as a descriptive enrichment index, not as a direct measure of cellular reprogramming, lineage conversion, or the fraction of fetal-like cells.**

To examine developmental immune signatures, the enriched immune-associated terms were extracted from the curated immune atlas **(Supplementary Material S5)** and classified as fetal/immature or adult/mature using the developmental annotations in Supplementary Material S6. For each clinical cohort, the numbers of enriched signatures in both developmental categories were calculated. Fetal-associated myeloid enrichment was quantified using a **Cumulative Statistical Enrichment Score (CSES),** calculated as the sum of −log₁₀(nominal Metascape enrichment *p*-values) across the curated fetal-associated myeloid terms. The analysis included 26 signatures annotated as fetal/embryonic and assigned to myeloid lineages, excluding non-myeloid, unspecified-lineage, and progenitor-only terms not retained in the curated CSES set. The ten highest-scoring fetal-associated myeloid signatures were ranked by the sum of their primary- and recurrent-GBM enrichment scores, and their individual contributions were compared between the two cohorts **(Supplementary Materials S4, S5, and S7).**

To investigate immune-associated functional programmes, enriched immune signatures were further grouped into two descriptive categories using a predefined keyword-based classification of their reference annotations. Signatures containing *macrophage*, *microglia*, *myeloid*, or *monocyte* were assigned to the immunosuppressive/remodelling-associated category, excluding progenitor-labelled terms. Signatures containing *NK cell* or *CD8* were assigned to the proinflammatory/cytotoxic-associated category, excluding NKT-labelled terms. Signatures not meeting either criterion were retained as other/unclassified. This classification identified 36 immunosuppressive/remodelling-associated and nine proinflammatory/cytotoxic-associated reference signatures across the curated immune atlas. For each cohort, cumulative enrichment scores were calculated separately by summing the −log₁₀(nominal enrichment *p*-values) of the corresponding enriched signatures, irrespective of developmental maturity. These operational categories were used to compare transcriptional signature enrichment and were not treated as direct measurements of cellular polarization or immune function. The complete annotations, term-level scores, and cumulative calculations are provided in **Supplementary Materials S5 and S7.**

### 2.4. Signature-Guided Candidate Surfaceome

To connect the developmental signature landscape with potential cell-surface-directed interventions, candidate genes were assembled through a signature-guided curation strategy focused on fetal-associated myeloid and stromal reference programs identified in the enrichment analysis (**Supplementary Materials S4–S6**). This approach was not defined solely by a universal minimum tumour-versus-normal fold-change threshold. Candidate annotations were cross-referenced with the Human Protein Atlas membrane-proteome resource (THPA; https://www.proteinatlas.org/humanproteome/tissue/membrane+proteome), Cell Surface Protein Atlas (CSPA; https://ngdc.cncb.ac.cn/databasecommons/database/id/4128 ), Gene Ontology plasma membrane term GO:0005886 (https://www.ebi.ac.uk/QuickGO/term/GO:0005886), and published surfaceome resources (https://doi.org/10.1155/2016/8346198) all accessed on December 12^th^, 2025 **(Supplementary Material S8)** ^31–35^.

To minimize the risk of systemic autoimmune toxicity, widely expressed Major Histocompatibility Complex (MHC) molecules, **HLA-A, HLA-B, HLA-C, HLA-DMA, HLA-DMB, HLA-DOA, HLA-DPA1, HLA-DPB1, HLA-DQA1, HLA-DQA2, HLA-DQB1, HLA-DRA, HLA-DRB1, and HLA-DRB5,** were excluded during target selection. This exclusion also helped distinguish fetal-like myeloid signatures from signals associated with general immune cell infiltration. Such HLA-related signals may reflect immune cell abundance rather than developmental reprogramming of the tumour microenvironment.

### 2.5. Three-Pillar Computational Target Prioritization

The curated surfaceome candidates were prioritized using a study-specific, equally weighted composite index integrating (i) primary-GBM log_2_ fold change, (ii) fetal-associated immune-signature frequency, and (iii) a curated drug–gene interaction evidence score (**Supplementary Materials S8–S11**).

Drug–gene interaction annotations were collected using the Drug–Gene Interaction Database (DGIdb; https://dgidb.org/; accessed on April 11, 2026). For more details see https://dgidb.org/about/overview/introduction. The custom raw druggability score for candidate ‘**i’** was defined as R_(i)_ = I_(i)_ + B_(i)_, where I_(i)_ is the number of recorded drug–gene interactions and B_(i)_ is a study-assigned bonus of 15 for an entry categorized as associated with an FDA-approved drug; investigational and novel/untapped entries received B_(i)_ = 0. A 1–10 score was calculated as 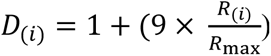, with R_(max)_ = 143 in the **Supplementary material S10 scoring table. The category “FDA-approved drug association” is not equivalent to regulatory approval of the gene target, a proposed intervention, or treatment of GBM**.

Each of the three input dimensions was subsequently normalized to a 0–100 scale within the candidate set:

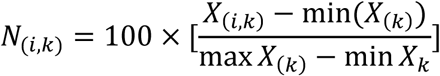

The reported composite repositioning score was defined as:

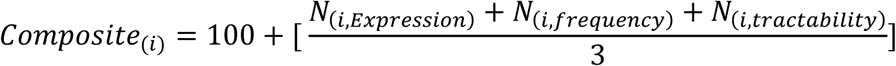

Where, X _(i,k)_ is the original, un-normalized measurement for candidate ‘i’ on input dimension k(where k is expression, frequency, or tractability), min (X _k_ ) and max(X _k_) are the lowest and highest raw values observed for dimension ‘k’ across the entire candidate set. N_(i,k)_ (Normalized Score): The rescaled value of X_(i,k)_ mapped onto a 0 – 100 scale using min-max normalization. A score of 0 corresponds to the minimum raw value in the candidate set, and 100 corresponds to the maximum.

For example, if ADORA3 exhibited a primary-GBM log₂ fold change of **1.69** and appeared in **3 fetal-associated immune signatures**. DGIdb annotations identified **128** drug–gene interactions and an FDA-approved drug association bonus of 15, yielding a raw druggability score of **R = 128 + 15 = 143**. This was converted to a 1–10 score as 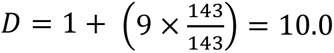.

The three components were subsequently normalized to a 0–100 scale using the minimum and maximum values across the candidate set:

**(i) Expression:**

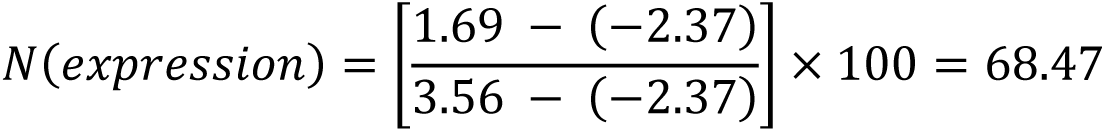

**(ii) Fetal-associated immune-signature frequency:**

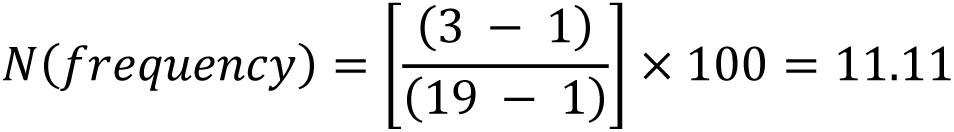

**(iii) Druggability:**

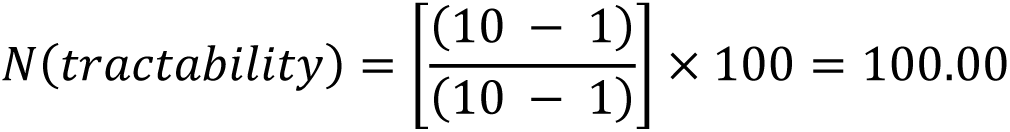

Finally, the equally weighted composite repositioning score was calculated as:

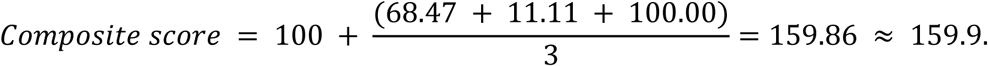

Thus, ADORA3 received a composite score of **159.9**, reflecting its combined transcriptional enrichment, developmental-signature representation, and pharmacological interaction evidence within the study-specific prioritisation framework

The additive offset of 100 changes the displayed scale but not the rank order. Scores were ranked in descending order, as documented in **Supplementary Material S11**; the leading reported candidates were reported in **Result Section 3.5**. Equal weighting and the FDA-association bonus are explicit analytical choices, not empirically optimized predictors of therapeutic benefit.

### 2.6. Developmental Expression Profiling and Systemic Toxicity Profiling

Developmental expression profiles were generated from downloaded BrainSpan Atlas of the Developing Human Brain expression and metadata matrices (Allen Institute for Brain Science; https://www.brainspan.org/; accessed on June 26, 2026)^36^. Candidate genes were mapped by gene symbol to expression-matrix row metadata, and samples were grouped into eight ordered age categories spanning eight post-conception weeks to forty years. A Python workflow using **pandas, NumPy, Matplotlib, and Seaborn** plotted the arithmetic mean of the supplied expression values within each age category, together with Seaborn’s default bootstrap-based 95% confidence band. A vertical reference was placed at **37 post-conception weeks**. The plotting code did not perform further normalization or stratify observations by anatomical brain region; consequently, age-group summaries pooled the available regional measurements, potentially including multiple measurements per donor. The trajectories were interpreted descriptively (**Supplementary Material S12**).

To proactively predict the risk of on-target, off-tumour systemic toxicity for the remaining targets, physiological expression baselines were interrogated across normal human peripheral organs using the Genotype-Tissue Expression (GTEx) database (https://www.gtexportal.org/, accessed on November 6^th^,2026)^37^ **(Supplementary Material S13)**. Specifically, median Transcripts Per Million (TPM) values were extracted from more than 50 healthy tissue sites **(for more information, see GTEx Portal Whitepages:** https://www.gtexportal.org/home/methods) to quantify baseline expression outside the central nervous system. This analysis rigorously evaluated the presence of peripheral antigen sinks, such as dense physiological expression on tissue-resident Kupffer cells in the liver, red pulp macrophages in the spleen, and alveolar macrophages in the lungs. By establishing these peripheral expression profiles, we determined whether a target permitted safe systemic intravenous administration **(e.g., small molecules capable of crossing the blood-brain barrier)** or if the sheer volume of peripheral antigen dictated the use of anatomically restricted modalities **(such as Intracerebral / Intracerebroventricular injection)** or conditionally active logic-gated CAR-T architectures to prevent severe off-tumour toxicity^38,39^.

### 2.7. Integrated Single-Cell/Spatial Analysis

Candidate expression in GBM-associated cell populations was investigated using the published multiomic-GBM atlas via UCSC Cell Browser (https://cells.ucsc.edu/?ds=multiomic-gbm; accessed on November 6, 2026; source publication DOI: 10.1038/s41467-026-69716-2)^40^. Reference cell-type annotations, including microglia, macrophage/myeloid populations and malignant cell states, were used to assess cell-associated transcript patterns. The underlying source publication reports **223,113 quality-filtered single-cell profiles** and **a selected reference of 36,256 cells**. Cellular expression summaries derived from this resource are provided in **Supplementary Material S14**.

Spatial expression was examined using the corresponding UCSC 10x Visium dataset (https://cells.ucsc.edu/?ds=multiomic-gbm; accessed November 6, 2026). The downloaded data included matrix.mtx.gz, features.tsv.gz, barcodes.tsv.gz, meta.tsv, Visium.coords.tsv.gz, and desc.json. The expression matrix comprised **27,573** features and **115,914** spatial observations; all resulting candidate gene symbols were present in the feature list. Matrix observations were linked to annotations and coordinates by barcode identifier. Source metadata fields Diagnosis, sample, orig.ident, and AF were used to distinguish GBM from other diagnostic groups, group observations by specimen and tissue section, and identify predefined anatomical features, respectively. Analyses focused on observations classified as GBM. The Detection frequency was defined as the percentage of observations with a positive supplied value, and gene expression was summarized by specimen, section, and source-defined anatomical feature (**Supplementary Material S15**).

Spatial maps were generated for representative sections for significant candidates as 600-DPI images; broader candidate maps were assembled in **Supplementary Material S16**. Maps represent 10x Visium spots rather than individual segmented cells. Anatomical feature assignments were adopted from the source dataset rather than newly inferred from the expression maps.

### 2.8. Exploratory & Preliminary Molecular Docking

To biophysically validate the pharmacological tractability of the prioritized glioblastoma interactome, a dual-modality structural bioinformatics pipeline was deployed. Because the apex targets within this interactome necessitate fundamentally different therapeutic modalities, small-molecule inhibitors for metabolic GPCRs versus monoclonal antibodies (mAbs) or Antibody-Drug Conjugates (ADCs) for large surface scavenger receptors, the docking simulations were stratified into small-molecule docking and macromolecular protein-protein docking (PPD). High-resolution crystal and Cryo-EM structures were acquired from the Protein Data Bank (PDB) on October 27^th^, 2026 ^41^. All raw structures were initially processed in BIOVIA Discovery Studio Visualizer (v25.1.0.24284, Dassault Systèmes) to remove solvent molecules, co-crystallized lipids, and auxiliary stabilizing proteins that act as structural artifacts.

#### 2.8.1 Small-Molecule Docking (ADORA3 and CXCR4)

To validate small-molecule tractability, the isolated transmembrane structures of the CXCR4 receptor (PDB: 4RWS) and the ADORA3 receptor (PDB: 8X16) were utilized. For ADORA3, the intracellular G-protein subunits (G_αi_, G_β_, G_γ_) and the stabilizing scFv16 nanobody were meticulously deleted to isolate the pure functional monomeric receptor (Chain R). For CXCR4, the massive viral chemokine antagonist vMIP-II was removed to expose the extracellular binding pocket. Target small-molecule ligands (Plerixafor and Namodenoson) were energy-minimized utilizing the **Universal Force Field (UFF)** and converted to AutoDock **`.pdbqt`** format using the Open Babel toolkit ^42^. To calculate thermodynamic binding affinities (ΔG, kcal/mol), simulations were executed utilizing AutoDock Vina^43^ integrated within the PyRx virtual screening suite^44^. Unlike classical molecular mechanics force fields, **AutoDock Vina** evaluates these interactions using an empirical scoring function based on a **weighted sum of Gaussian steric interactions, hydrophobicity, and non-directional hydrogen bonding**. Grid boxes were specifically constrained to the extracellular domain pockets to accurately model systemic drug binding. Two-dimensional receptor-ligand interaction mapping was subsequently performed to characterize critical hydrogen bonding, hydrophobic interactions, and Pi-Pi stacking dynamics.

#### 2.8.2 Macromolecular Protein-Protein Docking (VSIG4 and CD163)

To evaluate the capacity of the apex immunosuppressive targets to accommodate bulky biological therapeutics (mAbs and ADCs), fully automated blind protein-protein docking was performed using the ClusPro 2.0 supercomputing server on October 28^th^, 2026 ^45^. ClusPro relies on the **PIPER Fast Fourier Transform (FFT) algorithm** for initial rigid-body docking evaluating shape complementarity, electrostatics, and desolvation followed by a final structural refinement and energy minimization step utilizing the **CHARMM force field** to resolve steric clashes. **(for more details please see ClusPro 2.0 whitepages:** https://cluspro.org/help.php ) For VSIG4, the high-resolution (1.05 Å) structure of human VSIG4 (PDB: 9EZU) was split to isolate the receptor (Chain A) from its co-crystallized neutralizing nanobody (Chain B). For CD163, a robust cross-docking approach was utilized to prove broad clinical ADC viability. The human CD163 scavenger receptor (PDB: 9HEJ, Chain A) was isolated by digitally stripping away its massive natural haptoglobin-hemoglobin ligand. This bare receptor was then blindly docked against a generalized, clinical-grade antibody Fab fragment framework derived from Trastuzumab (PDB: 1N8Z, isolated Chains A and B). All PPD simulations were executed with ClusPro’s specialized ‘Antibody Mode’ enabled, which systematically masks the non-binding framework of the immunoglobulin, forcing the algorithm to aggressively scan the receptor surface utilizing only the hypervariable Complementarity-Determining Region (CDR) loops^46^. The most thermodynamically stable structural clusters (Cluster 0) were extracted for final topological evaluation.

### 2.9. Cell-Cell Communication and Mechanistic framework Construction of the top 10 drug candidates

To investigate how prioritized fetal-signature-associated myeloid candidates function within the glioblastoma (GBM) tumor microenvironment, we constructed a literature-guided mechanistic framework. The top 10 candidates (Supplementary Tables S9–S11) were evaluated for their roles in GBM pathology through literature curation utilizing PubMed and Google Scholar.

### 2.10. Statistical Interpretation

Statistical and computational analyses were performed using Python (v3.13.0) with pandas, NumPy, SciPy, Matplotlib, Seaborn, and openpyxl, where applicable. The analyses integrated statistical outputs from the original differential-expression and enrichment platforms with Python-based data aggregation, visualization, and candidate ranking. Fixed random seeds (e.g., seed = 42) were used for reproducibility in stochastic procedures, including scatter-plot jittering and bootstrapping. The source differential-expression datasets included both nominal and Benjamini–Hochberg-adjusted *p*-values, whereas developmental enrichment volumes were calculated using nominal Metascape enrichment *p*-values. Given the potentially skewed distributions of enrichment scores (−log₁₀P), non-parametric statistical tests were used for inferential comparisons, where applicable. Differences between two independent groups were assessed using two-tailed Mann–Whitney U tests, while comparisons involving more than two independent groups were evaluated using Kruskal–Wallis H tests. Multiple-testing correction was performed using the Benjamini–Hochberg procedure, with an adjusted *p*-value (P_adj) < 0.05 considered statistically significant. Where applicable, 95% empirical confidence intervals were estimated using non-parametric bootstrapping with 10,000 resampling iterations. The Developmental Shift Index (DSI), fetal-associated score share, candidate rankings, BrainSpan developmental profiles, and Visium spatial expression summaries were treated as descriptive computational measures rather than independent inferential outcomes. Enriched gene sets with overlapping genes were not considered independent biological replicates, and multiple spatial observations from the same tumour specimen were not treated as independent patient samples. Original cell-type and anatomical annotations from the source publications were retained during UCSC atlas analyses.

## 3. RESULTS

### 3.1. Expansive Diversification of the Glioma Microenvironment

To investigate transcriptional changes in the tumour microenvironment (TME) across glioma grades and disease states we followed a scientific workflow briefly described in **Figure 1**.

**Figure 1.**
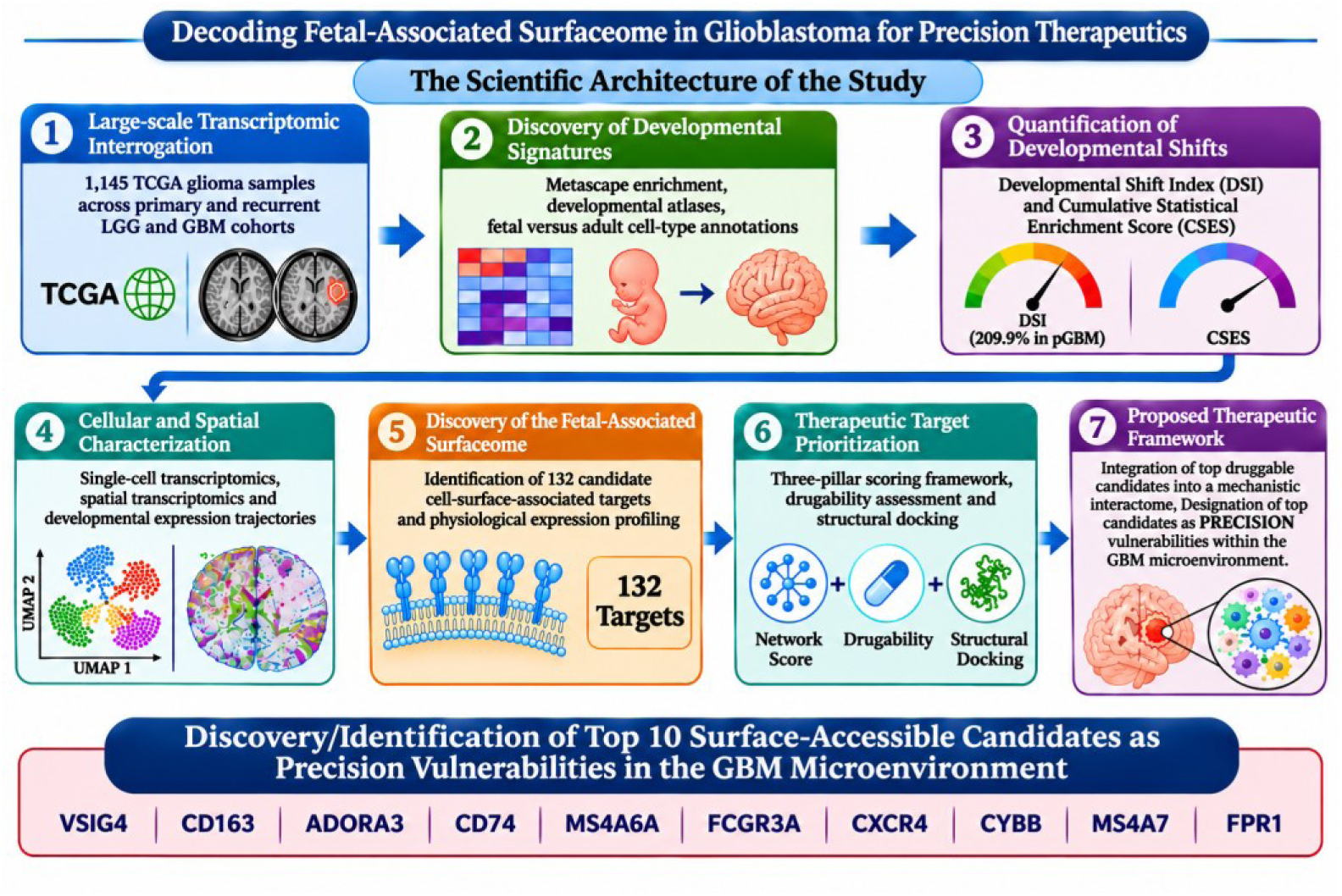
Integrated scientific workflow for the identification and prioritization of fetal-associated, surface-accessible candidate precision vulnerabilities in glioblastoma. The schematic illustrates the seven-stage analytical framework employed to investigate fetal-associated transcriptional programmes and identify candidate therapeutic vulnerabilities within the glioblastoma (GBM) microenvironment. **(1) Large-scale transcriptomic interrogation:** Analysis of 1,145 TCGA glioma samples encompassing primary and recurrent low-grade glioma (LGG) and high-grade GBM cohorts. **(2) Discovery of developmental signatures:** Metascape-based enrichment analysis, interrogation of developmental reference atlases and fetal-versus-adult cell-type annotations to characterize developmental associations in glioma. **(3) Quantification of developmental shifts:** Assessment of developmental reprogramming using the Developmental Shift Index (DSI) and Cumulative Statistical Enrichment Score (CSES). **(4) Cellular and spatial characterization:** Integration of single-cell transcriptomic and spatial transcriptomic information with developmental expression trajectories to establish the cellular and spatial context of the identified signatures. **(5) Discovery of the fetal-associated surfaceome:** Identification of candidate cell-surface-associated targets, followed by physiological expression profiling to assess their potential relevance and accessibility. **(6) Therapeutic target prioritization:** Prioritization through a three-pillar framework incorporating network-based scoring, druggability assessment and structural docking. **(7) Proposed therapeutic framework:** Integration of top druggable candidates into a mechanistic interactome to establish a framework for identifying candidate precision vulnerabilities within the GBM microenvironment. The final panel highlights the ten prioritized surface-accessible candidates: representing candidate molecular targets for further investigation towards precision therapeutics in GBM.

First, we compared cell-type-associated gene-expression signatures in primary and recurrent low-grade gliomas (LGGs) and glioblastomas (GBMs). Differentially expressed genes (DEGs) from all four cohorts were subjected to unbiased cell-type enrichment analysis using Metascape **(Methods Sections 2.1–2.2; Supplementary Material S4)**.

The analysis revealed a marked expansion of enriched cellular signatures in GBM compared with LGG **(Figure 2A).** The number of signatures increased from **159 in primary LGG to 302 in primary GBM, reaching 321 in recurrent GBM**, whereas **recurrent LGG exhibited only 62 signatures**. This diversification was particularly prominent within the immune compartment, alongside increased representation of stromal/mesenchymal and vascular/endothelial signatures. In contrast, neural/glial-associated signatures were comparatively underrepresented in GBM. These findings indicated substantial differences in the transcriptional composition and diversity of the glioma microenvironment across disease states **(Figure 2A**; **Table 2).**

**Figure 2.**
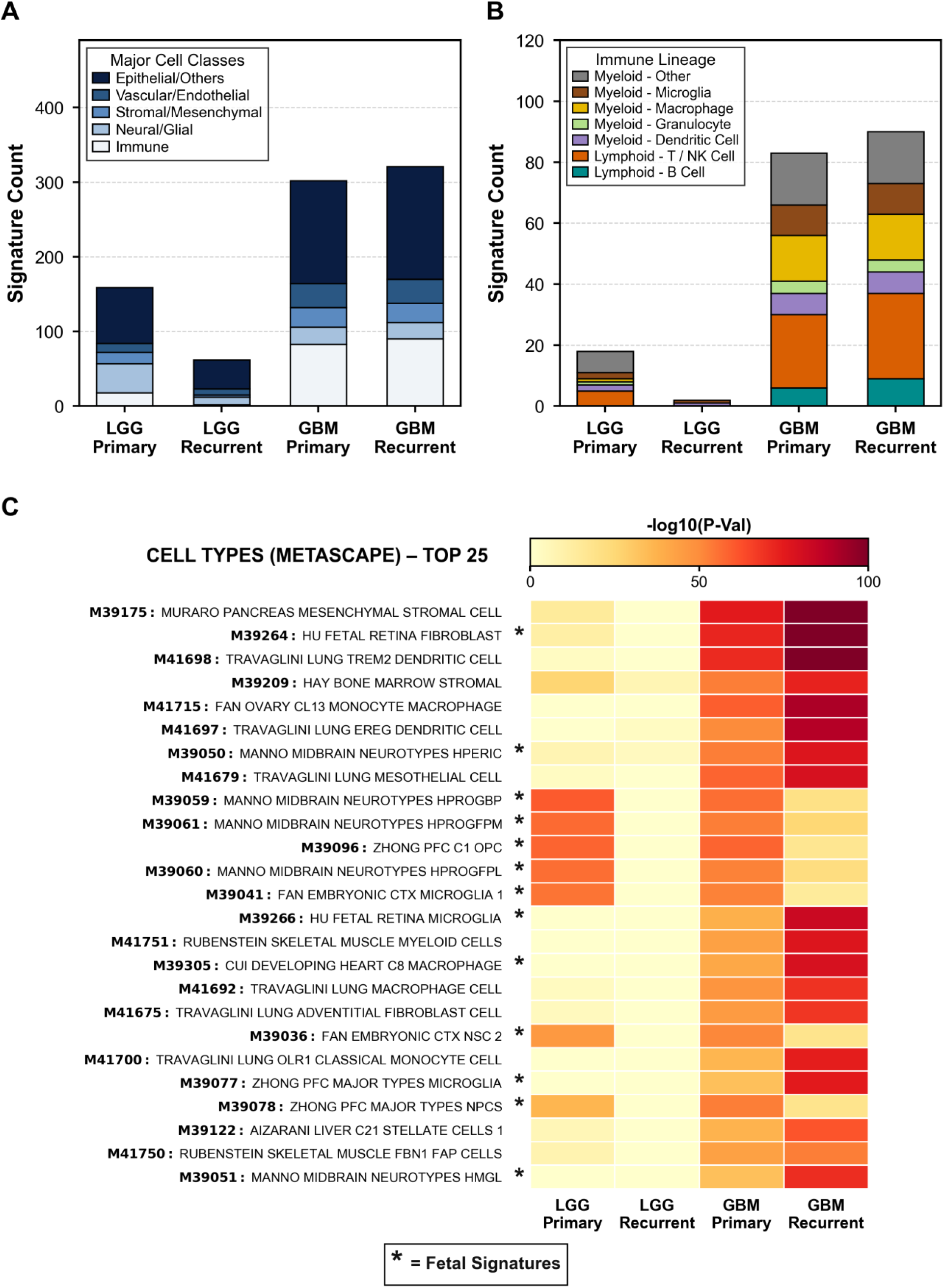
Cell-type-associated transcriptional signatures across primary and recurrent LGG and GBM. **(A)** Number of significantly enriched cell-type-associated reference terms in primary low-grade glioma (LGG), recurrent LGG, primary glioblastoma (GBM), and recurrent GBM, grouped into epithelial/other, vascular/endothelial, stromal/mesenchymal, neural/glial, and immune macro-compartments. The respective totals are 159, 62, 302, and 321 cohort-specific signatures. **(B)** Immune-specific annotation of enriched terms into microglial, macrophage, granulocytic, dendritic-cell, other myeloid, T/NK-cell, and B-cell categories. Counts in this immune-specific annotation should not be equated directly with the immune macro-compartment totals in panel A because the classification schemes differ. **(C)** Top 25 Metascape cell-type terms showing differences in enrichment among cohorts; colour denotes −log₁₀ of the nominal enrichment *p*-value, with higher values indicating stronger statistical overrepresentation. Asterisks identify terms annotated as fetal-associated in the illustrated classification. Enrichment scores indicate overlap with reference transcriptional signatures, not cell abundance, tissue replacement, or developmental lineage conversion. Cohort-specific enrichment terms and developmental annotations are supplied in Supplementary Materials S4–S6.

**Table 2:** Transcriptomic Signature Enrichment by Cell Class and Immune Sublineage.

| **Biological Classification** | **Primary LGG** | **Recurrent LGG** | **Primary GBM** | **Recurrent GBM** |
|---|---|---|---|---|
| **Major Cell Classes (Figure 1A)** |  |  |  |  |
| Epithelial / Others | 72 | 39 | 133 | 145 |
| Neural / Glial | 39 | 10 | 23 | 22 |
| Stromal / Mesenchymal | 15 | 3 | 25 | 25 |
| Vascular / Endothelial | 12 | 8 | 32 | 32 |
| Immune | 21 | 2 | 89 | 97 |
| **Total Overall Signatures** | **159** | **62** | **302** | **321** |
| **Immune Lineage Subdivisions (Figure 1B)** |  |  |  |  |
| Myeloid - Microglia | 2 | 1 | 10 | 10 |
| Myeloid - Macrophage | 1 | 0 | 15 | 15 |
| Myeloid - Granulocyte | 1 | 0 | 4 | 4 |
| Myeloid - Dendritic Cell | 2 | 1 | 7 | 7 |
| Myeloid - Other | 8 | 0 | 18 | 18 |
| Lymphoid - T / NK Cell | 11 | 5 | 37 | 42 |
| Lymphoid - B Cell | 0 | 0 | 7 | 10 |
| **Total Immune Atlas Signatures\*** | **25** | **7** | **98** | **106** |

**Given the prominent expansion of immune-associated signatures, we next examined the specific immune lineages contributing to this diversification (Figure 1B).** Immune-specific annotation revealed a marked increase in macrophage-associated signatures, from one in primary LGG to 15 in primary GBM, with a similar enrichment in recurrent GBM. Microglial-associated signatures also increased substantially, alongside broader representation of other myeloid populations, T/NK cells, and B cells. These findings indicated that the increased immune transcriptional complexity in GBM involved both myeloid and lymphoid lineages, with macrophage- and microglia-associated programmes forming prominent components of the high-grade tumour microenvironment **(Figure 2B**; **Table 2; Supplementary Material S5).**

**To further understand the transcriptional programmes underlying this cellular diversification, we examined individual Metascape enrichment terms across the four cohorts (Figure 2C)**. The enrichment heatmap revealed distinct patterns between LGG and GBM. Several stromal and immune-associated signatures, including M39175, M41698, M41715, and M41700, showed particularly strong enrichment in GBM. In contrast, neural and progenitor-associated signatures, including M39096, M39059, M39061, and M39036, were represented in LGG as well as GBM, suggesting that high-grade disease was characterised by the coexistence of neural-associated programmes with a **broader range of immune and stromal signatures (Figure 2C; Supplementary Materials S4–S6).**

**Importantly, consistent with our hypothesis that developmental transcriptional programmes may be represented in the glioma microenvironment, the unbiased Metascape analysis also revealed prominent fetal- and embryonic-associated signatures, particularly in GBM.** Of the 25 representative terms displayed in **Figure 1C**, 13 were annotated as fetal-associated. These included developmental microglial and macrophage-associated signatures (M39041, M39266, M39305, and M39077), neural progenitor-associated signatures (M39036, M39078, and M39096), and fetal stromal-associated signatures (M39264). Their enrichment suggested that the transcriptional diversification observed in GBM extended beyond conventional immune and stromal programmes to include molecular signatures associated with fetal and embryonic development.

Notably, some Metascape terms originated from reference cell populations described in non-brain tissues, including the developing heart (M39305), fetal retina (M39266 and M39264), lung (M41698 and M41700), and pancreas (M39175). **These tissue labels reflect the original reference atlases rather than the anatomical identity of cells within gliomas. Their enrichment indicates transcriptional similarity to gene programmes shared across tissues, potentially involving immune regulation, phagocytosis, and tissue remodelling, rather than the physical presence of these tissue-specific cell populations in the brain**.

Together, these findings demonstrated that the increased transcriptional diversity of GBM was accompanied by broad immune and stromal-associated enrichment and the prominent representation of fetal- and embryonic-associated signatures. **The presence of developmental signatures across multiple cellular compartments suggested that fetal-like transcriptional programmes might represent a broader feature of GBM microenvironmental reorganisation, rather than being restricted to any single cell lineage.**

### 3.2. The Glioblastoma Niche Undergoes Profound Oncofetal Reprogramming

Having identified prominent fetal- and embryonic-associated transcriptional signatures across multiple cellular compartments, we next investigated their developmental characteristics using published human developmental single-cell atlases **(Methods Sections 2.1–2.2).** Accordingly, the enriched Metascape signatures were classified into fetal/immature and adult/mature categories based on their developmental annotations. Both categories contributed to the enrichment profiles, but primary and recurrent GBM showed substantially greater cumulative fetal-associated enrichment than LGG **(Figure 3A).** To quantify this difference, we applied the baseline-normalized Developmental Shift Index **(DSI; Methods Section 2.3). Using primary LGG as the reference (100%), the DSI was 8.45% in recurrent LGG, 209.89% in primary GBM, and 234.60% in recurrent GBM.** Thus, cumulative fetal-associated enrichment was approximately 2.10-fold and 2.35-fold higher in primary and recurrent GBM, respectively, than in primary LGG. **These findings demonstrated a marked increase in fetal-associated transcriptional enrichment in high-grade gliomas, consistent with the presence of fetal-like molecular programmes within the GBM microenvironment (Figure 3A).**

**Figure 3.**
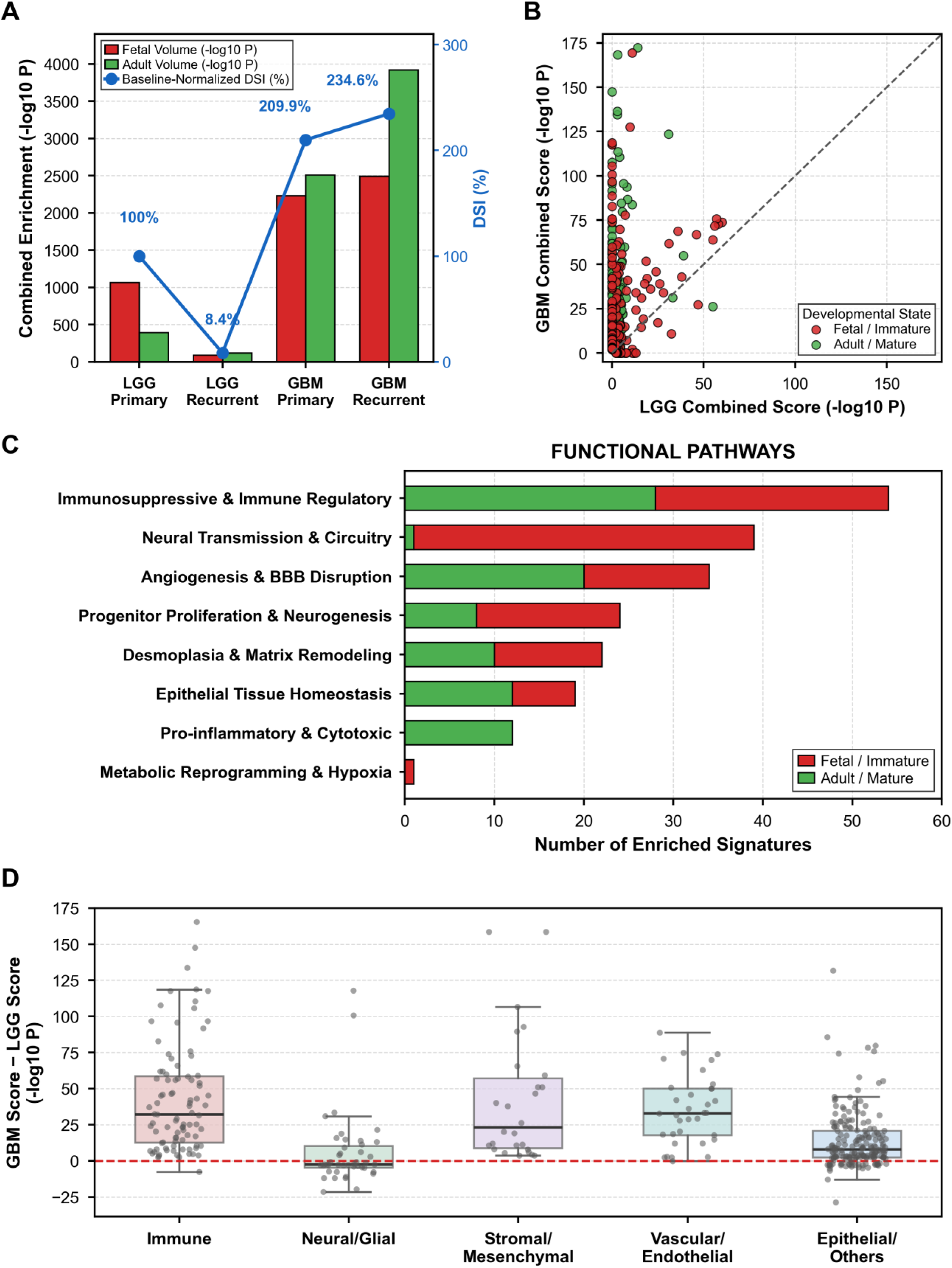
Developmental annotation and enrichment of fetal-associated transcriptional signatures in glioma. **(A)** Cumulative fetal/immature and adult/mature enrichment scores for each glioma cohort, calculated by summing −log₁₀(nominal Metascape enrichment *p*-values) across terms assigned to each developmental category. The blue line shows the baseline-normalized Developmental Shift Index (DSI), calculated as 100 × fetal-associated score of the cohort / fetal-associated score of primary LGG. The DSI values are 100.00% (primary LGG), 8.45% (recurrent LGG), 209.89% (primary GBM), and 234.60% (recurrent GBM). **(B)** Term-level comparison of enrichment scores between GBM (vertical axis) and LGG (horizontal axis); points are classified as fetal/immature or adult/mature, and the diagonal denotes equal enrichment scores. **(C)** Descriptive grouping of enriched terms into functional programmes, showing contributions associated with fetal/immature and adult/mature annotations. **(D)** Distribution of differences in term-level enrichment scores (GBM minus LGG) across major biological macro-compartments; individual points indicate terms, and the dashed horizontal line marks no difference. These scores describe reference-signature enrichment and must not be interpreted as proportions of fetal-like cells, independent biological replicates, or direct measures of reprogramming.

To further examine the signatures contributing to this developmental difference, we compared individual enrichment scores between LGG and GBM **(Figure 3B)**. Signature divergence analysis revealed that numerous fetal/immature signatures exhibited stronger enrichment in GBM than in LGG, although differences were also observed among adult/mature signatures. **These findings indicated that the increased fetal-associated enrichment in GBM was supported by multiple individual developmental signatures rather than being driven by a single dominant term**, further highlighting the transcriptional heterogeneity underlying the developmental differences between glioma grades **(Figure 3B).**

We next examined the biological functions associated with these developmental signatures through functional phenotype mapping **(Figure 3C).** Adult-associated signatures showed contributions to conventional **proinflammatory and cytotoxic programmes**, whereas fetal-associated signatures were prominently represented in processes involving **neural circuitry, metabolic reprogramming, angiogenesis, immune regulation, progenitor proliferation, and extracellular matrix remodelling**. **These findings suggested that fetal-associated transcriptional programmes encompass a broad range of biological functions potentially relevant to GBM progression, extending beyond conventional inflammatory responses to include tissue organisation, vascular remodelling, and metabolic adaptation (Figure 3C).**

Finally, to determine which cellular compartments contributed most to the observed transcriptional differences, we compared the magnitude of enrichment score divergence between GBM and LGG across major biological compartments (Figure 3D). This analysis revealed considerable variation among compartments, with particularly large differences in immune, stromal/mesenchymal, and vascular/endothelial signatures compared with neural/glial signatures. **These findings indicated that non-neuroglial compartments were major contributors to the transcriptional divergence between LGG and GBM**, suggesting that developmentally associated changes extend beyond neural lineages to encompass the broader tumour microenvironment **(Figure 3D).**

**Collectively, it demonstrated that GBM exhibits substantially greater fetal-associated transcriptional enrichment than LGG, involving diverse developmental programmes and multiple microenvironmental compartments.** The prominent contribution of immune-associated signatures, together with their expansion observed in Figure 2B, provided the rationale for further investigating fetal-associated immune programmes, particularly those associated with macrophage and microglial lineages.

### 3.3. Fetal-Associated Myeloid Signatures and Immunosuppressive/Remodelling Programmes in GBM

Having identified prominent transcriptional differences within the immune compartment, we next investigated the developmental characteristics of immune-associated signatures across the four glioma cohorts. Comparison of fetal/immature and adult/mature immune signatures revealed a substantial expansion of both categories in GBM compared with LGG **(Figure 4A).** Fetal-associated immune signatures increased from 10 in primary LGG and one in recurrent LGG to 33 in both primary and recurrent GBM. Adult-associated signatures also increased, reaching 50 and 57 in primary and recurrent GBM, respectively. These findings indicated that immune transcriptional diversification in GBM involved the enrichment of both fetal-associated and mature immune programmes **(Figure 4A; Supplementary Materials S5–S6).**

**Figure 4.**
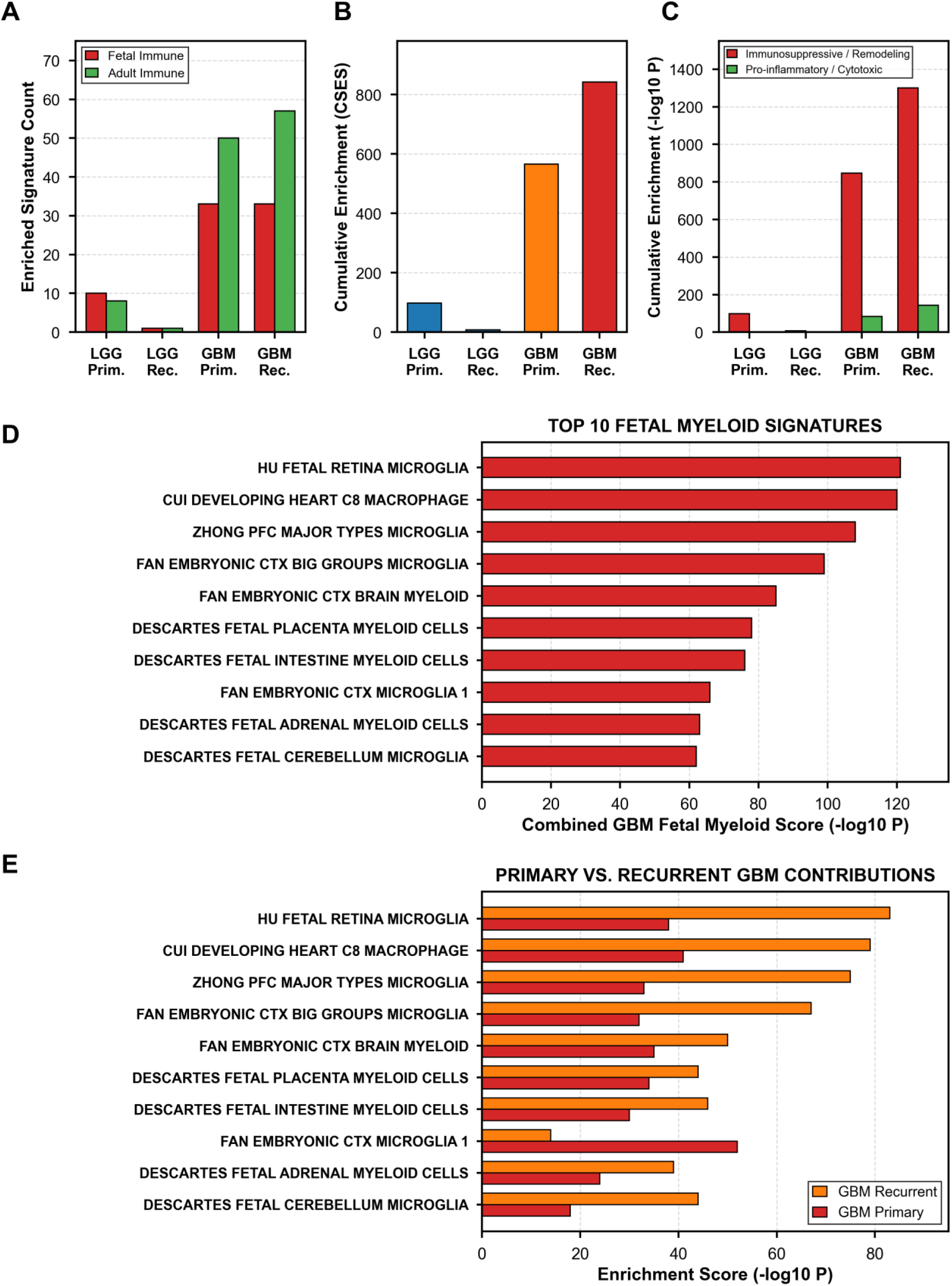
Fetal-associated immune and myeloid signature enrichment across glioma cohorts. **(A)** Numbers of fetal/immature and adult/mature immune-associated enriched signatures identified in primary and recurrent LGG and GBM. **(B)** Cumulative Statistical Enrichment Score (CSES) for the selected fetal-associated myeloid reference signatures, calculated as the sum of their −log₁₀(nominal enrichment p-values), with cohort scores of 98.0, 7.7, 565.9, and 842.3, respectively. **(C)** Cumulative enrichment scores for signatures descriptively annotated as immunosuppressive/remodelling or proinflammatory/cytotoxic, based on the study’s functional classification. **(D)** Top Ten fetal-associated myeloid reference terms ranked by their summed primary- and recurrent-GBM enrichment scores. **(E)** Contributions of the same ten terms in primary versus recurrent GBM, displayed as separate bars for each cohort. The functional labels in panel C and developmental reference terms in panels D–E describe transcriptional associations; they do not establish the abundance, fetal origin, or experimentally demonstrated polarization of individual tumour-associated myeloid cells. Underlying terms and classifications are documented in Supplementary Materials S4–S7.

**Given the prominent representation of fetal-associated immune signatures, we next focused specifically on developmental myeloid programmes.** To quantify their enrichment, we calculated the Cumulative Statistical Enrichment Score (CSES) for curated fetal-associated myeloid signatures, including developmental macrophage and microglial populations **(Methods Section 2.3).** The CSES increased from 98.0 in primary LGG to 565.9 in primary GBM and further to 842.3 in recurrent GBM, whereas recurrent LGG exhibited a substantially lower score of 7.7 **(Figure 4B).** Thus, fetal-associated myeloid enrichment was approximately **5.8-fold and 8.6-fold higher in primary and recurrent GBM, respectively**, than in primary LGG. These findings demonstrated a marked increase in the cumulative enrichment of developmental myeloid transcriptional programmes in GBM **(Figure 4B**; **Table 3; Supplementary Materials S5 and S7).**

**Table 3.**
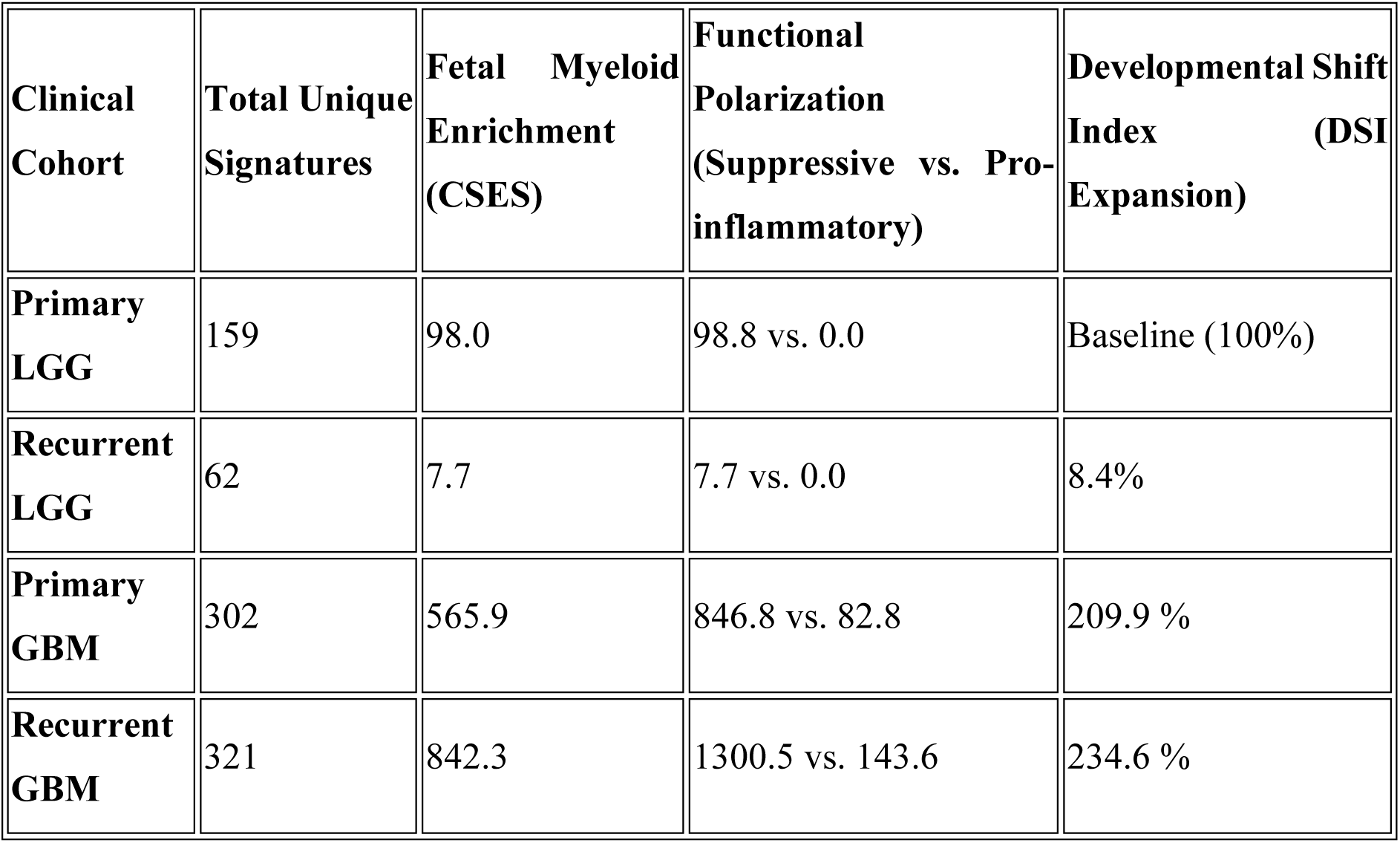
Comparative Overview of Cell-Type Signature Enrichment, Fetal-Associated Myeloid Programs, Functional Polarization, and Developmental Shift Across Primary and Recurrent Glioma Cohorts.

**To examine the functional characteristics associated with this expanded immune signature landscape, we next compared signatures annotated as immunosuppressive/remodelling with those associated with proinflammatory/cytotoxic programmes** (Methods **Section 2.3**; **Figure 4C**). Functional annotation revealed substantially greater cumulative enrichment of immunosuppressive/remodelling-associated signatures in GBM. Primary GBM showed enrichment scores of **846.8** for immunosuppressive/remodelling signatures compared with **82.8** for proinflammatory/cytotoxic signatures, representing an approximately 10-fold difference. Recurrent GBM exhibited even higher cumulative scores of **1300.5** and **143.6,** respectively. In comparison, primary LGG showed a cumulative immunosuppressive/remodelling score of **98.8**, while recurrent LGG showed only **7.7**, with no enrichment contributions from the selected proinflammatory/cytotoxic category in either LGG cohort. These findings indicated that the increased fetal-associated myeloid enrichment in GBM was accompanied by a strong representation of transcriptional signatures associated with myeloid remodelling and immune regulation **(Figure 4C**; **Table 3; Supplementary Materials S5 and S7).**

**Having established the overall enrichment of developmental myeloid programmes and their associated functional categories, we next identified the individual fetal-associated myeloid signatures contributing most prominently to the GBM enrichment profile (Figure 4D**). Ranking the signatures by their combined primary- and recurrent-GBM enrichment scores identified ten leading terms representing fetal microglial, developing macrophage, and embryonic myeloid populations. Among these, M39266 and M39305 showed the highest combined enrichment scores (121.0 and 120.0, respectively), followed by M39077 (108.0) and M39022 (99.0). These findings identified specific developmental myeloid reference signatures that contributed prominently to the fetal-associated transcriptional landscape of GBM **(Figure 4D; Supplementary Materials S4–S5).**

To further examine their representation across disease states, we compared the individual enrichment scores of these ten signatures between primary and recurrent GBM **(Figure 4E).** Nine of the ten signatures exhibited stronger enrichment in recurrent GBM, including M39266, M39305, and M39077, whereas M39041 showed greater enrichment in primary GBM. These differences indicated that individual fetal-associated myeloid programmes contributed differently to the transcriptional profiles of primary and recurrent disease, with most of the leading signatures showing stronger enrichment in recurrent GBM **(Figure 4E; Supplementary Materials S4–S5).**

**Collectively, it demonstrated a substantial enrichment of fetal-associated myeloid transcriptional programmes in GBM, accompanied by prominent immune-remodelling-associated signatures.** The identification of specific developmental myeloid signatures, particularly those associated with microglia and macrophages, provided a rationale for investigating the constituent genes of these signatures as potential sources of therapeutically relevant cell-surface targets.

### 3.4. Signature-Guided Identification of the Glioblastoma Fetal-Associated Surfaceome

Building on the prominent enrichment of fetal-associated myeloid programmes identified in **Section 3.3**, we next investigated whether genes associated with these signatures could provide potential cell-surface targets for therapeutic intervention. Candidate genes identified through the curated Metascape Hits were cross-referenced with established surfaceome databases and published membrane-protein resources **(Methods Section 2.4; Supplementary Materials S4–S6, S8, S9, S13–S15)**. This analysis initially identified 450 signature-associated genes, of which 146 overlapped with the curated surfaceome reference. Following the exclusion of 14 widely expressed HLA molecules, **132 candidate genes were retained** for further analysis **(Supplementary Material S9**). Importantly, candidate selection was guided by their representation in fetal-associated transcriptional signatures and membrane-protein annotations, rather than requiring every candidate to independently satisfy a universal tumour-versus-normal fold-change threshold.

To examine the transcriptional behaviour of these candidates across glioma grades, we compared the expression profiles of ten selected genes in primary and recurrent LGG and GBM **(Figure 5A).** Several candidates exhibited markedly higher expression in GBM. For example, CD163 showed log₂ fold changes of 3.45 and 4.66 in primary and recurrent GBM, respectively, while VSIG4 exhibited corresponding values of 2.88 and 3.51. PDPN also showed prominent enrichment in both GBM cohorts, with log₂ fold changes of 3.56 and 3.86. Other candidates displayed variable expression patterns across the four clinical states. **These findings identified a heterogeneous group of fetal-signature-associated surfaceome candidates, several of which showed substantial transcriptional enrichment in GBM**, providing a basis for their subsequent therapeutic prioritization (Figure 5A; Supplementary Materials S3 and S9).

**Figure 5.**
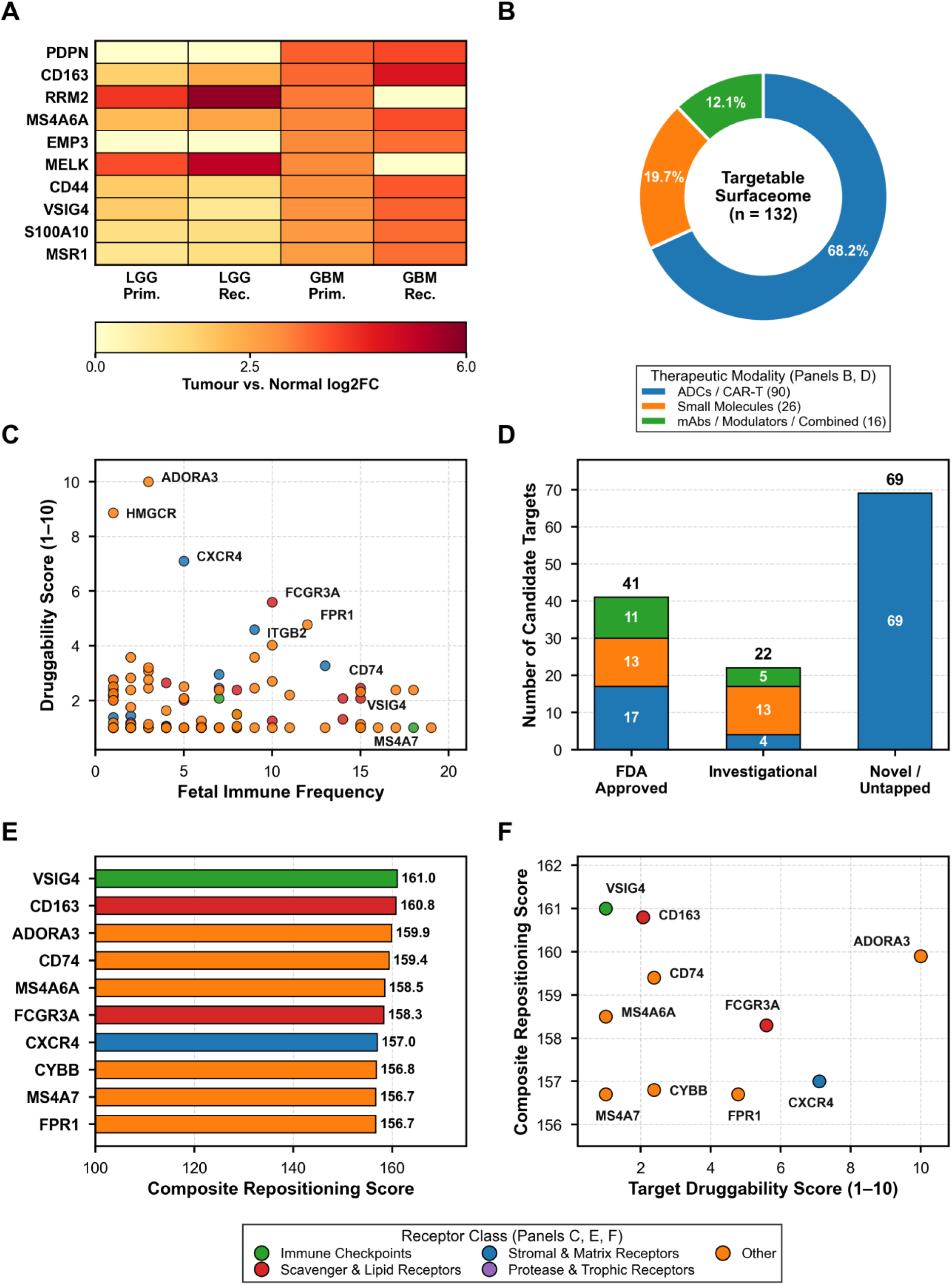
Candidate surfaceome annotation and three-component therapeutic prioritisation. **(A)** Heatmap of tumour-versus-non-neoplastic log₂ fold changes for top 10 genes in primary GBM across primary and recurrent LGG and GBM; fold change measures transcript abundance and does not directly measure cell-surface antigen density. **(B)** Distribution of study-assigned therapeutic modality categories among 132 retained candidate genes. In the Supplementary S11 classification, 90 candidates (68.2%) were assigned to ADC/CAR-T approaches, 26 (19.7%) to small-molecule approaches, and 16 (12.1%) to other or combined modalities. **(C)** Relationship between fetal-associated immune-signature recurrence and the study-specific DGIdb-derived druggability score (1–10), with points representing candidates and colours indicating functional groups. **(D)** Distribution of pharmacological annotation categories: 41 genes with an FDA-approved drug association, 22 investigational, and 69 novel/untapped, stratified by the proposed therapeutic classifications. An FDA-approved drug association does not imply approval of the candidate target or any therapy for GBM. **(E)** Ten highest-ranked genes by the equally weighted composite prioritisation score, calculated from min–max-normalized primary-GBM log₂ fold change, fetal-associated immune-signature frequency, and drug–gene interaction evidence, with a reporting offset of 100. **(F)** Relationship between the composite score and study-defined druggability for the top-ranked candidates. All modality assignments and scores are computational prioritisation outputs, not evidence of clinical efficacy or a safe therapeutic window (Supplementary Materials S9–S11).

### 3.5. Three-Pillar Computational Prioritization of Surfaceome Candidates

Having identified 132 fetal-associated surfaceome candidates with varying transcriptional profiles, we next investigated their potential therapeutic modalities and available pharmacological evidence **(Methods Section 2.5)**. Based on the curated therapeutic classifications, ADC/CAR-T-cell approaches represented the largest category, **comprising 90 candidates (68.2%), followed by small molecules (26 candidates; 19.7%). The remaining 16 candidates (12.1%)** were assigned to monoclonal antibodies, modulators, or combined therapeutic approaches **(Figure 5B; Supplementary Materials S10–S11).** These findings indicated that the candidate surfaceome encompassed multiple potential therapeutic modalities, with antibody-based and cell-directed approaches accounting for the largest proportion.

**To further examine the pharmacological tractability of these candidates, we compared their fetal-associated immune-signature frequencies with druggability scores derived from DGIdb annotations (Methods Section 2.5**; **Figure 5C).** Considerable variation was observed between the two parameters. **ADORA3 received the highest druggability score (10.0), followed by CXCR4 (7.10) and FCGR3A (5.59),** reflecting their comparatively extensive recorded drug–gene interaction evidence. In contrast, highly represented fetal-associated genes such as VSIG4 and MS4A6A received druggability scores of 1.0, indicating limited available pharmacological interaction evidence **(Figure 5C; Supplementary Materials S10–S11)**. **These findings demonstrated that strong representation within fetal-associated immune signatures did not necessarily correspond to greater existing pharmacological tractability**, highlighting the need to consider both biological relevance and available drug-target evidence.

To further characterize the available pharmacological evidence, we classified candidates according to their drug–gene interaction annotations **(Figure 5D).** Of the 132 candidates, **41 (31.1%) were associated with FDA-approved drugs, 22 (16.7%) were classified as investigational, and 69 (52.3%) were categorized as novel or untapped.** Thus, approximately 69% of the candidate set belonged to the investigational or novel/untapped categories **(Figure 5D; Supplementary Materials S10–S11). These findings indicated that a substantial proportion of the identified surfaceome remains relatively unexplored in terms of established pharmacological associations**, providing opportunities for further therapeutic investigation. Importantly, association with an FDA-approved drug does not imply approval of the corresponding target or intervention for GBM treatment.

**Given the differences in transcriptional enrichment, fetal-associated signature representation, and pharmacological evidence, we next integrated these three parameters into a unified prioritization framework (Methods** Section 2.5). Primary-GBM log₂ fold change, fetal-associated immune-signature frequency, and druggability were independently normalized to a 0–100 scale and combined using equal weights to generate a composite repositioning score, with a constant offset of 100 applied to the displayed values **(Supplementary Material S11).**

This analysis identified **VSIG4 (161.0), CD163 (160.8), ADORA3 (159.9), and CD74 (159.4)** as the four highest-ranked candidates, followed by **MS4A6A (158.5), FCGR3A (158.3), CXCR4 (157.0), CYBB (156.8), MS4A7 (156.7), and FPR1 (156.7) (Table 4** , **Figure 4E).** Despite their closely ranked composite scores, these candidates differed in the relative contributions of the three scoring parameters. For example, VSIG4 and CD163 ranked highly because of their strong GBM-associated expression and representation within fetal-associated immune signatures, whereas ADORA3 achieved a similarly high composite score primarily through its extensive pharmacological interaction evidence. **These findings identified ten leading candidates whose prioritization reflected different combinations of transcriptional enrichment, developmental-signature representation, and pharmacological tractability (Table 4**, **Figure 5E; Supplementary Material S11**).

**Table 4.**
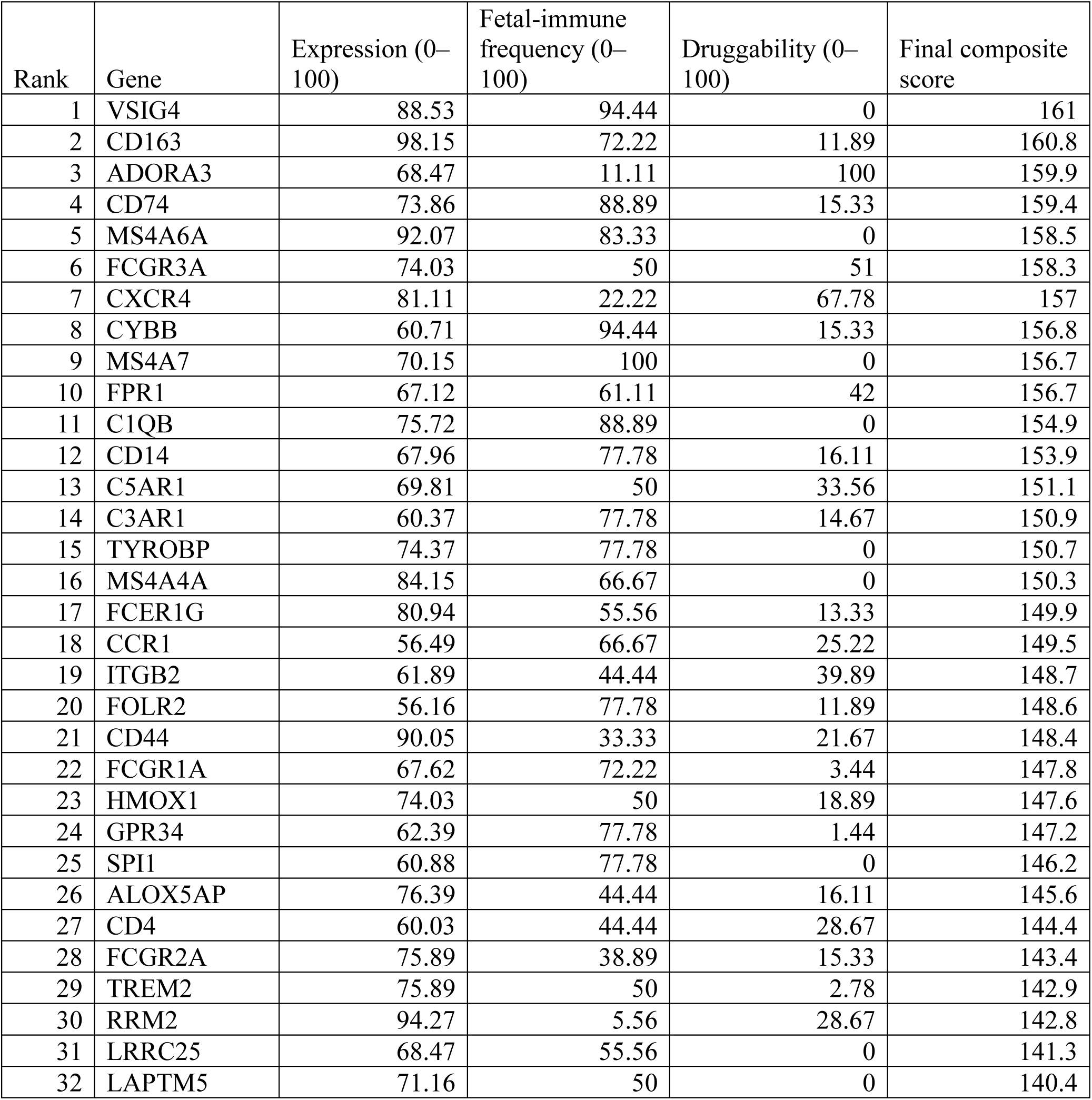
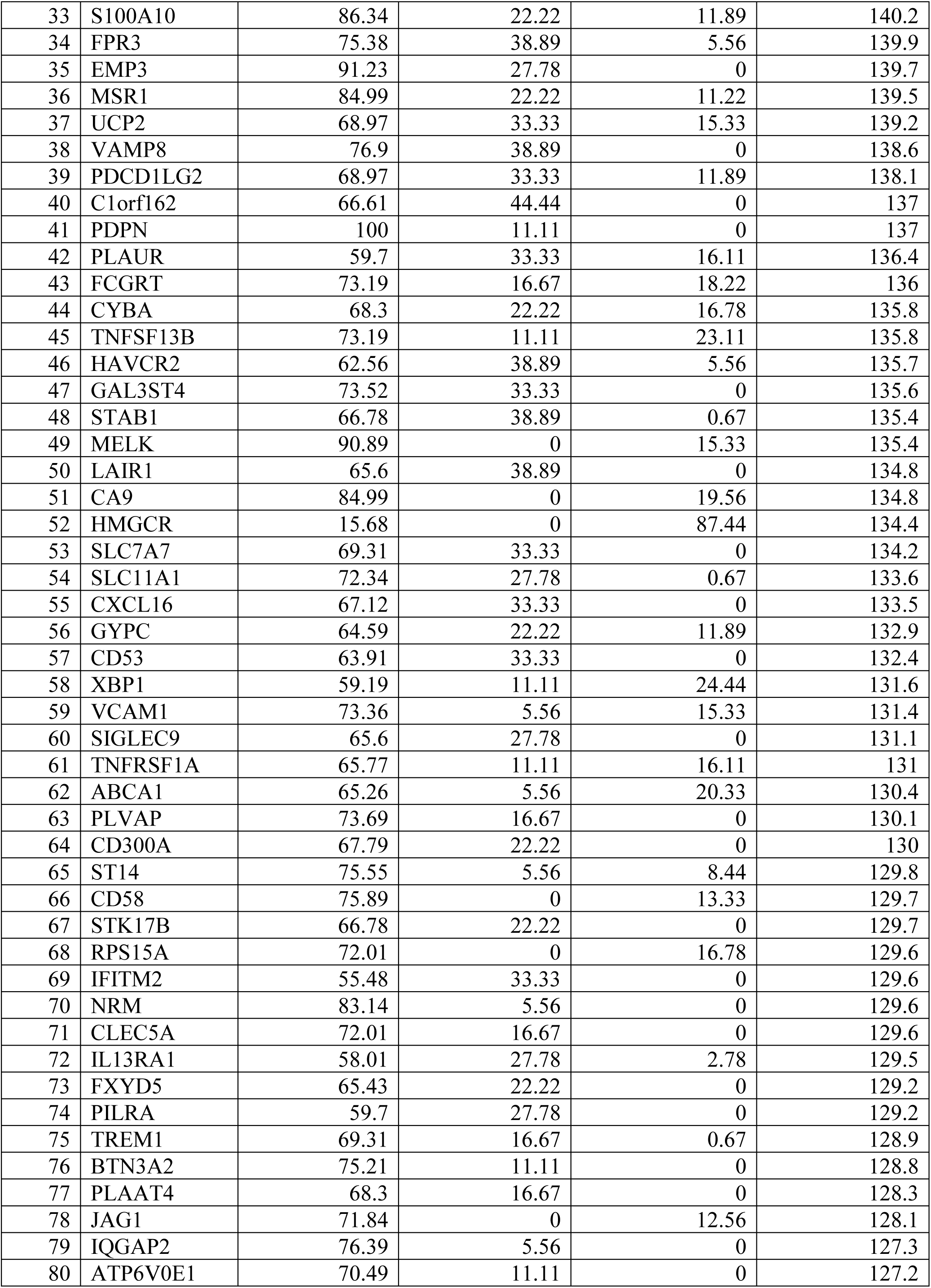
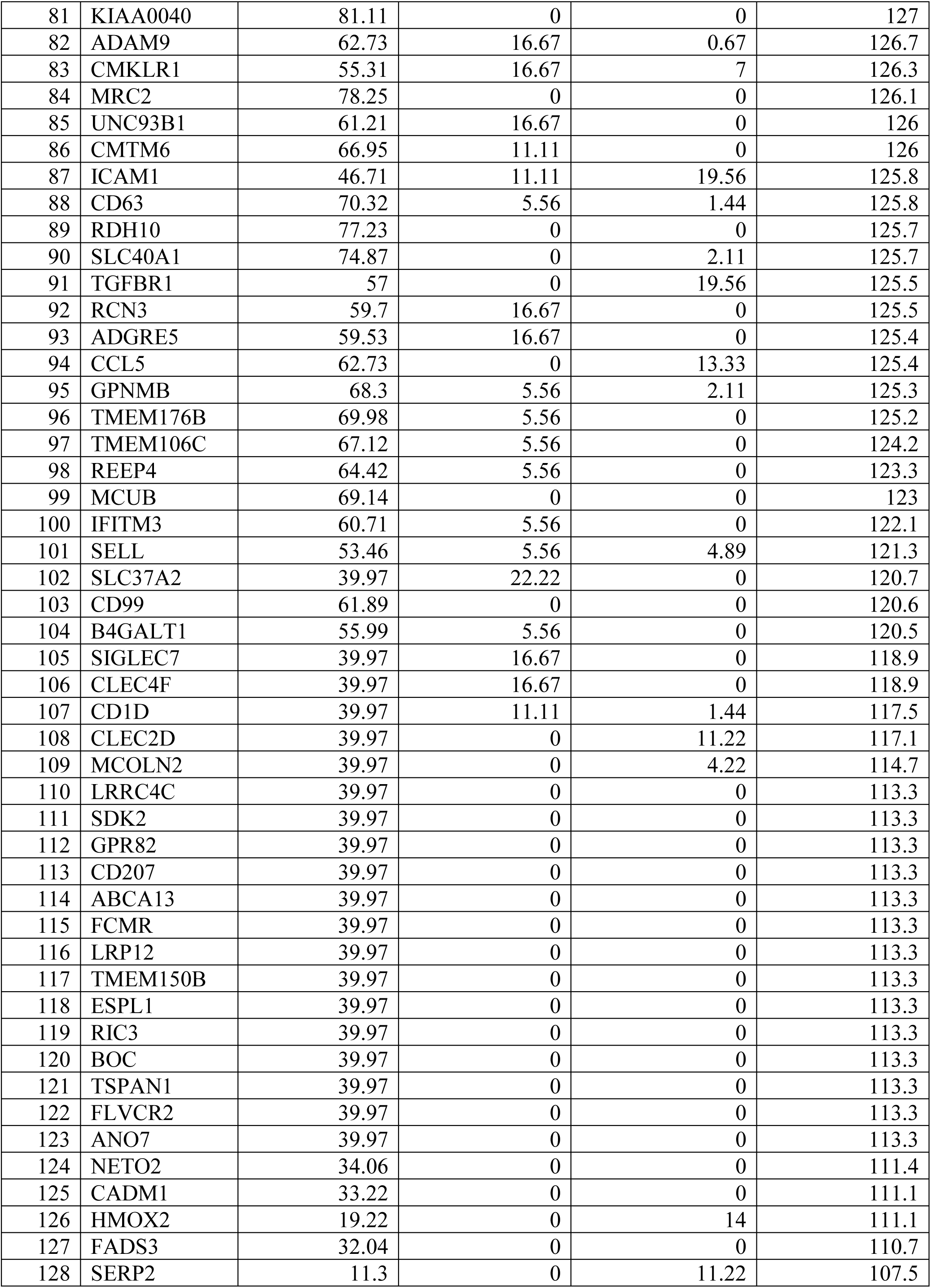
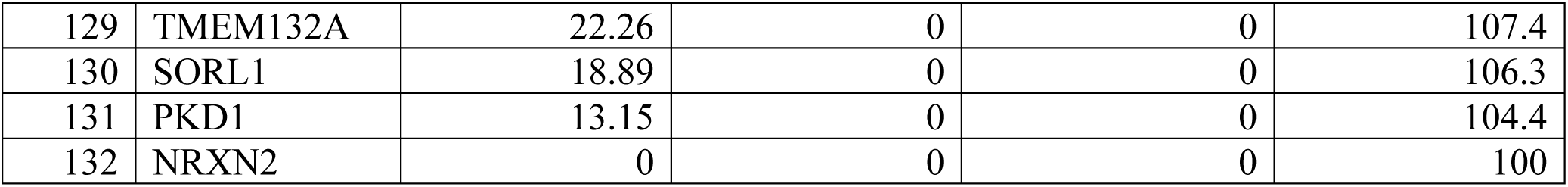
Comprehensive Prioritization of 132 Fetal-Associated Surfaceome Candidates in Glioblastoma Based on Normalized Gene Expression, Fetal Immune-Signature Frequency, Druggability, and Composite Repositioning Scores.

| Rank | Gene | Expression (0–100) | Fetal-immune frequency (0–100) | Druggability (0–100) | Final composite score |
|---|---|---|---|---|---|
| 1 | VSIG4 | 88.53 | 94.44 | 0 | 161 |
| 2 | CD163 | 98.15 | 72.22 | 11.89 | 160.8 |
| 3 | ADORA3 | 68.47 | 11.11 | 100 | 159.9 |
| 4 | CD74 | 73.86 | 88.89 | 15.33 | 159.4 |
| 5 | MS4A6A | 92.07 | 83.33 | 0 | 158.5 |
| 6 | FCGR3A | 74.03 | 50 | 51 | 158.3 |
| 7 | CXCR4 | 81.11 | 22.22 | 67.78 | 157 |
| 8 | CYBB | 60.71 | 94.44 | 15.33 | 156.8 |
| 9 | MS4A7 | 70.15 | 100 | 0 | 156.7 |
| 10 | FPR1 | 67.12 | 61.11 | 42 | 156.7 |
| 11 | C1QB | 75.72 | 88.89 | 0 | 154.9 |
| 12 | CD14 | 67.96 | 77.78 | 16.11 | 153.9 |
| 13 | C5AR1 | 69.81 | 50 | 33.56 | 151.1 |
| 14 | C3AR1 | 60.37 | 77.78 | 14.67 | 150.9 |
| 15 | TYROBP | 74.37 | 77.78 | 0 | 150.7 |
| 16 | MS4A4A | 84.15 | 66.67 | 0 | 150.3 |
| 17 | FCER1G | 80.94 | 55.56 | 13.33 | 149.9 |
| 18 | CCR1 | 56.49 | 66.67 | 25.22 | 149.5 |
| 19 | ITGB2 | 61.89 | 44.44 | 39.89 | 148.7 |
| 20 | FOLR2 | 56.16 | 77.78 | 11.89 | 148.6 |
| 21 | CD44 | 90.05 | 33.33 | 21.67 | 148.4 |
| 22 | FCGR1A | 67.62 | 72.22 | 3.44 | 147.8 |
| 23 | HMOX1 | 74.03 | 50 | 18.89 | 147.6 |
| 24 | GPR34 | 62.39 | 77.78 | 1.44 | 147.2 |
| 25 | SPI1 | 60.88 | 77.78 | 0 | 146.2 |
| 26 | ALOX5AP | 76.39 | 44.44 | 16.11 | 145.6 |
| 27 | CD4 | 60.03 | 44.44 | 28.67 | 144.4 |
| 28 | FCGR2A | 75.89 | 38.89 | 15.33 | 143.4 |
| 29 | TREM2 | 75.89 | 50 | 2.78 | 142.9 |
| 30 | RRM2 | 94.27 | 5.56 | 28.67 | 142.8 |
| 31 | LRRC25 | 68.47 | 55.56 | 0 | 141.3 |
| 32 | LAPTM5 | 71.16 | 50 | 0 | 140.4 |
| 33 | S100A10 | 86.34 | 22.22 | 11.89 | 140.2 |
| 34 | FPR3 | 75.38 | 38.89 | 5.56 | 139.9 |
| 35 | EMP3 | 91.23 | 27.78 | 0 | 139.7 |
| 36 | MSR1 | 84.99 | 22.22 | 11.22 | 139.5 |
| 37 | UCP2 | 68.97 | 33.33 | 15.33 | 139.2 |
| 38 | VAMP8 | 76.9 | 38.89 | 0 | 138.6 |
| 39 | PDCD1LG2 | 68.97 | 33.33 | 11.89 | 138.1 |
| 40 | C1orf162 | 66.61 | 44.44 | 0 | 137 |
| 41 | PDPN | 100 | 11.11 | 0 | 137 |
| 42 | PLAUR | 59.7 | 33.33 | 16.11 | 136.4 |
| 43 | FCGRT | 73.19 | 16.67 | 18.22 | 136 |
| 44 | CYBA | 68.3 | 22.22 | 16.78 | 135.8 |
| 45 | TNFSF13B | 73.19 | 11.11 | 23.11 | 135.8 |
| 46 | HAVCR2 | 62.56 | 38.89 | 5.56 | 135.7 |
| 47 | GAL3ST4 | 73.52 | 33.33 | 0 | 135.6 |
| 48 | STAB1 | 66.78 | 38.89 | 0.67 | 135.4 |
| 49 | MELK | 90.89 | 0 | 15.33 | 135.4 |
| 50 | LAIR1 | 65.6 | 38.89 | 0 | 134.8 |
| 51 | CA9 | 84.99 | 0 | 19.56 | 134.8 |
| 52 | HMGCR | 15.68 | 0 | 87.44 | 134.4 |
| 53 | SLC7A7 | 69.31 | 33.33 | 0 | 134.2 |
| 54 | SLC11A1 | 72.34 | 27.78 | 0.67 | 133.6 |
| 55 | CXCL16 | 67.12 | 33.33 | 0 | 133.5 |
| 56 | GYPC | 64.59 | 22.22 | 11.89 | 132.9 |
| 57 | CD53 | 63.91 | 33.33 | 0 | 132.4 |
| 58 | XBP1 | 59.19 | 11.11 | 24.44 | 131.6 |
| 59 | VCAM1 | 73.36 | 5.56 | 15.33 | 131.4 |
| 60 | SIGLEC9 | 65.6 | 27.78 | 0 | 131.1 |
| 61 | TNFRSF1A | 65.77 | 11.11 | 16.11 | 131 |
| 62 | ABCA1 | 65.26 | 5.56 | 20.33 | 130.4 |
| 63 | PLVAP | 73.69 | 16.67 | 0 | 130.1 |
| 64 | CD300A | 67.79 | 22.22 | 0 | 130 |
| 65 | ST14 | 75.55 | 5.56 | 8.44 | 129.8 |
| 66 | CD58 | 75.89 | 0 | 13.33 | 129.7 |
| 67 | STK17B | 66.78 | 22.22 | 0 | 129.7 |
| 68 | RPS15A | 72.01 | 0 | 16.78 | 129.6 |
| 69 | IFITM2 | 55.48 | 33.33 | 0 | 129.6 |
| 70 | NRM | 83.14 | 5.56 | 0 | 129.6 |
| 71 | CLEC5A | 72.01 | 16.67 | 0 | 129.6 |
| 72 | IL13RA1 | 58.01 | 27.78 | 2.78 | 129.5 |
| 73 | FXYD5 | 65.43 | 22.22 | 0 | 129.2 |
| 74 | PILRA | 59.7 | 27.78 | 0 | 129.2 |
| 75 | TREM1 | 69.31 | 16.67 | 0.67 | 128.9 |
| 76 | BTN3A2 | 75.21 | 11.11 | 0 | 128.8 |
| 77 | PLAAT4 | 68.3 | 16.67 | 0 | 128.3 |
| 78 | JAG1 | 71.84 | 0 | 12.56 | 128.1 |
| 79 | IQGAP2 | 76.39 | 5.56 | 0 | 127.3 |
| 80 | ATP6V0E1 | 70.49 | 11.11 | 0 | 127.2 |
| 81 | KIAA0040 | 81.11 | 0 | 0 | 127 |
| 82 | ADAM9 | 62.73 | 16.67 | 0.67 | 126.7 |
| 83 | CMKLR1 | 55.31 | 16.67 | 7 | 126.3 |
| 84 | MRC2 | 78.25 | 0 | 0 | 126.1 |
| 85 | UNC93B1 | 61.21 | 16.67 | 0 | 126 |
| 86 | CMTM6 | 66.95 | 11.11 | 0 | 126 |
| 87 | ICAM1 | 46.71 | 11.11 | 19.56 | 125.8 |
| 88 | CD63 | 70.32 | 5.56 | 1.44 | 125.8 |
| 89 | RDH10 | 77.23 | 0 | 0 | 125.7 |
| 90 | SLC40A1 | 74.87 | 0 | 2.11 | 125.7 |
| 91 | TGFBR1 | 57 | 0 | 19.56 | 125.5 |
| 92 | RCN3 | 59.7 | 16.67 | 0 | 125.5 |
| 93 | ADGRE5 | 59.53 | 16.67 | 0 | 125.4 |
| 94 | CCL5 | 62.73 | 0 | 13.33 | 125.4 |
| 95 | GPNMB | 68.3 | 5.56 | 2.11 | 125.3 |
| 96 | TMEM176B | 69.98 | 5.56 | 0 | 125.2 |
| 97 | TMEM106C | 67.12 | 5.56 | 0 | 124.2 |
| 98 | REEP4 | 64.42 | 5.56 | 0 | 123.3 |
| 99 | MCUB | 69.14 | 0 | 0 | 123 |
| 100 | IFITM3 | 60.71 | 5.56 | 0 | 122.1 |
| 101 | SELL | 53.46 | 5.56 | 4.89 | 121.3 |
| 102 | SLC37A2 | 39.97 | 22.22 | 0 | 120.7 |
| 103 | CD99 | 61.89 | 0 | 0 | 120.6 |
| 104 | B4GALT1 | 55.99 | 5.56 | 0 | 120.5 |
| 105 | SIGLEC7 | 39.97 | 16.67 | 0 | 118.9 |
| 106 | CLEC4F | 39.97 | 16.67 | 0 | 118.9 |
| 107 | CD1D | 39.97 | 11.11 | 1.44 | 117.5 |
| 108 | CLEC2D | 39.97 | 0 | 11.22 | 117.1 |
| 109 | MCOLN2 | 39.97 | 0 | 4.22 | 114.7 |
| 110 | LRRC4C | 39.97 | 0 | 0 | 113.3 |
| 111 | SDK2 | 39.97 | 0 | 0 | 113.3 |
| 112 | GPR82 | 39.97 | 0 | 0 | 113.3 |
| 113 | CD207 | 39.97 | 0 | 0 | 113.3 |
| 114 | ABCA13 | 39.97 | 0 | 0 | 113.3 |
| 115 | FCMR | 39.97 | 0 | 0 | 113.3 |
| 116 | LRP12 | 39.97 | 0 | 0 | 113.3 |
| 117 | TMEM150B | 39.97 | 0 | 0 | 113.3 |
| 118 | ESPL1 | 39.97 | 0 | 0 | 113.3 |
| 119 | RIC3 | 39.97 | 0 | 0 | 113.3 |
| 120 | BOC | 39.97 | 0 | 0 | 113.3 |
| 121 | TSPAN1 | 39.97 | 0 | 0 | 113.3 |
| 122 | FLVCR2 | 39.97 | 0 | 0 | 113.3 |
| 123 | ANO7 | 39.97 | 0 | 0 | 113.3 |
| 124 | NETO2 | 34.06 | 0 | 0 | 111.4 |
| 125 | CADM1 | 33.22 | 0 | 0 | 111.1 |
| 126 | HMOX2 | 19.22 | 0 | 14 | 111.1 |
| 127 | FADS3 | 32.04 | 0 | 0 | 110.7 |
| 128 | SERP2 | 11.3 | 0 | 11.22 | 107.5 |
| 129 | TMEM132A | 22.26 | 0 | 0 | 107.4 |
| 130 | SORL1 | 18.89 | 0 | 0 | 106.3 |
| 131 | PKD1 | 13.15 | 0 | 0 | 104.4 |
| 132 | NRXN2 | 0 | 0 | 0 | 100 |

To further illustrate these differences, we compared the druggability scores of the ten leading candidates with their composite repositioning scores **(Figure 5F).** VSIG4 and CD163 maintained the highest composite rankings despite relatively low druggability scores, whereas ADORA3 and CXCR4 showed substantially greater existing pharmacological interaction evidence. This comparison demonstrated that **high composite prioritization scores could arise from different combinations of the three input factors, rather than being determined solely by existing druggability (Figure 5F; Supplementary Materials S10–S11).**

**Collectively, it established a signature-guided framework for identifying and prioritizing 132 fetal-associated surfaceome candidates in GBM.** By integrating tumour-associated transcriptional enrichment, developmental immune-signature representation, and pharmacological evidence, this analysis identified ten leading candidates with complementary biological and therapeutic characteristics, providing a foundation for further evaluation of their developmental expression, normal-tissue distribution, and therapeutic relevance.

### 3.6. Developmental Expression and Normal-Tissue Distribution of Prioritized Surfaceome Candidates

Having identified and prioritized 132 fetal-associated surfaceome candidates, we next investigated their developmental expression patterns and physiological distribution to assess their potential therapeutic relevance and off-tumour liabilities. **We first examined the tumour-versus-normal expression profiles of all 132 candidates across the four glioma cohorts (Figure 6A).** The heatmap revealed considerable heterogeneity in expression, with numerous candidates showing greater transcriptional enrichment in primary and recurrent GBM compared with LGG.

**Figure 6.**
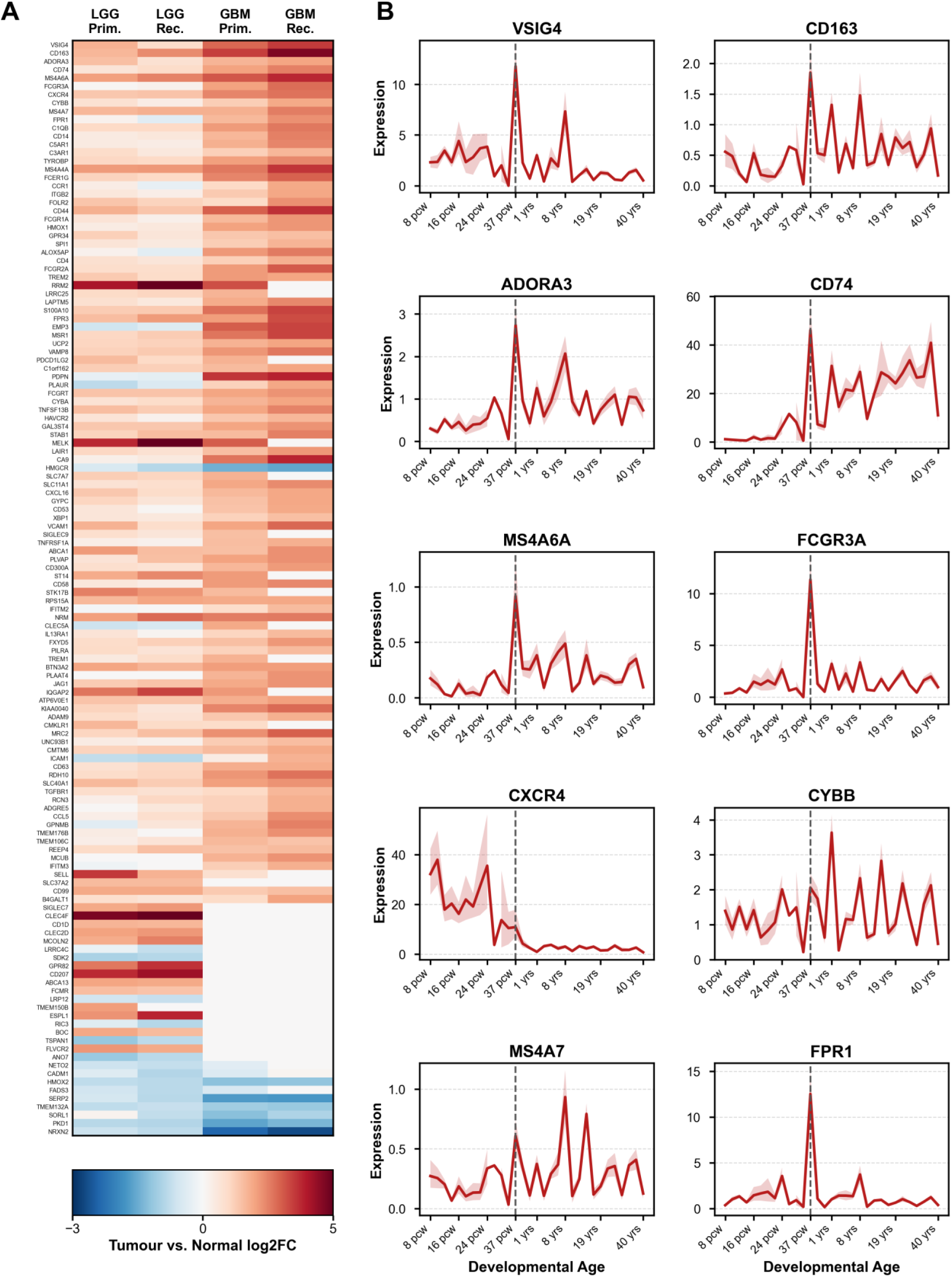
Tumour-associated expression and developmental trajectories of prioritized fetal-associated surfaceome candidates in glioma. **(A)** Heatmap showing tumour-versus-normal log₂ fold changes (log₂FC) for all 132 prioritized surfaceome candidates across four clinical cohorts: primary low-grade glioma (LGG), recurrent LGG, primary glioblastoma (GBM), and recurrent GBM. Genes are arranged according to their composite prioritization ranking (Table 4). The colour scale represents log₂FC values, with red indicating higher and blue indicating lower expression relative to the non-neoplastic reference. Grey or blank cells indicate unavailable cohort-specific differential-expression values. The heatmap illustrates variation in transcriptional enrichment across glioma grades and disease states (Supplementary Materials S3 and S9). **(B)** Developmental expression trajectories of the ten highest-ranked surfaceome candidates (VSIG4, CD163, ADORA3, CD74, MS4A6A, FCGR3A, CXCR4, CYBB, MS4A7, and FPR1), generated using the BrainSpan Atlas of the Developing Human Brain. Expression profiles span eight ordered developmental age categories, from 8 post-conception weeks (pcw) to 40 years. Red lines represent arithmetic mean expression within each age category, and shaded regions indicate bootstrap-based 95% confidence intervals. The vertical dashed line marks 37 pcw as a late-gestational reference point. Expression values were pooled across the available anatomical brain regions without region-specific stratification. These trajectories provide descriptive developmental context and do not independently establish fetal-specific expression or cellular identity (Methods **Section 2.6**; Supplementary Material S12).

To further investigate the developmental characteristics of these candidates, we examined the expression trajectories of the ten highest-ranked genes across human brain development using the BrainSpan dataset **(Methods Section 2.6**; **Figure 6B; Supplementary Material S12)**. The analysis revealed distinct developmental expression patterns, with several candidates exhibiting pronounced expression peaks around **37 post-conception weeks.** CXCR4 showed relatively high prenatal expression followed by a substantial decline after birth, whereas CD74 maintained expression into adulthood, with higher levels observed during later developmental stages. Other candidates, including VSIG4, CD163, ADORA3, and FCGR3A, also exhibited variable expression across developmental ages. **These findings demonstrated that genes associated with fetal-like signatures in GBM display heterogeneous developmental trajectories and are not necessarily restricted to fetal development**, suggesting that some may also perform physiological functions in the mature brain **(Figure 6B; Supplementary Material S12).**

**Given the continued expression of several candidates beyond fetal development, we next examined their physiological distribution across normal tissues to assess potential on-target, off-tumour liabilities.** Using GTEx-derived expression profiles, we evaluated all 132 candidates across 68 normal-tissue, tissue-subcompartment, and cell-sample categories **(Methods Section 2.6; Supplementary Material S13).** This analysis revealed considerable variation in peripheral expression, particularly in immune-rich tissues such as the spleen and lungs **(Table 5).** CD74 exhibited particularly high expression in the spleen (4249.05 TPM) and lungs (2820.14 TPM), while CD163 also showed substantial expression in these tissues (281.38 and 150.76 TPM, respectively). Similarly, VSIG4 was prominently expressed in the lungs (146.19 TPM) and spleen (91.84 TPM). Other prioritized candidates, including MS4A7, FCGR3A, and CXCR4, also demonstrated considerable peripheral expression, whereas FPR1 showed particularly high expression in whole blood (2099.77 TPM) (Table 5; Supplementary Material S13).

**Table 5.** Normal-tissue expression profiles of the ten highest-ranked fetal-associated surfaceome candidates.

| **Gene** | **Spleen** | **Lung** | **Liver** | **Whole blood** | **Highest peripheral expression (TPM)** |
|---|---|---|---|---|---|
| **VSIG4** | 91.84 | 146.19 | 2.85 | 33.19 | Lung (146.19) |
| **CD163** | 281.38 | 150.76 | 4.47 | 105.21 | Spleen (281.38) |
| **ADORA3** | 6.07 | 4.47 | 0.52 | 3.40 | Liver portal tract (12.05) |
| **CD74** | 4249.05 | 2820.14 | 130.66 | 1524.62 | Spleen (4249.05) |
| **MS4A6A** | 128.57 | 39.71 | 9.17 | 102.36 | Spleen (128.57) |
| **FCGR3A** | 164.82 | 50.61 | 3.91 | 155.09 | Spleen (164.82) |
| **CXCR4** | 363.96 | 105.51 | 7.23 | 562.91 | Ileal lymphoid aggregate (1192.13) |
| **CYBB** | 89.65 | 47.75 | 1.54 | 129.84 | Whole blood (129.84) |
| **MS4A7** | 218.85 | 69.73 | 3.80 | 16.92 | Spleen (218.85) |
| **FPR1** | 158.91 | 57.72 | 2.93 | 2099.77 | Whole blood (2099.77) |

*Values represent median transcript abundance (TPM) from GTEx v11 **(Supplementary Material S13).** The highest peripheral expression was determined across non-CNS tissue and tissue-subcompartment categories, including whole blood, while excluding cultured cell samples. Expression values represent bulk-tissue RNA abundance and do not directly establish cell-surface protein density, antigen accessibility, or clinical toxicity.*

These findings suggested the potential for **peripheral antigen sinks and on-target, off-tumour effects**, particularly in tissues containing abundant immune cell populations. Such expression may partly reflect contributions from **tissue-resident macrophages, including Kupffer cells in the liver, red pulp macrophages in the spleen, and alveolar macrophages in the lungs.** Consequently, targets such as CD163, VSIG4, and CD74 may require strategies that improve tumour selectivity or limit systemic exposure, including anatomically restricted administration or conditionally active approaches such as Intracerebral / Intracerebrovascular injection and **logic-gated CAR-T-cell therapies**^38,39^. These possibilities remain dependent on protein-level expression, cellular accessibility, and therapeutic modality **(Table 5; Supplementary Material S13).**

**In contrast to candidates with substantial peripheral expression, ADORA3 exhibited comparatively low expression across several major normal tissues**, including the liver (0.52 TPM), lungs (4.47 TPM), spleen (6.07 TPM), and whole blood (3.40 TPM). However, higher expression was observed in specific tissue compartments, including the liver portal tract (12.05 TPM). Its comparatively limited expression across the selected major peripheral tissues, together with its high druggability score **(Figure 5C**; **Table 4),** supports further investigation of ADORA3 as a candidate for systemic therapeutic approaches, particularly small molecules with suitable blood–brain barrier penetration. Nevertheless, its expression in specific normal-tissue compartments indicates that potential off-tumour effects must still be evaluated **(Table 5; Supplementary Materials S10 and S13).**

**Collectively, Figure 5 and Table 5 demonstrated that the prioritized surfaceome candidates exhibit distinct tumour-associated, developmental, and normal-tissue expression patterns.** Although several candidates showed strong enrichment in GBM, their continued expression during postnatal development and in peripheral tissues highlighted important considerations for therapeutic targeting. These findings provided an additional basis for distinguishing candidates that may benefit from locally delivered or highly selective therapies from those warranting investigation for systemic administration. However, transcript-level expression alone cannot establish protein accessibility, therapeutic selectivity, or safety, which will require further experimental validation.

### 3.7. Single-Cell and Spatial Characterization of Fetal-Associated Surfaceome Candidates in GBM

Having characterized the developmental and normal-tissue expression of the prioritized surfaceome candidates, we next investigated their cellular distribution and spatial organization within the GBM microenvironment. To identify the cell populations expressing these candidates, we analyzed the published UCSC multiomic-GBM single-cell transcriptomic atlas **(Methods Section 2.7; Supplementary Material S14). We first examined the overall cellular landscape using Uniform Manifold Approximation and Projection (UMAP)**, which distinguished annotated microglial, macrophage, monocyte, dendritic-cell, and granulocyte populations from other annotated and unannotated cells **(Figure 7A).** This provided a cellular reference for evaluating the expression of the prioritized candidates within GBM-associated myeloid lineages.

**Figure 7.**
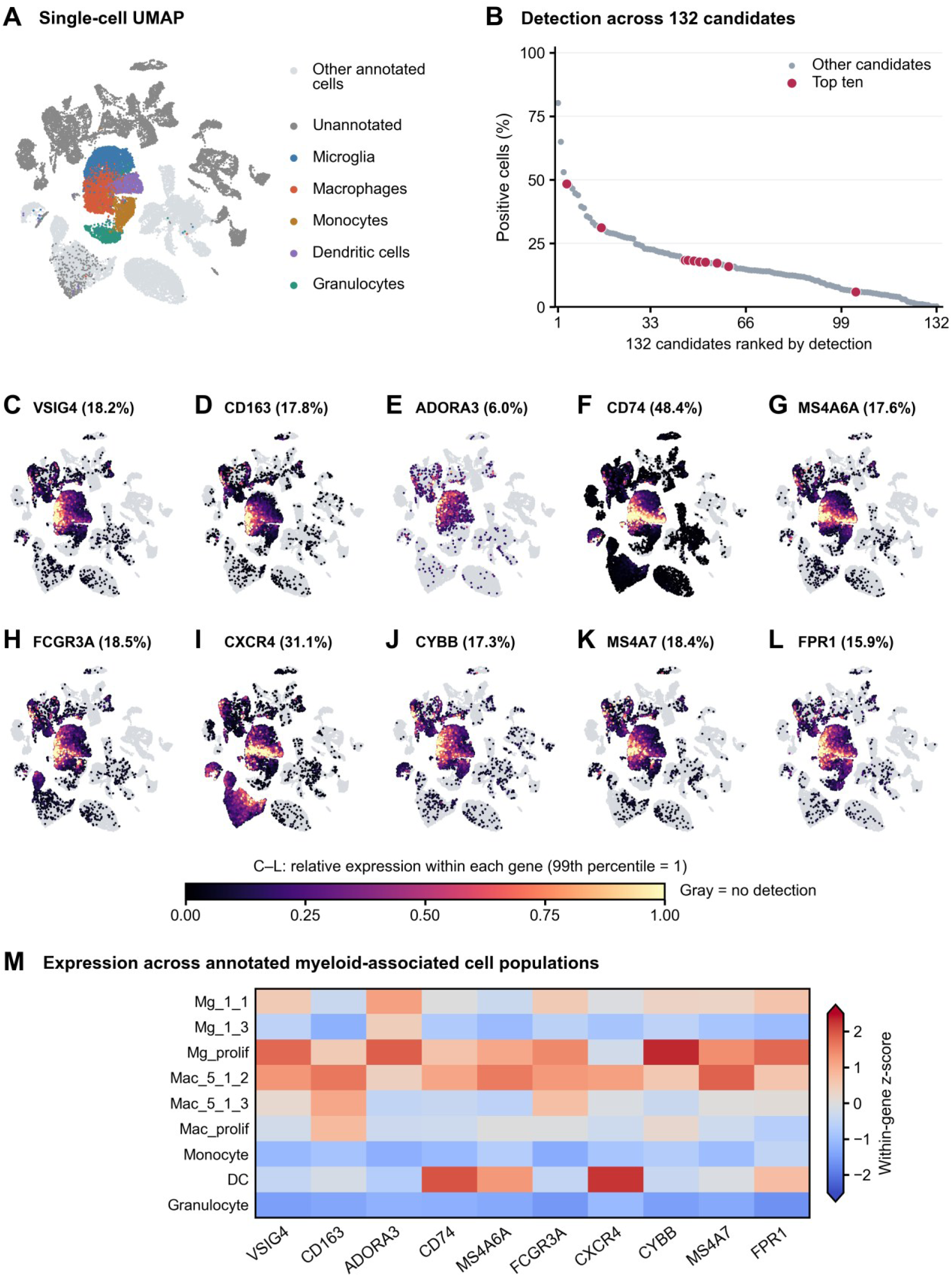
Single-cell distribution of prioritised candidate genes in the published GBM reference atlas. **(A)** Uniform Manifold Approximation and Projection (UMAP) of 36,545 cells with source-provided embedding coordinates, showing annotated microglial, macrophage, monocyte, dendritic-cell, and granulocyte populations alongside other annotated and unannotated cells. **(B)** Detection percentages for all 132 candidate genes, ranked by the fraction of UMAP-mapped cells with a positive supplied expression value; the ten highest-composite-score candidates are highlighted independently of their detection rank. **(C–L)** Expression of VSIG4, CD163, ADORA3, CD74, MS4A6A, FCGR3A, CXCR4, CYBB, MS4A7, and FPR1, respectively, on the same UMAP embedding. Percentages above each panel represent positive-expression cells among the UMAP-mapped subset. Grey indicates no detected expression; the colour guide shows within-gene relative expression, capped at each gene’s 99th percentile, so colour intensities are not directly comparable between genes. **(M)** Heatmap of mean expression across selected source-annotated myeloid-associated cell populations, standardized within each gene as a z-score across the displayed populations. Of 36,931 matrix barcodes, 386 lacked UMAP coordinates and were not included in the displayed UMAP analyses. Cells lacking usable cell-type annotations were identified as unannotated and excluded from cell-type-specific summaries, rather than assigned an inferred identity. Transcript detection does not establish protein surface abundance or co-expression of all targets within individual myeloid cells.

We next assessed the detection frequencies of all 132 candidates across the single-cell dataset (Figure 6B). The analysis revealed considerable variation in the proportion of cells expressing individual genes. Among the ten highest-ranked candidates, **CD74 showed the greatest detection frequency (48.4%), followed by CXCR4 (31.1%), whereas VSIG4 (18.2%), CD163 (17.8%), and ADORA3 (6.0%) were detected in smaller proportions of cells**. These findings indicated that the prioritized candidates differed considerably in their cellular representation, despite their relatively similar composite prioritization scores **(Figure 7B; Supplementary Material S14).**

To determine which cell populations contributed to these expression patterns, we mapped the ten highest-ranked candidates individually onto the single-cell UMAP **(Figure 7C–L).** The resulting expression maps revealed prominent transcriptional signals **within myeloid-associated clusters**, although the extent and distribution varied among genes. To further characterize these differences, we compared their mean expression across annotated myeloid-associated populations **(Figure 7M). VSIG4, ADORA3, FCGR3A, CYBB, and FPR1 showed their highest expression in proliferating microglia, whereas CD163, MS4A6A, and MS4A7 were most strongly represented in macrophages, particularly the Mac_5_1_2 populations**. In contrast, CD74 and CXCR4 showed their highest expression in dendritic cells, although both were also represented in other immune populations. **These findings supported the association of the prioritized fetal-signature-associated genes with distinct GBM myeloid populations, particularly microglial, macrophage, and dendritic-cell states (Figure 7M**; **Table 6; Supplementary Material S14).**

**Table 6.** Single-cell expression and spatial distribution of the ten prioritized fetal-associated surfaceome candidates in GBM.

| **Gene** | **Highest-expressing single-cell population** | **Spatial detection (%)** | **Highest-expression anatomical niche** | **Mean expression in niche** | **Niche detection (%)** |
|---|---|---|---|---|---|
| **VSIG4** | Proliferating microglia | 71.9 | Immune–glial niche | 3.66 | 93.9 |
| **CD163** | Macrophages | 58.8 | Microvascular proliferation | 3.84 | 90.4 |
| **ADORA3** | Proliferating microglia | 36.0 | Immune–glial niche | 1.53 | 61.3 |
| **CD74** | Dendritic cells | 92.0 | Immune–glial niche | 4.83 | 99.1 |
| **MS4A6A** | Macrophages | 48.0 | Immune–glial niche | 2.66 | 82.2 |
| **FCGR3A** | Proliferating microglia | 63.6 | Microvascular proliferation | 3.40 | 90.5 |
| **CXCR4** | Dendritic cells | 42.6 | Microvascular proliferation | 1.99 | 74.3 |
| **CYBB** | Proliferating microglia | 51.9 | Immune–glial niche | 2.22 | 77.5 |
| **MS4A7** | Macrophages | 44.1 | Immune–glial niche | 2.29 | 74.6 |
| **FPR1** | Proliferating microglia | 34.1 | Immune–glial niche | 1.60 | 64.1 |

*Single-cell populations correspond to the highest mean expression among the 30 annotated cell populations in Supplementary Material S14. The macrophage rows correspond to the published Mac\_5\_1\_2 cluster. Spatial detection is the percentage of positive observations among 100,488 GBM Visium spots. The highest-expression niche was identified from the source-defined anatomical features in Supplementary Material S15. Niche mean expression uses values supplied by UCSC without additional transformation. Detection percentages describe spots, not individual cells.*

**Having established the cellular associations of these candidates, we next investigated whether their expression also differed across anatomical regions of the GBM microenvironment.** Using the corresponding UCSC GBM Visium spatial transcriptomic dataset, we examined all 132 candidates across 100,488 GBM-classified spatial observations **(Methods Section 2.7; Supplementary Material S15).** All 132 genes were represented in the spatial expression feature matrix, although their detection frequencies varied considerably **(Figure 8A).** Among the ten leading candidates, **CD74 showed the highest spot-level detection frequency (92.0%), followed by VSIG4 (71.9%), FCGR3A (63.6%), and CD163 (58.8%). In contrast, ADORA3 (36.0%) and FPR1 (34.1%)** showed lower detection frequencies. These findings demonstrated substantial differences in the spatial representation of the prioritized candidates across GBM tissue **(Figure 8A; Supplementary Material S15).**

**Figure 8.**
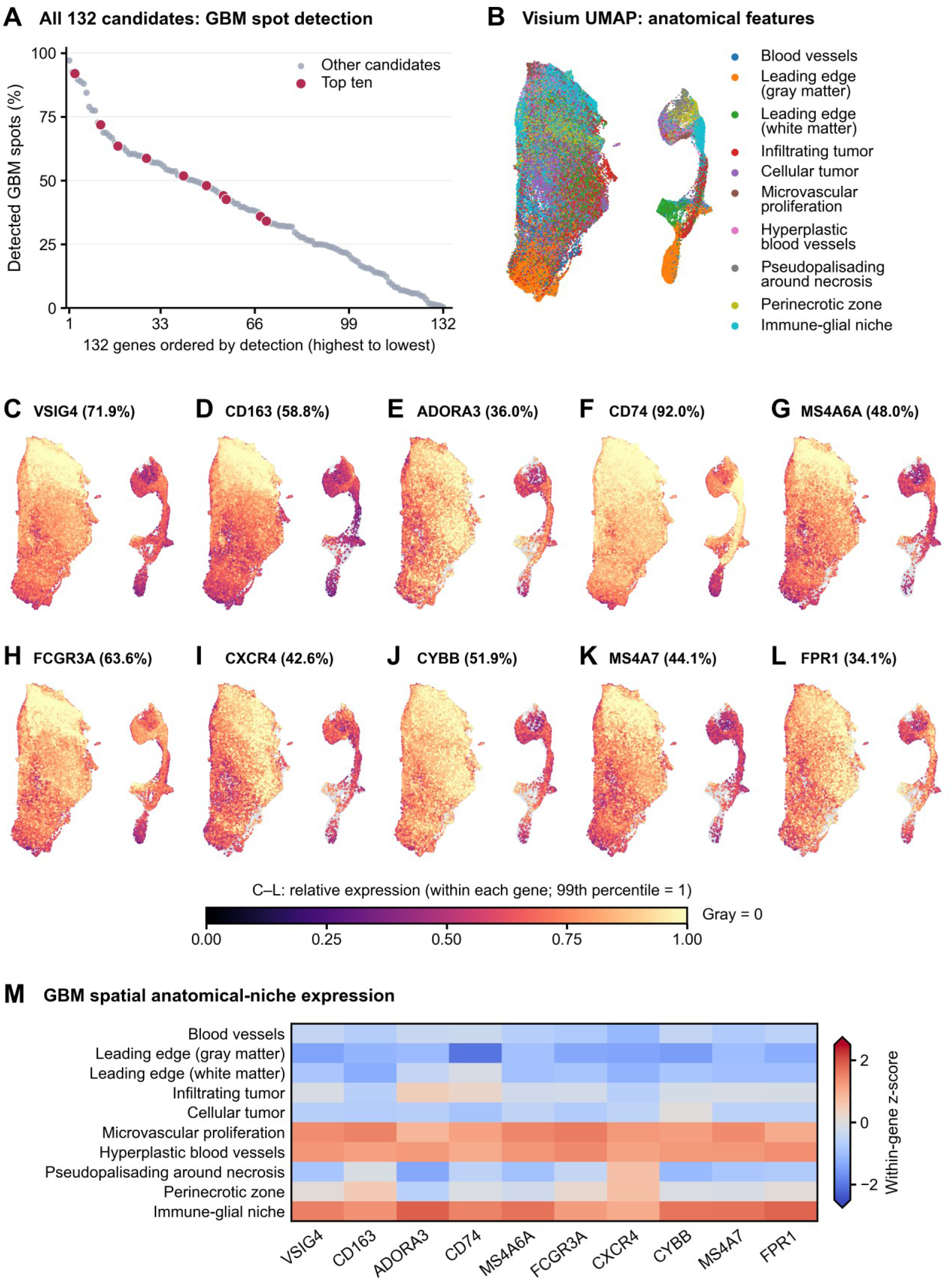
Visium spot-level distribution and anatomical-niche expression of candidate genes in GBM. **(A)** Detection frequency of the 132 curated candidates across 100,488 GBM-classified Visium spots, ordered by the percentage of spots with positive supplied expression values, with the ten prioritised candidates highlighted. **(B)** UMAP of GBM Visium observations coloured by source-defined anatomical-feature annotations: blood vessels, leading-edge grey matter, leading-edge white matter, infiltrating tumour, cellular tumour, microvascular proliferation, hyperplastic blood vessels, pseudopalisading around necrosis, perinecrotic zone, and immune–glial niche. **(C–L)** UMAP expression maps for VSIG4, CD163, ADORA3, CD74, MS4A6A, FCGR3A, CXCR4, CYBB, MS4A7, and FPR1, respectively. Displayed percentages are positive-spot detection frequencies (71.9%, 58.8%, 36.0%, 92.0%, 48.0%, 63.6%, 42.6%, 51.9%, 44.1%, and 34.1%, respectively). Grey spots have zero supplied expression; coloured spots use a separate within-gene scale capped at the 99th percentile, so colours are not measures of cross-gene absolute abundance. **(M)** Heatmap of mean expression across the ten source-defined anatomical features, converted to within-gene z-scores to illustrate relative niche preferences. Seven targets had their highest mean expression in the immune–glial niche and three (CD163, FCGR3A, and CXCR4) in microvascular proliferation. UMAP reflects transcriptomic relationships, not anatomical distance; original tissue-coordinate maps are provided in Supplementary Material S16. Each Visium spot may encompass multiple cells, and these data do not directly establish single-cell localization (Supplementary Material S15).

To investigate the anatomical context of these expression patterns, we examined the source-defined spatial annotations using a **Visium UMAP (Figure 8B).** The annotated observations represented distinct tumour-associated anatomical features, including the **immune–glial niche, microvascular proliferation, hyperplastic blood vessels, perinecrotic regions, pseudopalisading around necrosis, and tumour leading edges**. Mapping the ten prioritized genes onto the same UMAP revealed heterogeneous expression distributions across these annotated regions **(Figure 8C–L).** Although several candidates showed widespread detection, their relative expression varied across anatomical compartments, suggesting that their transcriptional representation was not uniform throughout the tumour. These findings provided spatial context for the cellular associations observed in Figure 6 and highlighted differences in candidate expression across GBM-associated anatomical features **(Figure 8C–L; Supplementary Materials S15 and S16).**

**To quantify these anatomical differences, we compared the mean expression of the ten candidates across the annotated GBM spatial niches (Figure 8M**). Seven of the ten candidates showed their highest mean expression in **the immune–glial niche**, whereas CD163, FCGR3A, and CXCR4 showed their highest expression in regions classified as microvascular proliferation **(Table 6).** Several candidates also exhibited substantial expression in hyperplastic blood vessels and perinecrotic regions, while expression was generally lower at the gray-matter leading edge and within regions classified as cellular tumour. For example, VSIG4 showed a mean expression of 3.66 in the immune–glial niche compared with 1.37 at the gray-matter leading edge. Similarly, CD163 showed a mean expression of 3.84 in microvascular proliferation regions compared with 1.04 at the gray-matter leading edge. **These findings indicated that the prioritized candidates were particularly enriched within immune-associated and vascular-remodelling regions of the GBM microenvironment (Figure 8M**; **Table 6; Supplementary Material S15).**

Representative spatial tissue-coordinate maps further demonstrated considerable variation in candidate expression between GBM sections **(Supplementary Material S16).** For example, CD163 detection ranged from 6.1% of spots in section SNU34A to 93.9% in SNU43A, highlighting substantial inter-section heterogeneity. These observations suggested that the anatomical distribution of individual candidates may vary considerably across tumour specimens and regions.

Together, Figures 7 and 8 provided complementary single-cell and spatial evidence linking the prioritized fetal-associated surfaceome candidates to GBM myeloid populations and immune–vascular anatomical niches. **Single-cell analysis identified distinct microglial, macrophage, and dendritic-cell expression patterns, while spatial analysis revealed prominent representation within immune–glial and vascular-associated regions**. These findings strengthened the cellular and microenvironmental context of the prioritized targets and supported their further investigation for therapeutic applications. However, because **Visium measurements represent multicellular spots, spatial expression alone does not establish cell-specific localization or developmental reprogramming within individual cells.**

### 3.8. Structural Pharmacoinformatics Evaluates Biophysical Target Tractability

Having established the cellular and spatial distribution of the prioritized surfaceome candidates within the GBM microenvironment, we next investigated their potential interactions with representative therapeutic agents using molecular docking. Four leading candidates: **VSIG4, CD163, ADORA3, and CXCR4**, were selected to evaluate two therapeutic approaches: antibody-based targeting of extracellular receptors and small-molecule modulation of G-protein-coupled receptors (GPCRs) **(Methods Sections 2.8.1–2.8.2; Figure 9).**

**Figure 9.**
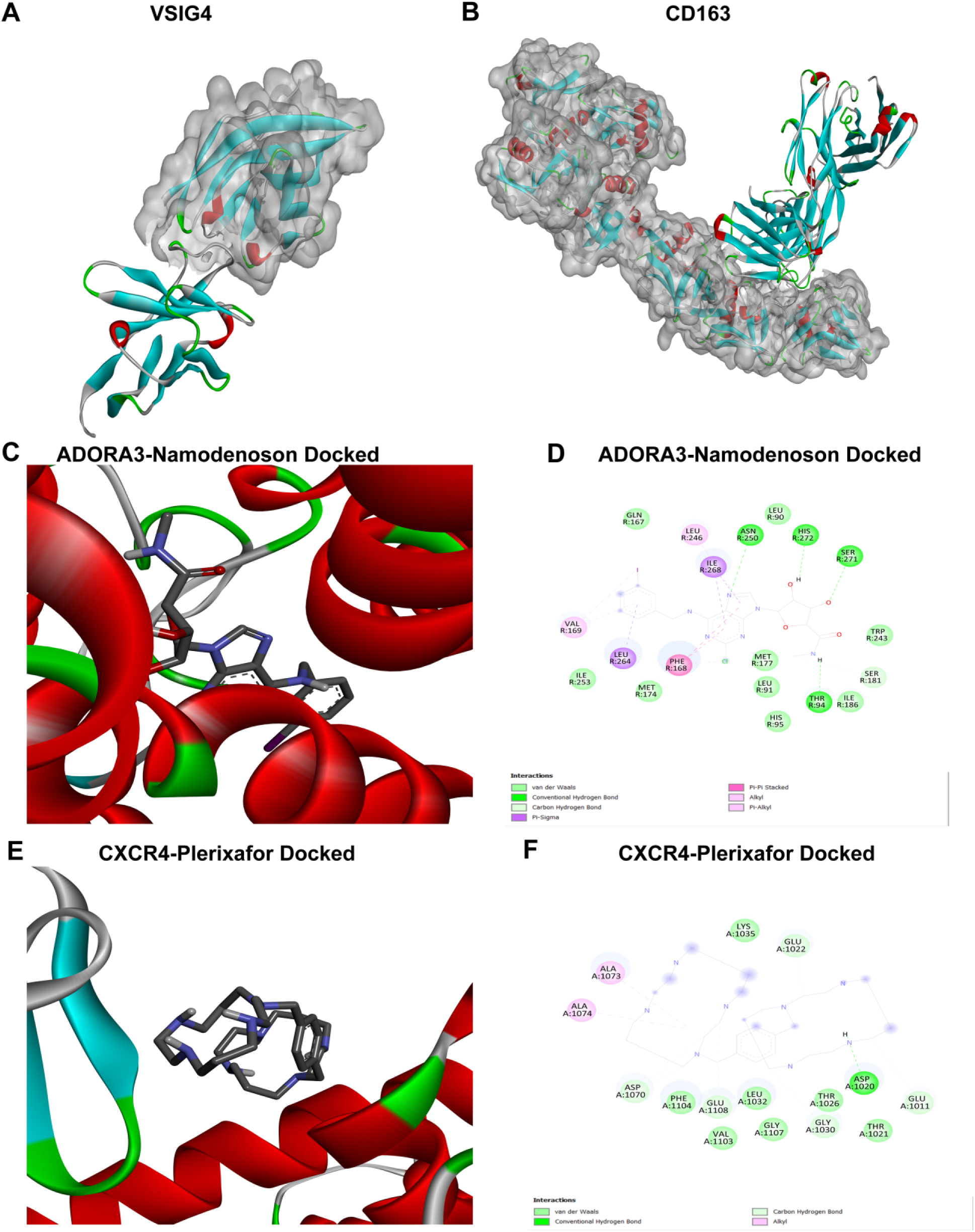
Exploratory macromolecular and small-molecule docking of four prioritised targets. **(A)** ClusPro Antibody Mode model of the VSIG4 receptor with a previously characterised VSIG4-binding nanobody, illustrating the predicted protein–protein interface. **(B)** ClusPro model of the CD163 extracellular receptor with a trastuzumab-derived antibody Fab framework, illustrating a candidate docking interface; the displayed Fab is not an experimentally validated CD163-targeting therapeutic. **(C,D)** Predicted three-dimensional pose **(C)** and two-dimensional receptor–ligand interaction diagram **(D)** for the ADORA3 agonist namodenoson, using the ADORA3 structural model and AutoDock Vina workflow. **(E,F)** Predicted three-dimensional pose **(E)** and two-dimensional interaction diagram **(F)** for the CXCR4 antagonist plerixafor. The diagrams indicate modelled spatial contacts, including hydrogen-bond, hydrophobic, and aromatic interactions where indicated by the docking analysis. ClusPro cluster ranks and weighted scores describe computational docking outcomes, and Vina scores are empirical model predictions rather than experimentally determined binding free energies. These simulations are hypothesis-generating and do not establish binding specificity, effective target engagement in GBM, antibody-drug conjugate feasibility, or therapeutic activity.

We first examined the potential antibody-binding interfaces of VSIG4 and CD163 using ClusPro Antibody Mode **(Methods Section 2.8.2).** Docking of VSIG4 with its previously characterized nanobody produced a leading cluster containing **117 models**, with a representative weighted score of **−199.9**. Structural examination indicated that the predicted interaction predominantly involved the nanobody’s complementarity-determining region 3 (CDR3), supporting a plausible antibody–receptor binding orientation **(Figure 9A).** Similarly, docking of CD163 with a trastuzumab-derived antibody fragment identified two equally populated leading clusters, each containing **37 models**. The representative structure of Cluster 0 had a weighted score of **−370.5**, suggesting a potential antibody-accessible binding interface **(Figure 9B).** Together, these findings provided preliminary structural support for further investigation of antibody-based approaches against VSIG4 and CD163.

Having examined antibody-based targeting, we next investigated small-molecule interactions with ADORA3 and CXCR4 using AutoDock Vina **(Methods Section 2.8.1)**. Namodenoson, a selective ADORA3 agonist, was chosen because ADORA3 activation has shown antitumour effects in selected preclinical cancer models, suggesting that receptor activation, rather than inhibition alone, may warrant therapeutic investigation. However, the relevance of agonist-mediated signalling in GBM remains to be established (Detailed in Discussion Section 4.3). Docking of namodenoson yielded a predicted binding energy of **−9.3 kcal/mol**, with the ligand positioned within the ADORA3 receptor-binding pocket (Figure 9C). Two-dimensional interaction mapping revealed a network of conventional hydrogen bonds involving **Asn250, His272, Ser271, and Thr94**, together with **π–π stacking involving Phe168**. Additional π–sigma and hydrophobic interactions involving Ile268, Leu264, and neighbouring residues further contributed to the predicted ligand–receptor interaction profile **(Figure 9D).** These findings supported a plausible binding orientation for namodenoson within the ADORA3 receptor pocket.

In comparison, docking of the CXCR4 antagonist plerixafor produced a predicted binding energy of **−6.7 kcal/mol**, with the ligand occupying a receptor-associated binding region **(Figure 9E).** Interaction mapping identified a **conventional hydrogen bond involving Asp A:1020**, together with **alkyl interactions involving Ala A:1073 and Ala A:1074**. Additional van der Waals and carbon–hydrogen contacts were observed within the surrounding binding environment, which included residues such as Glu A:1022, Asp A:1070, and Phe A:1104 **(Figure 9F).** These interactions supported a plausible docked configuration of plerixafor within CXCR4, although the predicted binding energy and interaction geometry do not independently establish experimental binding affinity or antagonist activity.

**Collectively, it provided preliminary structural evidence supporting the pharmacological investigation of four prioritized GBM-associated surfaceome candidates through distinct therapeutic modalities.** VSIG4 and CD163 exhibited predicted antibody-binding interfaces, while ADORA3 and CXCR4 demonstrated computationally favourable interactions with their respective small-molecule ligands. These findings complemented the transcriptomic and spatial analyses by extending target prioritization to structural interaction feasibility. Nevertheless, experimental validation remains necessary to establish binding affinity, specificity, functional consequences, and therapeutic efficacy in GBM.

### 3.9. Mechanistic Integration Identifies Potentially Targetable Myeloid Signalling Networks in GBM

Having established the cellular distribution, spatial enrichment, and preliminary structural tractability of the prioritized surfaceome candidates **(Sections 3.7–3.8),** we next investigated how their associated molecular interactions might contribute to GBM progression and provide opportunities for therapeutic intervention. A literature-guided mechanistic functional network module was constructed using the ten highest-ranked candidates, integrating established receptor–ligand interactions, intracellular signalling pathways, and exploratory molecular associations **(Methods Section 2.9**; **Figure 10**). The resulting network module identified several functionally distinct mechanisms potentially involved in myeloid recruitment; immune suppression and evasion; support of the perivascular niche and vascular recovery after therapy; T-cell exhaustion; chemoresistance; tumour proliferation, migration and invasion; stemness; tumour recurrence and adaptation to microenvironmental stressors, including hypoxia, oxidative stress, ECM remodelling, lipotoxicity, inflammation and metabolic alterations **as described below:**

**Figure 10.**
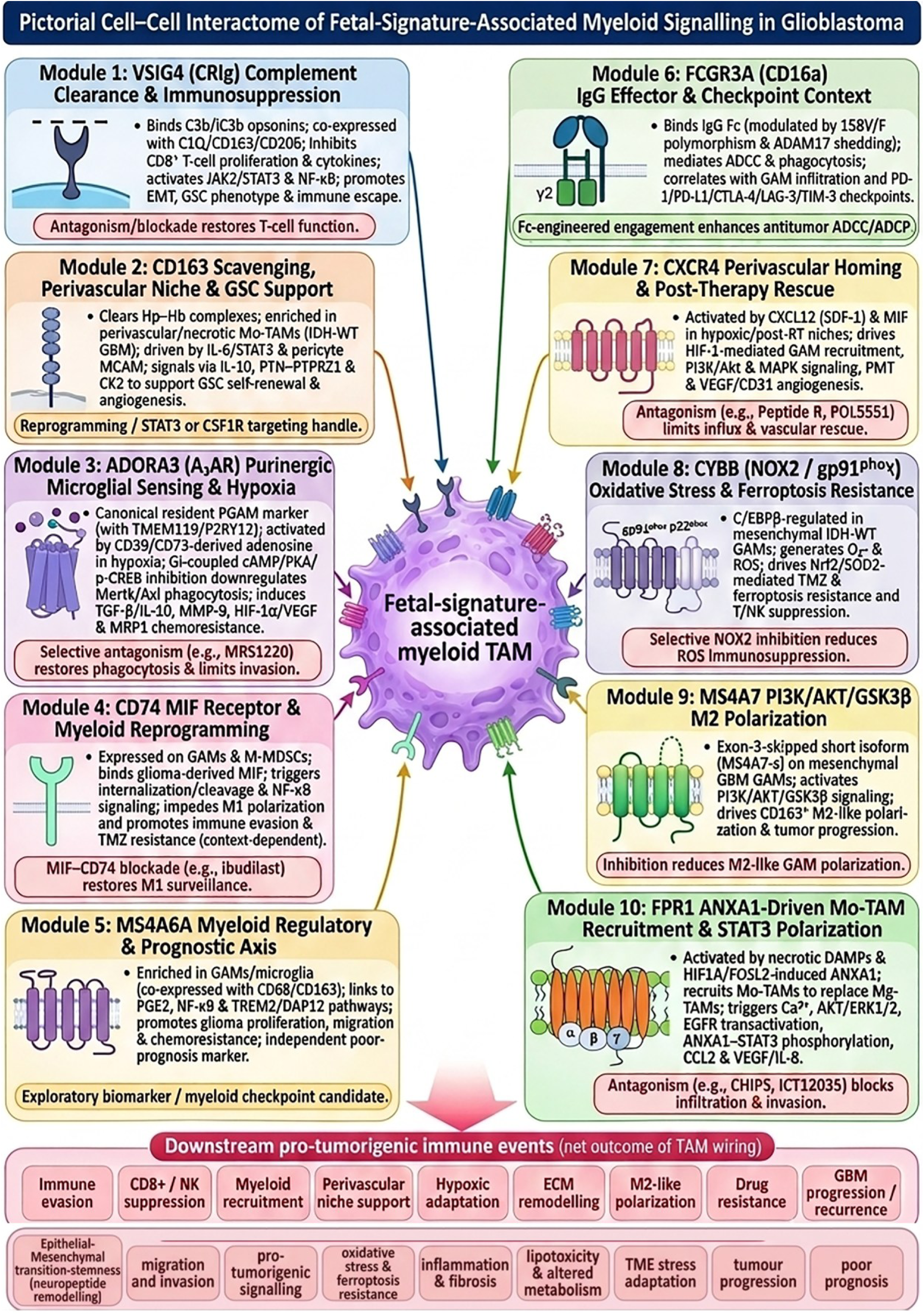
Pictorial Cell–Cell Interactome and Functional Modular Architecture of Fetal-Signature-Associated Myeloid Glioblastoma-Associated Macrophages/Microglia (GAMs) in Glioblastoma. Schematic synthesis integrating the 10 prioritized fetal-signature-associated myeloid surface receptors (**Modules 1–10**) embedded on the plasma membrane of a composite glioblastoma-associated macrophage/microglia (**GAM**, centre), their cognate ligands/cellular partners, downstream intracellular signalling cascades, net pro-tumourigenic consequences, and therapeutic modulation strategies. Details of the role of each module in glioblastoma/high grade glioma pathology are provided in the results **section 3.9**. **Bottom Panels:** Convergence of Modules 1–10 onto hallmark downstream pro-tumourigenic immune events.

**Module 1 — VSIG4 (CRIg) Complement Clearance & Immunosuppression:** The V-set and immunoglobulin domain-containing receptor VSIG4 recognizes complement opsonins (C3b/iC3b) and co-expresses with immunosuppressive myeloid signatures (C1Q, CD163, CD206) ^47–49^ and help sustain tumour supportive microenvironment . Engagement suppresses CD8^+^ effector T-cell proliferation and cytokine production ^50,51^, activates JAK2/STAT3 pathway^51–53^, promotes epithelial–mesenchymal transition (EMT), glioma stem-like cell (GSC) phenotypes which can lead to ADM mediated neuropeptide remodelling^54,55^, immune escape^48,51^, and reduced immunotherapy responsiveness ^48,50^. In the glioma microenvironment higher VSIG4 levels are tied to tumor progression and worse prognosis^56,57^. Receptor blockade restores anti-tumour T-cell activity or promotes macrophage reprogramming^48–50^.

**Module 2 — CD163 Scavenging, Perivascular Niche Support, Vascular recovery & GSC Support:** The nine-domain scavenger receptor CD163 widely expressed on anti-inflammatory or M2-like tumour-associated macrophages/microglia in gliomas, clears haemoglobin–haptoglobin (Hp–Hb) complexes, capturing extracellular iron to directly fuel cell division and enabling resistance to ferroptosis ^58^. It is enriched in perivascular and necrotic monocyte-derived TAMs (Mo-TAMs), particularly in IDH-wildtype glioblastoma ^59–63^. Induced via IL-6/STAT3 and pericyte MCAM crosstalk^63,64^, CD163 signals through IL-10, pleiotrophin (PTN)–PTPRZ1, and casein kinase 2 (CK2) to sustain GSC self-renewal and angiogenesis^59,63,65^, serving as a macrophage reprogramming or STAT3/CSF1R targeting handle^60–63^. In recurrent GBM, CD163-positive macrophages have been identified within collagen-enriched perivascular regions associated with extracellular matrix (ECM) deposition and vascular remodelling. These observations implicate CD163-positive macrophage populations in tumour-associated niche organization but do not establish that CD163 directly mediates collagen degradation or matrix deposition. Accordingly, CD163 may be particularly useful as a receptor-directed therapeutic delivery or macrophage-reprogramming target rather than a receptor requiring indiscriminate functional inhibition^66,67^.

**Module 3 — ADORA3 (A3AR) Purinergic Microglial Sensing, Hypoxia adaptation, invasion and drug resistance:** A canonical homeostatic marker of brain-resident peritumoural glioma-associated microglia (PGAMs, alongside TMEM119 and P2RY12) ^68,69^, the 7-transmembrane A3 adenosine receptor senses high extracellular adenosine generated by CD39/CD73 in hypoxic niches^68,70^. Gi-coupled inhibition of cAMP/PKA/p-CREB downregulates phagocytic receptors (Mertk, Axl), impairing cellular debris clearance ^70^, while inducing TGF-β /IL-10, MMP-9, HIF-1α/VEGF, and MRP1-mediated chemoresistance; selective antagonism (e.g., MRS1220) restores phagocytosis and curbs invasion ^70–72^. In glioma stem-like cells, ADORA3 activation has been associated with increased migration and invasion, while regulation of the MRP1 drug-efflux transporter provides a mechanistic link to chemoresistance. These findings support investigation of ADORA3 antagonism to limit selected tumour-promoting responses. Conversely, selective ADORA3 agonists have exhibited antitumour activity in other malignancies. Consequently, therapeutic agonism (Namodenoson) or antagonism (such as MRS1220 or MRS1523 in preclinical models) must be determined according to cellular context, downstream signalling, and disease-specific functional responses. The invasion and chemoresistance findings shown here derive primarily from malignant glioma stem-like cells rather than directly validated GBM myeloid-cell mechanisms **_71,73,74_**.

**Module 4 — CD74-MIF Receptor & Myeloid Reprogramming:** Expressed on GAMs and monocytic myeloid-derived suppressor cells (M-MDSCs) ^75,76^, CD74 binds paracrine glioma-derived macrophage migration inhibitory factor (MIF), undergoes internalisation to trigger NF-κB signalling, and promotes immune evasion and temozolomide (TMZ) resistance in a context-dependent manner^75,77,78^. MIF–CD74 blockade (e.g., ibudilast) restores M1 surveillance^75^.

**Module 5 — MS4A6A Myeloid Regulatory & Prognostic Axis:** MS4A6A is enriched in GAMs and microglia (co-expressing with CD68 and CD163) ^79,80^. This four-transmembrane protein interfaces with the prostaglandin PGE2, NF-κB, and TREM2/DAP12 regulatory networks to promote glioma proliferation, migration, invasion, and chemoresistance, thereby representing an independent marker of poor prognosis and an exploratory myeloid checkpoint candidate. Since direct causal roles and validated therapeutic intervention strategies remain insufficiently established, functional investigation is required before specific agonist- or antagonist-based approaches can be recommended^79–81^.

**Module 6 — FCGR3A (CD16a) IgG Effector & Checkpoint Context:** Paired with the transmembrane gamma 2 signalling dimer, FCGR3A binds the Fc region of IgG (modulated by the 158V/F polymorphism and ADAM17 shedding) to mediate antibody-dependent cellular cytotoxicity (ADCC) and phagocytosis, correlating with GAM infiltration and immune checkpoints (PD-1, PD-L1, CTLA-4, LAG-3, TIM-3)^82^. Fc-engineered antibody engagement enhances anti-tumour ADCC/ADCP^83^. However, the consequences of endogenous immune-complex signalling within the GBM myeloid compartment remain context-dependent ^82^.

**Module 7 — CXCR4 Perivascular Homing & Post-Therapy Rescue:** Activated by CXCL12 (SDF-1) and MIF within hypoxic and post-radiotherapy niches ^84–86^, CXCR4 drives HIF-1-mediated GAM recruitment, PI3K/Akt and MAPK signalling, proneural-to-mesenchymal transition (PMT), and VEGF/CD31-associated neovascularization post-irradiation vasculogenesis and tumour regrowth -^84–89^. Antagonism (e.g., Peptide R, POL5551) limits myeloid influx and vascular rescue ^86^. CXCR4-dependent recruitment may also facilitate the accumulation of matrix-remodelling cellular populations and maintenance of invasive perivascular niches. Pharmacological antagonism of CXCR4, including investigation of plerixafor, therefore represents a strategy for limiting tumour-supportive myeloid recruitment and vascular recovery after treatment ^90,91^.

**Module 8 — CYBB (NOX2 / gp91phox) Oxidative Stress & Ferroptosis Resistance:** Regulated by C/EBPβ in mesenchymal IDH-wildtype GAMs, the gp91phox–p22phox NADPH oxidase complex generates superoxide (O₂•⁻) and reactive oxygen species (ROS), driving Nrf2/SOD2-mediated resistance to TMZ and ferroptosis alongside T/NK-cell suppression. Selective NOX2 inhibition mitigates ROS-mediated immunosuppression ^92,93^.

**Module 9 — MS4A7-PI3K/AKT/GSK3β M2 Polarization:** The exon-3-skipped plasma membrane isoform (MS4A7-s) on mesenchymal glioblastoma GAMs activates PI3K/AKT/GSK3β signalling to reinforce CD163^+^ M2-like polarization, immunoregulatory, angiogenic, and tissue-remodelling programmes characteristic of tumour-supportive myeloid states and tumour progression; targeted inhibition dampens M2-like GAM skewing^94^.

**Module 10 — FPR1-ANXA1-Driven Mo-TAM Recruitment & STAT3 Polarization:** Activated by necrotic damage-associated molecular patterns (DAMPs) and HIF-1α**/**FOSL2-induced Annexin A1 (ANXA1), G_α\β\γ_ -coupled FPR1 recruits peripheral Mo-TAMs to replace resident Mg-TAMs, triggering intracellular Ca_2_^+^mobilization, AKT/ERK1/2 activation, EGFR transactivation, ANXA1–STAT3 phosphorylation, and CCL2 and VEGF/IL-8 secretion ^95,96^. Recent experimental studies have further linked hypoxic mesenchymal-like glioma stem-cell programmes to ANXA1 secretion and FPR1-associated macrophage responses in recurrent disease. These interactions can support tumour progression and may contribute indirectly to the establishment of invasive and ECM-remodelled niches. Inhibition of ANXA1–FPR1 signalling may therefore attenuate tumour-driven macrophage polarization, although its effects on physiological innate immune responses must be considered^97^.Antagonism (e.g., CHIPS, ICT12035) blocks infiltration and invasion ^95,96^.

**Collectively, this exercise identified several complementary mechanisms through which fetal-signature-associated myeloid programmes could influence the GBM microenvironment.** Pathways such as CXCL12–CXCR4, ANXA1–FPR1, MIF–CD74, and MS4A7-s-associated signalling provide potential opportunities to interfere with tumour-supportive recruitment, immune suppression, and macrophage polarization. Other candidates, including CD163 and FCGR3A, may offer alternative opportunities for selective therapeutic delivery or enhancement of immune effector functions, while VSIG4, CYBB, ADORA3, and MS4A6A require context-specific functional assessment. Together, these findings provide a mechanistic basis for prioritizing distinct therapeutic strategies rather than indiscriminately inhibiting all myeloid-associated targets.

## 4. DISCUSSION

### 4.1. Developmental Reprogramming as an Interpretive Framework for Glioblastoma

Glioblastoma (GBM) is characterized by extensive transcriptional heterogeneity across malignant, immune, vascular and stromal compartments. Although cellular plasticity and interactions within the tumour microenvironment are increasingly recognized as important determinants of glioma progression, the extent to which these alterations involve the re-engagement of developmental transcriptional programmes remains incompletely understood^3,7,9^. In the present study, we investigated the predefined hypothesis that gliomas, particularly GBM, exhibit features of fetal-associated developmental reprogramming. Importantly, this hypothesis guided the study design without restricting the initial analytical interrogation to predetermined developmental categories or cellular identities. We first performed unbiased cell-type enrichment analysis across primary and recurrent glioma cohorts and subsequently contextualised the resulting enrichment landscape against fetal- and embryonic-associated reference signatures. This approach enabled the investigation of developmental-associated programmes across disease states while retaining the breadth of the initial cell-type analysis.

Classification of 385 unique enriched signatures revealed substantial differences in their representation across low-grade and high-grade gliomas and between primary and recurrent disease. To summarize these differences quantitatively, we developed the baseline-normalized Developmental Shift Index (DSI), which captures cumulative statistical enrichment of fetal- and embryonic-associated signatures relative to primary low-grade glioma (pLGG), assigned a reference value of 100%. The DSI values were 100.00% in pLGG, 8.45% in recurrent LGG (rLGG), 209.9% in primary GBM (pGBM) and 234.6% in recurrent GBM (rGBM). Thus, aggregate developmental-associated enrichment in pGBM and rGBM was approximately 2.10-fold and 2.35-fold, respectively, relative to the pLGG reference.

These differences indicate a substantially greater representation of fetal- and embryonic-associated enrichment signatures in GBM within the analytical framework employed. **Importantly, DSI is a relative measure of aggregate statistical enrichment, not a direct estimate of fetal-like cell abundance, cellular dedifferentiation or the magnitude of developmental regression.** Rather, it provides a comparative framework for assessing the representation of developmental reference programmes across glioma disease states.

The observed enrichment supports the concept of **oncofetal reprogramming**, whereby malignant and tumour-associated cellular compartments may re-engage selected transcriptional features associated with developmental states^18,21,22^. Such reprogramming need not represent a complete reversal to an embryonic or fetal phenotype; instead, it may reflect the context-dependent redeployment of developmental programmes within the evolving tumour microenvironment^18,21,24^. This interpretation provides a developmental perspective for understanding GBM transcriptional complexity and establishes a rationale for investigating whether particular cellular lineages, especially tumour-associated myeloid populations, exhibit fetal-associated molecular features with functional and therapeutic relevance.

#### 4.1.1. Reduced Developmental-Associated Enrichment in Recurrent Low-Grade Glioma

An intriguing observation was the markedly reduced cumulative fetal- and embryonic-associated enrichment in rLGG (DSI = 8.45%) compared with pLGG (100.00%) and both GBM cohorts. This indicates substantially lower representation of developmental-associated enrichment signatures in the recurrent LGG cohort within the analytical framework employed. However, it should not be interpreted as definitive evidence of depletion of fetal-like cellular populations, loss of developmental plasticity or reversal of previously activated programmes. Rather, the difference may reflect changes in tumour-associated cellular composition, microenvironmental organization, transcriptional states and the statistical characteristics of the respective cohorts^9,98^.

Several non-mutually exclusive biological explanations merit consideration. First, vascular organization and blood–brain barrier (BBB) integrity may influence the composition of the tumour-associated immune compartment. GBM is frequently associated with abnormal vascular architecture, microvascular proliferation and varying degrees of BBB disruption, which can influence recruitment of peripheral immune cells, including monocyte-derived macrophages^4,10,12,13^. Lower-grade gliomas may exhibit comparatively less extensive vascular abnormalities, although vascular integrity varies with tumour biology and disease stage. Differences in vascular organization and immune-cell trafficking could therefore contribute to variations in myeloid-associated developmental signatures^4,10,14^.

Second, differences in hypoxic and metabolic microenvironments may influence the transcriptional programmes represented in the tumour-associated cellular landscape. GBM frequently exhibits intratumoural hypoxia, necrosis and associated tissue-remodelling responses^4,13^. Hypoxia- and injury-associated signalling pathways, including those involving TGF-β, VEGF, CSF1 and APOE, participate in regulating tumour-associated myeloid and stromal responses^4,11,13,21^. Some of these processes, particularly ECM remodelling, immune regulation and tissue organization, may share transcriptional components with programmes represented in fetal developmental reference populations^21,22,24^. Consequently, differences in hypoxic and injury-associated microenvironments could influence apparent fetal-associated enrichment without indicating the presence of developmentally reverted cells.

Third, differences in the underlying cellular states and lineage-associated transcriptional programmes of lower-grade and high-grade gliomas may contribute to the observed patterns. Lower-grade gliomas, particularly within molecularly defined subgroups, can exhibit characteristics associated with differentiated neural and glial lineages, including oligodendrocyte progenitor-like and astrocytic states. GBM encompasses a broader range of malignant cellular phenotypes and microenvironmental interactions. Changes in the relative representation of neural/glial, myeloid, vascular and stromal signatures could therefore contribute to differences in aggregate developmental enrichment^4,9^.

Fourth, treatment-associated selection and tissue remodelling may influence the cellular landscape of recurrent glioma. Radiotherapy and alkylating chemotherapy impose biological selection pressures on tumour cells and can modify the surrounding microenvironment. Treatment-associated vascular alterations, tissue injury, reactive gliosis and repair responses may influence the abundance or transcriptional characteristics of different cellular populations ^9,18^. However, the contribution of individual treatment-related mechanisms cannot be established from the observed DSI differences alone.

Fifth, the composition and activation states of the myeloid compartment may contribute to differences in developmental-associated enrichment. Glioma-associated myeloid populations comprise resident microglia and recruited monocyte-derived macrophages, which differ in developmental origin, lineage-associated characteristics and responses to the tumour microenvironment. Resident microglia originate from embryonic yolk-sac progenitors, whereas recruited monocyte-derived macrophages arise from hematopoietic progenitors^14,16,23^. Differences in their relative representation and transcriptional adaptations could influence the contribution of myeloid-associated developmental signatures. Nevertheless, the embryonic origin of resident microglia does not establish that their adult tumour-associated transcriptional states are fetal-like ^18,21^.

Methodological limitations are particularly relevant to this comparison. The rLGG cohort comprised only 14 specimens, compared with 516 pLGG specimens. This substantial imbalance may influence statistical power, differential expression detection, and subsequent identification of enriched cell-type signatures. The lower rLGG DSI may therefore partly reflect cohort size and statistical sensitivity rather than an exclusively biological reduction in developmental-associated programmes. Differences in molecular subtype composition, including IDH status and other disease-defining characteristics, may introduce additional confounding^19^. Accordingly, these findings represent cohort-level enrichment patterns rather than evidence of longitudinal developmental changes within individual tumours.

Within this context, we use *fetalization* operationally to describe increased representation of, or transcriptional resemblance to, programmes identified in fetal and embryonic reference populations. **This terminology does not imply complete developmental reversal, derivation from fetal lineages or acquisition of fetal cellular functions.** Similarity may arise through reactivation of shared transcriptional programmes, inflammatory activation, tissue-injury responses, ECM remodelling, phagocytic activity or differences in cellular composition. The simultaneous representation of mature neural and glial signatures alongside fetal-associated signatures is consistent with the extensive cellular heterogeneity of the glioma microenvironment.

#### 4.1.2. Enhanced Developmental-Associated Enrichment in Primary and Recurrent GBM

In contrast to the reduced enrichment observed in rLGG, both GBM cohorts exhibited substantially elevated DSI values relative to pLGG. The DSI reached 209.9% in pGBM and 234.6% in rGBM, corresponding to approximately 2.10-fold and 2.35-fold enrichment, respectively. These observations indicate that fetal- and embryonic-associated transcriptional signatures are more strongly represented in GBM than in the pLGG reference cohort. Their aggregate enrichment remains elevated in recurrent GBM.

The elevated DSI raises the possibility that the extensive cellular plasticity and microenvironmental remodelling characteristic of high-grade glioma are accompanied by enhanced representation of transcriptional programmes resembling those observed during fetal and embryonic development. Altered interactions between malignant and non-malignant compartments, changes in myeloid-cell composition and activation states, vascular remodelling, hypoxia-associated responses and treatment-associated tissue adaptation may contribute to this pattern. These processes can converge on programmes involved in cellular plasticity, immune regulation, ECM organization and tissue remodelling, although their individual contributions cannot be established from the aggregate index.

The increase from pGBM to rGBM represents a further elevation against an already substantially enriched primary GBM background. However, because these cohorts represent different patient populations, the difference should not be interpreted as direct evidence of progressive developmental reprogramming within individual tumours or as proof of treatment-induced fetalization. The principal observation is the pronounced enrichment in both GBM cohorts relative to pLGG.

An important question is whether developmental-associated enrichment is distributed uniformly across the GBM microenvironment or preferentially represented within particular cellular lineages. This distinction is relevant because developmental-associated programmes may have different biological implications depending on the expressing population. In particular, their representation within glioblastoma-associated myeloid lineages warrants investigation, given the central role of these cells in tumour–microenvironment interactions. Determining whether such programmes extend to cell-surface molecules may also reveal candidate features accessible for therapeutic intervention.

### 4.2. Fetal-Associated Myeloid Programmes and Immune Microenvironmental Remodelling

Myeloid and macrophage-associated signatures constituted a prominent component of the developmental-associated enrichment landscape. Glioblastoma-associated macrophages (GAMs), together with resident microglia, participate in inflammatory signalling, phagocytosis, ECM remodelling and interactions with malignant and non-malignant cellular populations^13^. In our analysis, primitive macrophage, yolk-sac-associated and lipid-sensing phagocyte signatures contributed substantially to the observed myeloid enrichment. The corresponding Cumulative Statistical Enrichment Scores (CSES) were 98.0 in pLGG, 7.7 in rLGG, 565.9 in pGBM and 842.3 in rGBM. These values demonstrate a markedly greater aggregate representation of the selected myeloid-associated enrichment signatures in GBM, with the highest score in recurrent disease.

Functional annotation indicated greater cumulative representation of programmes associated with immune regulation and tissue remodelling than of pro-inflammatory or cytotoxic signatures in GBM. This pattern is consistent with the possibility that the GBM-associated myeloid landscape encompasses programmes involved in regulating immune responses, processing cellular debris and modifying the surrounding tissue environment. Such processes may contribute to a tumour-permissive microenvironment through altered immune-cell activity, myeloid-cell trafficking and changes in the local extracellular environment^13^. However, these enrichment patterns do not establish a uniformly immunosuppressive myeloid phenotype. GAMs and microglia are heterogeneous, context-dependent populations that cannot be adequately represented by a single polarization category.

The representation of yolk-sac-associated signatures requires particular care. Although resident microglia originate from embryonic yolk-sac progenitors, fetal-associated gene expression in adult tumour-associated microglia does not establish lineage conversion or developmental reversal. Shared transcriptional features may instead reflect conserved phagocytic, metabolic, immune-regulatory or tissue-repair programmes re-engaged in response to tumour-associated signals. Such features may also be shared with recruited monocyte-derived macrophages^13,18,22^.

Integration of the UCSC multiomic GBM atlas and spatial transcriptomic information provided anatomical context for examining candidate expression, including potential representation within perinecrotic and invasive tumour regions. Nevertheless, Visium spots can contain multiple cellular populations and cannot independently establish expressing-cell identity, direct cellular interactions or functional T-cell exclusion. Thus, spatial integration provides complementary evidence for potential microenvironmental relevance, while cell-specific protein and functional validation remain necessary^40^.

Collectively, these observations identify myeloid-associated developmental programmes as an important dimension of GBM microenvironmental heterogeneity and provide a rationale for investigating their cell-surface components.

### 4.3. Biological Significance and Translational Opportunities of Prioritized Surfaceome Targets

To translate the developmental-associated enrichment findings into candidate therapeutic opportunities, we integrated tumour differential expression, fetal immune-signature frequency and pharmacological tractability into a three-pillar computational prioritization framework. This strategy identified 132 surface-associated candidate molecules. Emphasis on surface-localized candidates is relevant to microenvironment-directed therapy because extracellularly accessible molecules may permit selective modulation without necessarily requiring depletion of entire macrophage populations. This is important given the physiological functions of resident adult microglia and the potential consequences of broad myeloid-cell depletion.

The ten highest-ranked candidates were VSIG4, CD163, ADORA3, CD74, MS4A6A, FCGR3A, CXCR4, CYBB, MS4A7 and FPR1. VSIG4 ranked first (score 161.0), followed by CD163 (rank 2; score 160.8), ADORA3 (rank 3; score 159.9) and CD74 (rank 4; score 159.4). Although CD74 achieved a higher composite score than CXCR4, CXCR4 (rank 7; score 157.0) was additionally selected for structural druggability investigation to broaden the functional representation of the candidate network alongside VSIG4, CD163 and ADORA3. Thus, computational ranking and subsequent structural investigation served complementary rather than identical purposes.

**A central translational implication is that developmental-associated target prioritisation and therapeutic direction are distinct considerations.** Identification of a candidate within a fetal-associated programme does not automatically indicate that it should be inhibited. The developmental reference analysis identifies molecular programmes represented in disease-associated states; functional and pharmacological investigations must establish whether their modulation should involve inhibition, activation or other forms of reprogramming. This distinction is particularly important for molecules involved in immune effector functions, where indiscriminate inhibition could compromise antitumour activity.

VSIG4 and CD163 represent distinct aspects of the tumour-associated myeloid landscape. VSIG4, a macrophage-associated negative regulator of T-cell activation, provides a candidate link between developmental-associated myeloid signatures and immune regulation^48,50^. Inhibition of VSIG4-mediated immunoregulatory signalling therefore represents a hypothesis to test, particularly regarding the restoration of local T-cell activity^49,50,52^. CD163, by contrast, is associated with macrophage populations involved in haemoglobin scavenging and related clearance processes^65,67^. Its prioritisation is consistent with the representation of macrophage-associated scavenging and tissue-remodelling programmes. Its therapeutic relevance will depend on whether it marks or functionally contributes to a disease-associated macrophage state and whether selective targeting can avoid disrupting essential peripheral scavenging functions^66,67^.

**ADORA3 illustrates why a developmentally enriched target should not automatically be considered an inhibition target.** The prioritisation of the adenosine A3 receptor introduces a purinergic-signalling dimension to the candidate surfaceome. Its representation within developmental-associated signatures, together with comparatively low peripheral expression in the GTEx baseline analysis, suggests that ADORA3-associated programmes may offer opportunities for preferential modulation of disease-associated signalling.

The direction of ADORA3 modulation cannot be inferred from its enrichment or ranking. Preclinical studies in selected malignancies, particularly hepatocellular carcinoma, have reported antitumour effects following activation by selective agonists such as namodenoson^70,73^. Reported effects include suppression of tumour-cell survival pathways, such as PI3K/Akt, NF-κB, and Wnt/β-catenin signalling, and promotion of apoptosis^70,73^. These observations demonstrate that ADORA3 activation can exert antitumour effects in particular tumour contexts, and should be tested in GBM. The receptor-expressing cell type, local adenosine concentrations, hypoxia, and downstream signalling networks may influence the outcome^68,74^. In our structural investigation, namodenoson was used to model receptor–compound interaction. The predicted docking pose provides a structural hypothesis but does not demonstrate receptor activation, inhibition or therapeutic efficacy. **ADORA3 should therefore be considered a bidirectionally modulatable candidate, not an inherently inhibitory target.** Both agonistic and antagonistic approaches warrant investigation in GBM-relevant models.

CXCR4 represents a complementary candidate associated with chemokine-mediated cellular recruitment and microenvironmental organization. The CXCL12–CXCR4 axis participates in cellular trafficking and recruitment of myeloid populations in tumour-associated environments^84,90^. CXCR4 signalling may also intersect with vascular and tumour-cell migration pathways^85,90,91^. Structural modelling involving plerixafor provides a basis for examining potential receptor–compound compatibility but does not establish functional inhibition of CXCR4 signalling or recruitment.

CD74 participates in MHC class II-associated antigen processing and presentation and can also act as a receptor for macrophage migration inhibitory factor (MIF) in certain cellular contexts^75^. Its functional contribution may therefore involve both immune surveillance and tumour-associated signalling, depending on the cell type expressing it and the signalling environment^75^. MS4A6A and MS4A7 are myeloid-associated membrane proteins whose prioritisation identifies potentially informative components of macrophage and microglial states^79,80,94^. However, their specific contributions to GBM progression remain insufficiently defined to justify an activation- or inhibition-based therapeutic direction.

**FCGR3A and FPR1 are particularly interesting because they raise the possibility of enhancing, rather than suppressing, selected antitumour immune functions.** FCGR3A encodes the activating Fcγ receptor CD16a, expressed by NK cells and subsets of myeloid cells^82,83^. Engagement of CD16a by the Fc region of antibodies bound to tumour antigens can trigger antibody-dependent cellular cytotoxicity (ADCC), particularly through NK-cell effector mechanisms^82,83^. Fc-receptor engagement can also contribute to antibody-dependent cellular phagocytosis by macrophages, although this involves multiple Fcγ receptors and cannot be attributed exclusively to FCGR3A^82,83^. Thus, FCGR3A may provide an opportunity to couple tumour-antigen recognition to immune-mediated tumour clearance. The relevant therapeutic objective would be to enhance beneficial effector-cell function rather than indiscriminately activate all FCGR3A-expressing GAMs.

FPR1 provides another potential connection to antitumour immune surveillance. In experimental cancer models, interaction between annexin A1 (ANXA1) released by dying tumour cells and FPR1 expressed by dendritic cells facilitates their positioning near dying cancer cells, supporting tumour-antigen uptake and subsequent T-cell-mediated antitumour responses^96,97^. FPR1 deficiency has been associated with impaired chemotherapy-induced antitumour immunity in experimental models^96^. These findings suggest that preserving or selectively enhancing the ANXA1–FPR1 axis may support immunogenic tumour recognition under appropriate conditions. Nevertheless, FPR1 has multiple endogenous ligands and context-dependent inflammatory functions^95–97^. Its activation cannot be assumed to be universally antitumourigenic, and its contribution in GBM, including the identity of relevant FPR1-expressing populations and availability of appropriate ligands, remains to be established^95,97^.

CYBB, which encodes gp91^phox, the catalytic membrane component of the NOX2 complex, represents a candidate associated with phagocyte oxidative activity^92,93^. NOX2-derived reactive oxygen species participate in phagocyte functions, including oxidative responses and intracellular processing of engulfed material^93^. These activities may contribute to cellular clearance and innate immune responses. However, excessive or sustained NOX2-derived reactive oxygen species can impair neighbouring NK- and T-cell functions and promote oxidative stress in the tumour microenvironment^92,93^. CYBB should therefore not be regarded as an uncomplicated activation target. Its contribution will depend on the magnitude, duration and cellular localization of oxidative activity, making cell-specific evaluation essential.

Collectively, the candidates encompass immune regulation, scavenging, antigen processing, Fc-receptor-mediated effector activity, chemokine-dependent trafficking, purinergic signalling and phagocyte oxidative responses. **The prioritised surfaceome is therefore a functionally diverse repertoire, not a uniformly tumour-supportive pathway.** Some candidates may be more appropriately investigated through blockade, others through activation or preservation of beneficial effector functions, while several require functional characterization before a therapeutic direction can be assigned. These candidates represent hypotheses for further investigation rather than validated therapeutic vulnerabilities.

### 4.4. Study Limitations, Alternative Biological Explanations and Future Directions

Several analytical and biological limitations should be considered. First, the TCGA primary and recurrent cohorts represent cross-sectional patient groups rather than matched longitudinal samples^19^. Consequently, differences between primary and recurrent disease cannot establish temporal evolution of developmental-associated programmes within individual tumours. Longitudinally matched samples will be required to determine whether these signatures are induced, selected, maintained or lost during progression and treatment.

Second, bulk transcriptomic analysis cannot distinguish cellular abundance from cell-state changes. Increased enrichment may reflect changes in cellular composition, transcriptional adaptation within existing populations or both. This limitation is particularly relevant to fetal-associated myeloid signatures. The small recurrent cohorts (rLGG, n = 14; rGBM, n = 13) also introduce substantial statistical power disparities relative to primary cohorts. Exact preprocessing parameters used for the original UCSC Xena expression data could not be fully recovered, although the downstream scoring framework was reconstructed. These factors warrant caution when interpreting cohort-level differences^25^.

Third, DSI aggregates nominal Metascape enrichment p-values and normalizes them against pLGG. Enrichment terms may share constituent genes and are therefore not statistically independent. The index should consequently be regarded as a descriptive comparative metric rather than a direct biological effect size, cellular abundance estimate or independent measure of developmental regression. Its principal utility is to summarize relative enrichment patterns across the investigated cohorts.

Fourth, elevated enrichment in recurrent GBM cannot be interpreted as proof of treatment-induced reprogramming. The cross-sectional design cannot distinguish active treatment-induced changes from preferential persistence of pre-existing cellular populations or programmes. Longitudinal profiling and experimental treatment models will be required to resolve these possibilities.

Fifth, computational target prioritisation and structural modelling remain experimentally unvalidated. High pharmacological tractability scores reflect available curated information and do not establish therapeutic efficacy in GBM. Predicted docking interactions cannot substitute for biochemical binding measurements, receptor-engagement assays or functional perturbation experiments.

An additional limitation concerns the use of developmental enrichment as a predictor of therapeutic selectivity. Comparison with adult physiological expression resources provides an initial assessment of potential peripheral expression, but cannot establish a functional therapeutic window. Protein abundance, cell-surface localization, receptor activity, cellular distribution and accessibility require direct examination. A target enriched in fetal-associated programmes may still have important physiological functions in selected adult tissues or immune populations. **The possibility of preferentially modulating disease-associated programmes while preserving normal homeostasis remains a testable proposition, not an established outcome.**

Ultimately, clinically representative models and longitudinally characterized patient cohorts will be necessary to establish whether the identified developmental-associated surfaceome features can be translated into selective therapeutic strategies^13^.

## 5. CONCLUSION

This study identifies fetal- and embryonic-associated transcriptional programmes as a prominent feature of GBM microenvironmental heterogeneity, with particularly strong representation of myeloid-associated signatures. Integration of developmental reference signatures, tumour differential expression and pharmacological tractability identified 132 candidate surface-associated molecules, including ten high-priority targets for further investigation. **Importantly, these candidates represent functionally diverse therapeutic opportunities that may require inhibition, activation or context-dependent modulation rather than a uniform blockade-based approach.** The findings establish an integrative framework connecting oncofetal transcriptional features with candidate myeloid surfaceome vulnerabilities. Although their cellular specificity, functional contributions and therapeutic direction require experimental validation, this framework provides a basis for developing more selective, myeloid-informed strategies for GBM precision therapeutics.

## ABBREVIATIONS

A₃AR: Adenosine A₃ receptor
ABCA1: ATP-binding cassette subfamily A member 1
ABCA13: ATP-binding cassette subfamily A member 13
ADAM9: ADAM metallopeptidase domain 9
ADAM17: ADAM metallopeptidase domain 17
ADC: Antibody–drug conjugate
ADCC: Antibody-dependent cellular cytotoxicity
ADCP: Antibody-dependent cellular phagocytosis
ADGRE5: Adhesion G protein-coupled receptor E5
ADM: Adrenomedullin
ADORA3: Adenosine A₃ receptor
AF: Anatomical feature
AKT: Protein kinase B
ALOX5AP: Arachidonate 5-lipoxygenase-activating protein
ANO7: Anoctamin 7
ANXA1: Annexin A1
APOE: Apolipoprotein E
ATP6V0E1: ATPase H⁺ transporting V0 subunit e1
AveExpr: Average expression
AXL: AXL receptor tyrosine kinase
B4GALT1: Beta-1,4-galactosyltransferase 1
BBB: Blood–brain barrier
BMDMs: Bone marrow-derived macrophages
BOC: Brother of CDO, cell adhesion associated
BTN3A2: Butyrophilin subfamily 3 member A2
C1orf162: Chromosome 1 open reading frame 162
C1q: Complement component 1q
C1QB: Complement C1q B chain
C3AR1: Complement C3a receptor 1
C3b: Complement component 3b
C5AR1: Complement C5a receptor 1
CA9: Carbonic anhydrase 9
CADM1: Cell adhesion molecule 1
cAMP: Cyclic adenosine monophosphate
CAR-T: Chimeric antigen receptor T cell
CCL2: C-C motif chemokine ligand 2
CCL5: C-C motif chemokine ligand 5
CCR1: C-C motif chemokine receptor 1
CD: Cluster of differentiation
CD1D: CD1d molecule
CD4: CD4 molecule
CD8: Cluster of differentiation 8
CD14: CD14 molecule
CD16a: Cluster of differentiation 16a (Fc gamma receptor IIIa)
CD31: Platelet endothelial cell adhesion molecule 1
CD39: Ectonucleoside triphosphate diphosphohydrolase 1
CD44: CD44 molecule
CD53: CD53 molecule
CD58: CD58 molecule
CD63: CD63 molecule
CD68: CD68 molecule
CD73: Ecto-5′-nucleotidase
CD74: CD74 molecule (MHC class II invariant chain)
CD99: CD99 molecule
CD163: CD163 molecule (haemoglobin–haptoglobin scavenger receptor)
CD206: Mannose receptor C-type 1
CD207: CD207 molecule (langerin)
CD300A: CD300a molecule
CDR: Complementarity-determining region
CDR3: Complementarity-determining region 3
C/EBPβ: CCAAT/enhancer-binding protein beta
CHARMM: Chemistry at HARvard Macromolecular Mechanics
CHIPS: Chemotaxis inhibitory protein of Staphylococcus aureus
CK2: Casein kinase 2
CLEC2D: C-type lectin domain family 2 member D
CLEC4F: C-type lectin domain family 4 member F
CLEC5A: C-type lectin domain family 5 member A
CMKLR1: Chemerin chemokine-like receptor 1
CMTM6: CKLF-like MARVEL transmembrane domain-containing 6
CNS: Central nervous system
CREB: cAMP response element-binding protein
CRIg: Complement receptor of the immunoglobulin superfamily
Cryo-EM: Cryogenic electron microscopy
CSES: Cumulative Statistical Enrichment Score
CSF1: Colony-stimulating factor 1
CSF1R: Colony-stimulating factor 1 receptor
CSPA: Cell Surface Protein Atlas
CTLA-4: Cytotoxic T-lymphocyte-associated protein 4
CXCL12: C-X-C motif chemokine ligand 12
CXCL16: C-X-C motif chemokine ligand 16
CXCR4: C-X-C motif chemokine receptor 4
CYBA: Cytochrome b-245 alpha chain
CYBB: Cytochrome b-245 beta chain
DAMPs: Damage-associated molecular patterns
DAP12: DNAX-activating protein of 12 kDa
DC: Dendritic Cells
DEGs: Differentially expressed genes
DGIdb: Drug–Gene Interaction Database
DOI: Digital object identifier
DSI: Developmental Shift Index
ECM: Extracellular matrix
EGFR: Epidermal growth factor receptor
EMP3: Epithelial membrane protein 3
EMT: Epithelial–mesenchymal transition
ERK1/2: Extracellular signal-regulated kinases 1 and 2
ESPL1: Extra spindle pole bodies like 1, separase
Fab: Fragment antigen-binding
FADS3: Fatty acid desaturase 3
Fc: Fragment crystallizable
Fcγ: Fc gamma
FCER1G: Fc epsilon receptor Ig (immunoglobulin) gamma chain
FCGR1A: Fc gamma receptor Ia
FCGR2A: Fc gamma receptor IIa
FCGR3A: Fc gamma receptor IIIa
FCGRT: Fc gamma receptor and transporter
FCMR: Fc receptor for IgM
FDA: Food and Drug Administration
FFT: Fast Fourier transform
FLVCR2: Feline leukaemia virus subgroup C cellular receptor family member 2
FOLR2: Folate receptor beta
FOSL2: FOS-like 2, AP-1 transcription factor subunit
FPR1: Formyl peptide receptor 1
FPR3: Formyl peptide receptor 3
FXYD5: FXYD domain-containing ion transport regulator 5
GAL3ST4: Galactose-3-O-sulfotransferase 4
GAMs: Glioblastoma-associated myeloid cells (microglia and macrophages)
GBM: Glioblastoma
GBMLGG: Combined glioblastoma and low-grade glioma dataset
Gᵢ: Inhibitory G protein
GO: Gene Ontology
gp91ᵖʰᵒˣ: Glycoprotein 91, phagocyte oxidase
GPCRs: G protein-coupled receptors
GPNMB: Glycoprotein nonmetastatic melanoma protein B
GPR34: G protein-coupled receptor 34
GPR82: G protein-coupled receptor 82
GSCs: Glioma stem-like cells
GSK3β: Glycogen synthase kinase 3 beta
GTEx: Genotype-Tissue Expression
GYPC: Glycophorin C
Gαᵢ: Inhibitory G protein alpha subunit
Gβ: G protein beta subunit
Gγ: G protein gamma subunit
HAVCR2: Hepatitis A virus cellular receptor 2
Hb: Haemoglobin
HIF-1: Hypoxia-inducible factor 1
HIF-1α: Hypoxia-inducible factor 1 alpha
HLA: Human leukocyte antigen
HLA-A: Major histocompatibility complex, class I, A
HLA-B: Major histocompatibility complex, class I, B
HLA-C: Major histocompatibility complex, class I, C
HLA-DMA: Major histocompatibility complex, class II, DM alpha
HLA-DMB: Major histocompatibility complex, class II, DM beta
HLA-DOA: Major histocompatibility complex, class II, DO alpha
HLA-DPA1: Major histocompatibility complex, class II, DP alpha 1
HLA-DPB1: Major histocompatibility complex, class II, DP beta 1
HLA-DQA1: Major histocompatibility complex, class II, DQ alpha 1
HLA-DQA2: Major histocompatibility complex, class II, DQ alpha 2
HLA-DQB1: Major histocompatibility complex, class II, DQ beta 1
HLA-DRA: Major histocompatibility complex, class II, DR alpha
HLA-DRB1: Major histocompatibility complex, class II, DR beta 1
HLA-DRB5: Major histocompatibility complex, class II, DR beta 5
HMGCR: 3-Hydroxy-3-methylglutaryl-CoA reductase
HMOX1: Heme oxygenase 1
HMOX2: Heme oxygenase 2
Hp: Haptoglobin
Hp–Hb: Haptoglobin–haemoglobin complex
ICAM1: Intercellular adhesion molecule 1
iC3b: Inactivated complement component 3b
IDH: Isocitrate dehydrogenase
IDH-WT: Isocitrate dehydrogenase wild type
IFITM2: Interferon-induced transmembrane protein 2
IFITM3: Interferon-induced transmembrane protein 3
IgG: Immunoglobulin G
IL-6: Interleukin-6
IL-8: Interleukin-8
IL-10: Interleukin-10
IL13RA1: Interleukin-13 receptor subunit alpha 1
IQGAP2: IQ motif-containing GTPase-activating protein 2
ITGB2: Integrin subunit beta 2
JAG1: Jagged canonical Notch ligand 1
JAK2: Janus kinase 2
KIAA0040: KIAA0040 protein
LAG-3: Lymphocyte activation gene 3
LAIR1: Leukocyte-associated immunoglobulin-like receptor 1
LAPTM5: Lysosomal protein transmembrane 5
LGG: Low-grade glioma
limma: Linear models for microarray data
log₂FC: Logarithmic fold change
log₂FC: Log₂ fold change
LRP12: Low-density lipoprotein receptor-related protein 12
LRRC4C: Leucine-rich repeat-containing 4C
LRRC25: Leucine-rich repeat-containing 25
M1: Classically activated macrophage phenotype
M2: Alternatively activated macrophage phenotype
mAbs: Monoclonal antibodies
MAPK: Mitogen-activated protein kinase
MCAM: Melanoma cell adhesion molecule
MCOLN2: Mucolipin transient receptor potential cation channel 2
MCUB: Mitochondrial calcium uniporter dominant-negative beta subunit
MELK: Maternal embryonic leucine zipper kinase
MERTK: MER proto-oncogene, tyrosine kinase
Mg-TAMs: Microglia-derived tumour-associated macrophages
MHC: Major histocompatibility complex
MIF: Macrophage migration inhibitory factor
M-MDSCs: Monocytic myeloid-derived suppressor cells
MMP-9: Matrix metalloproteinase 9
Mo-TAMs: Monocyte-derived tumour-associated macrophages
MRC2: Mannose receptor C-type 2
MRP1: Multidrug resistance-associated protein 1
MS4A4A: Membrane-spanning 4-domains subfamily A member 4A
MS4A6A: Membrane-spanning 4-domains subfamily A member 6A
MS4A7: Membrane-spanning 4-domains subfamily A member 7
MS4A7-s: Exon-3-skipped short isoform of MS4A7
MSR1: Macrophage scavenger receptor 1
NADPH: Reduced nicotinamide adenine dinucleotide phosphate
NETO2: Neuropilin and tolloid-like 2
NF-κB: Nuclear factor kappa B
NK: Natural killer
NKT: Natural killer T
NOX2: NADPH oxidase 2
NRF2: Nuclear factor erythroid 2-related factor 2
NRM: Nurim
NRXN2: Neurexin 2
OPC: Oligodendrocyte precursor cell
P2RY12: Purinergic receptor P2Y12
p22ᵖʰᵒˣ: Protein 22, phagocyte oxidase
p-CREB: Phosphorylated cAMP response element-binding protein
pcw: Post-conception weeks
PD-1: Programmed cell death protein 1
PD-L1: Programmed death-ligand 1
PDB: Protein Data Bank
PDCD1LG2: Programmed cell death 1 ligand 2
PDPN: Podoplanin
PFC: Prefrontal cortex
pGBM: Primary glioblastoma
PGAMs: Peritumoural glioma-associated microglia
PGE₂: Prostaglandin E₂
PI3K: Phosphoinositide 3-kinase
PILRA: Paired immunoglobulin-like type 2 receptor alpha
PKA: Protein kinase A
PKD1: Polycystin 1, transient receptor potential channel-interacting
PLAAT4: Phospholipase A and acyltransferase 4
PLAUR: Plasminogen activator, urokinase receptor
pLGG: Primary low-grade glioma
PLVAP: Plasmalemma vesicle-associated protein
PMT: Proneural-to-mesenchymal transition
PPD: Protein–protein docking
PTN: Pleiotrophin
PTPRZ1: Protein tyrosine phosphatase receptor type Z1
RCN3: Reticulocalbin 3
RDH10: Retinol dehydrogenase 10
REEP4: Receptor accessory protein 4
rGBM: Recurrent glioblastoma
RIC3: RIC3 acetylcholine receptor chaperone
rLGG: Recurrent low-grade glioma
RNA: Ribonucleic acid
RNA-seq: RNA sequencing
ROS: Reactive oxygen species
RPS15A: Ribosomal protein S15a
RRM2: Ribonucleotide reductase regulatory subunit M2
RT: Radiotherapy
S100A10: S100 calcium-binding protein A10
scFv16: Single-chain variable fragment 16
SDF-1: Stromal cell-derived factor 1
SDK2: Sidekick cell adhesion molecule 2
SELL: Selectin L
SERP2: Stress-associated endoplasmic reticulum protein family member 2
SIGLEC7: Sialic acid-binding Ig-like lectin 7
SIGLEC9: Sialic acid-binding Ig-like lectin 9
SLC7A7: Solute carrier family 7 member 7
SLC11A1: Solute carrier family 11 member 1
SLC37A2: Solute carrier family 37 member 2
SLC40A1: Solute carrier family 40 member 1
SOD2: Superoxide dismutase 2
SORL1: Sortilin-related receptor 1
SPI1: Spi-1 proto-oncogene
ST14: ST14 transmembrane serine protease matriptase
STAB1: Stabilin 1
STAT3: Signal transducer and activator of transcription 3
STK17B: Serine/threonine kinase 17b
SynNotch-CAR: Synthetic Notch receptor-regulated chimeric antigen receptor
TAMs: Tumour-associated macrophages
TCGA: The Cancer Genome Atlas
TGF-β: Transforming growth factor beta
TGFBR1: Transforming growth factor beta receptor 1
THPA: The Human Protein Atlas
TIM-3: T-cell immunoglobulin and mucin domain-containing protein 3
TME: Tumour microenvironment
TMEM106C: Transmembrane protein 106C
TMEM119: Transmembrane protein 119
TMEM132A: Transmembrane protein 132A
TMEM150B: Transmembrane protein 150B
TMEM176B: Transmembrane protein 176B
TMZ: Temozolomide
TNFRSF1A: Tumour necrosis factor receptor superfamily member 1A
TNFSF13B: Tumour necrosis factor superfamily member 13B
TPM: Transcripts per million
TREM1: Triggering receptor expressed on myeloid cells 1
TREM2: Triggering receptor expressed on myeloid cells 2
TSPAN1: Tetraspanin 1
TYROBP: TYRO protein tyrosine kinase-binding protein
UCP2: Uncoupling protein 2
UCSC: University of California, Santa Cruz
UFF: Universal Force Field
UMAP: Uniform manifold approximation and projection
UNC93B1: UNC93 homolog B1, TLR signalling regulator
VAMP8: Vesicle-associated membrane protein 8
VCAM1: Vascular cell adhesion molecule 1
VEGF: Vascular endothelial growth factor
vMIP-II: Viral macrophage inflammatory protein II
voom: variance modelling at the observational level
VSIG4: V-set and immunoglobulin domain-containing 4
WHO: World Health Organization
WHO CNS5: Fifth edition of the WHO Classification of Tumours of the Central Nervous System
XBP1: X-box-binding protein 1
ΔG: Gibbs free energy change.

## Supporting Information

Additional supporting information can be found online in the Supporting Information section at the end of the article. The supplementary package includes the following files:

- **Supplementary Material S1:** TCGA LGG Clinical Data (.xlsx)
- **Supplementary Material S2:** TCGA GBM Clinical Data (.xlsx)
- **Supplementary Material S3:** TCGA Complete DEGs (.xlsx)
- **Supplementary Material S4:** Combined Cell Type Enrichment (.xlsx)
- **Supplementary Material S5:** Immune Atlas (.xlsx)
- **Supplementary Material S6:** Master Annotation (.xlsx)
- **Supplementary Material S7:** Normalized DSI (.xlsx)
- **Supplementary Material S8:** Surfaceome Curation (.xlsx)
- **Supplementary Material S9:** Surfaceome Targets (.xlsx)
- **Supplementary Material S10:** Druggability Index (.xlsx)
- **Supplementary Material S11:** Repositioning Scores (.xlsx)
- **Supplementary Material S12:** Brainspan 132 Genes Trajectory (.csv)
- **Supplementary Material S13:** GTEx Median TPM (.csv)
- **Supplementary Material S14:** Single Cell Raw Data 132 Genes (.csv)
- **Supplementary Material S15:** Spatial Cell Raw Data 132 Genes (.csv)
- **Supplementary Material S16:** Single Cell and Spatial Transcriptomics data of all 132 targets (.pdf)

## Data and code availability

• **Data Availability:** The raw and normalized bulk RNA-sequencing data (TCGA-LGG and TCGA-GBM) utilized in this study are publicly available via the UCSC Xena platform (https://xenabrowser.net/). High-resolution spatial transcriptomics and single-cell RNA-sequencing (scRNA-seq) validation datasets are accessible via Zenodo (https://zenodo.org/records/16505469). Single-cell developmental reference frameworks were sourced from the Descartes Fetal Cell, Fan Embryonic Cortex, and Zhong Prefrontal Cortex atlases. Temporal expression trajectories were acquired from the Allen Brain Atlas (BrainSpan)( https://www.brainspan.org/ ). Normal physiological baseline transcriptomic data were retrieved from the GTEx Portal (https://www.gtexportal.org/ ). Crystal and Cryo-EM macromolecular structures used for in silico docking were obtained from the RCSB Protein Data Bank (PDB) (https://www.rcsb.org/) under accession codes 4RWS, 8X16, 9EZU, 9HEJ, and 1N8Z. All mathematically formalized datasets, including Developmental Shift Index (DSI) matrices, CSES scores, and the complete Fetal Surfaceome repositioning hierarchy, are provided in the **Supplementary Material (S5-S7, S10, S12-S14)**

## Acknowledgements

The authors acknowledge the public availability of genomic and transcriptomic data provided by The Cancer Genome Atlas (TCGA) consortium and the UC Santa Cruz (UCSC) Xena platform. Computations were supported by institutional resources.

S.S. is supported by a Junior Research Fellowship from the University Grants Commission (UGC), Government of India (Award Reference Number: 231620060478). The funders had no role in the study design, data collection and analysis, decision to publish, or preparation of the manuscript.

## Author contributions

S.S., R.M.: original conceptualization, manuscript draft, resource collection, writing, figure preparation. All authors have approved the final version of the manuscript.

## Ethical approval

Not required.

## Author Biographies

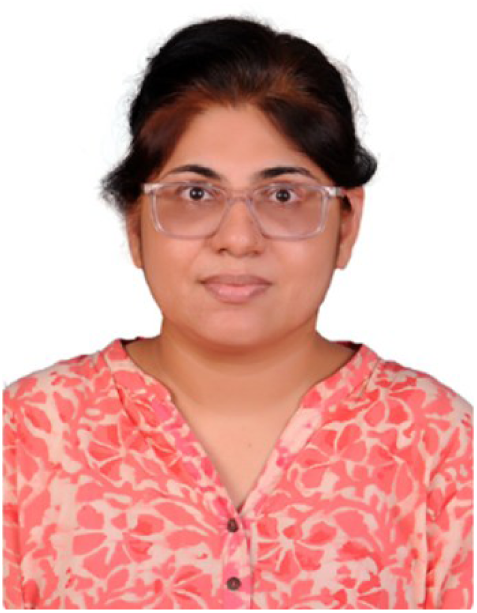

**Dr. Rashmi Mishra** is an accomplished group leader at the BRIC-Rajiv Gandhi Centre for Biotechnology (RGCB). She earned her Ph.D. from the National Brain Research Centre (NBRC) and completed postdoctoral fellowships at the Max Planck institute of Molecular Cell Biology and Genetics, Dresden, Germany. Her cutting-edge research focuses on cellular mechanobiology, deciphering how mechanical stress and microenvironmental changes drive glioblastoma recurrence, neurodegeneration, and cardiac hypertrophy. Backed by elite grants like the DBT-Ramalingaswami Fellowship, Dr. Mishra’s laboratory leverages multi-omics and plant-derived bioactives to discover affordable biomarkers and precise, non-toxic therapeutic treatments for chronic diseases.

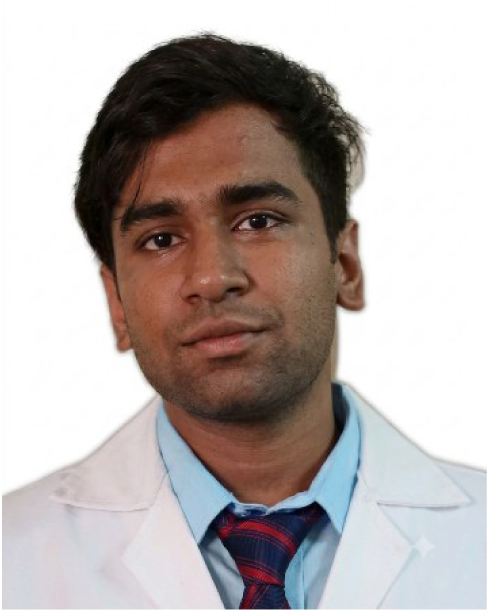

Siddhartha Singh is a doctoral researcher in computational biology at the Translational Mechanobiology Laboratory, BRIC-Rajiv Gandhi Centre for Biotechnology (RGCB), Thiruvananthapuram. Supported by a UGC Junior Research Fellowship, his interdisciplinary research focuses on the mechanobiological drivers of pathological tissue remodelling. Leveraging Multi-OMICs, spatial transcriptomics, and structural pharmacoinformatics, he investigates Cellular Reprogramming and neuro-immune crosstalk within the glioblastoma microenvironment. His work also explores galectin-mediated mechanotransduction and cardioprotective phytomedicines. Ultimately, he integrates systems biology approaches to decode cellular plasticity and discover precision therapeutic vulnerabilities across complex diseases.

## ToC Entry Draft

### Fetal-like Cell-Surface Signatures in Glioblastoma-Associated Myeloid Lineages Reveal Novel Candidate Targets for Precision Therapeutics

*Siddhartha Singh^a, b^ *and Rashmi Mishra^a,b^ \**

This study employs integrative multi-OMICs and spatial transcriptomics to decode oncofetal reprogramming within the glioblastoma microenvironment. By formulating a novel Developmental Shift Index, the analysis reveals a myeloid-driven structural regression to a fetal-like state. Pharmacoinformatics prioritizes VSIG4, CD163, ADORA3, CD74, MS4A6A, FCGR3A, CXCR4, CYBB, MS4A7 and FPR1 as actionable surface vulnerabilities for precision cellular reprogramming.

