## Supplemental Data 1 for "Fetal-like Cell-Surface Signatures in Glioblastoma-Associated Myeloid Lineages Reveal Novel Candidate Targets for Precision Therapeutics": S16_SingleCell_Spatial_132_Candidates.pdf

### Supplementary Material S16

#### Single-Cell and Spatial Transcriptomic Validation Across All 132 Prioritized Surfaceome Candidates

Contents:


Part 1. Single-Cell Reference Atlas (UCSC multiomic-gbm; n = 36,545 mapped cells)

- Pages 2–7: Single-cell UMAP expression maps for all 132 candidates (ranked by Composite Score)
- Pages 8–9: Within-gene z-score heatmap across 30 annotated cell populations

Part 2. Spatial 10x Visium Atlas (UCSC multiomic-gbm; n = 115,914 mapped spots)

- Pages 10–15: Spatial Visium tissue expression maps for all 132 candidates (ranked by Composite Score)


Normalization & Display Conventions:

- Expression Maps: Relative expression within each gene scaled to the 99th percentile of positive cells/spots (capped at 1.00; magma colormap). Cells/spots with zero detection are plotted in light gray.
- Heatmaps: Mean expression per population/niche standardized as within-gene z-scores (clipped ±2.5).
- Candidate Ordering: Descending Composite Therapeutic Repositioning Score (Supplementary Material S14).

### Part 1: Single-Cell UMAP Expression — Candidates 1–24 of 132

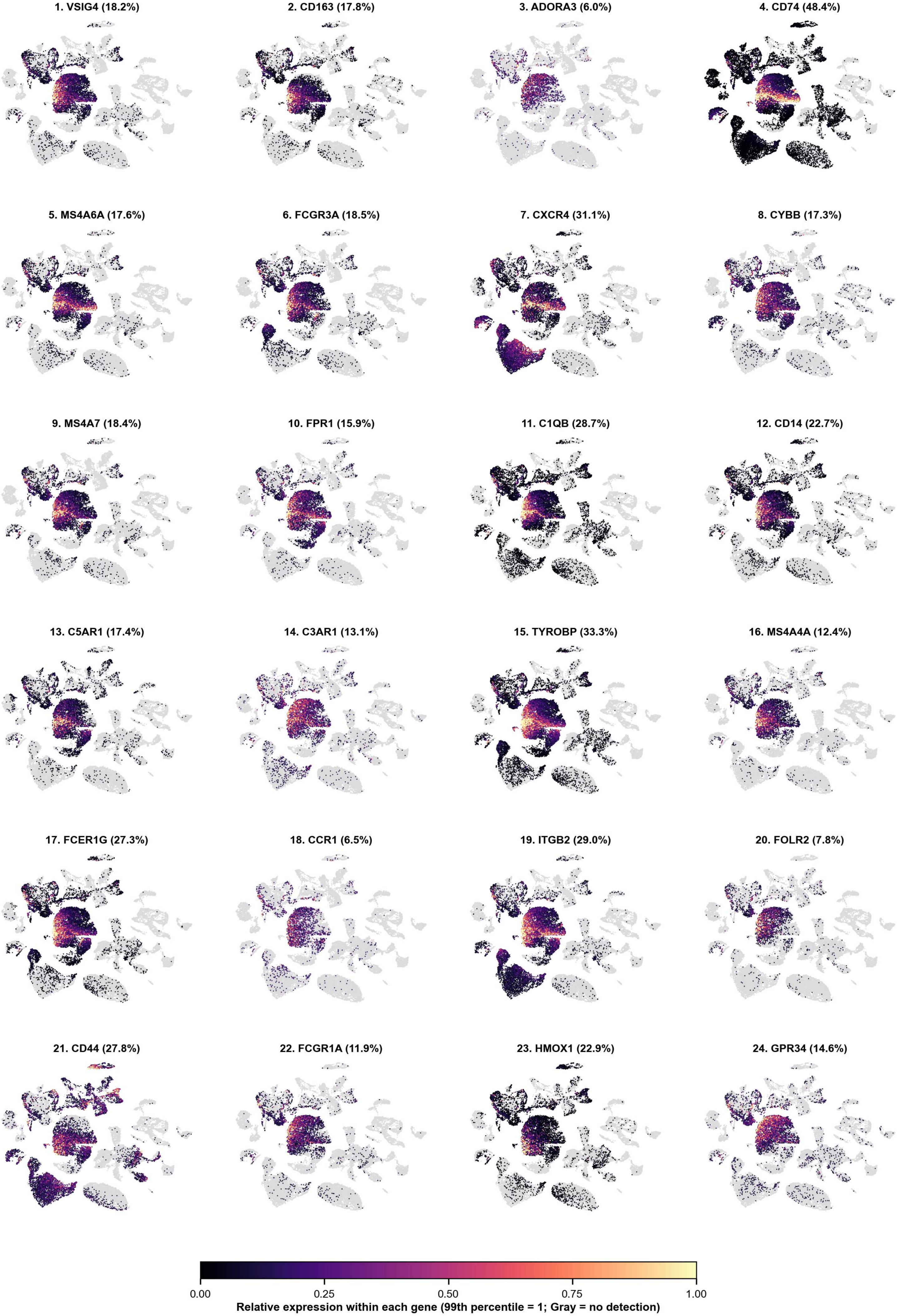

### Part 1: Single-Cell UMAP Expression — Candidates 25–48 of 132

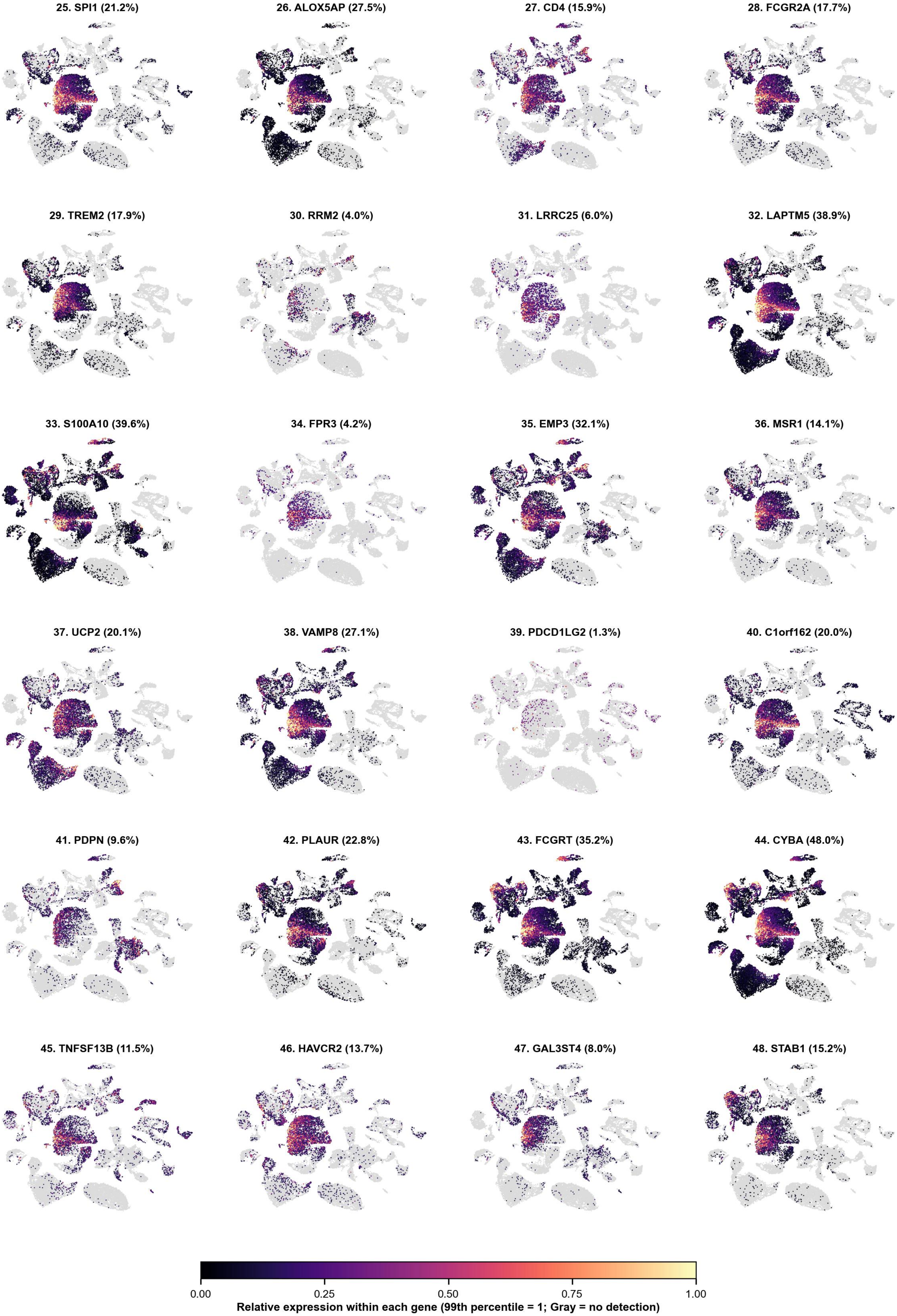

### Part 1: Single-Cell UMAP Expression — Candidates 49–72 of 132

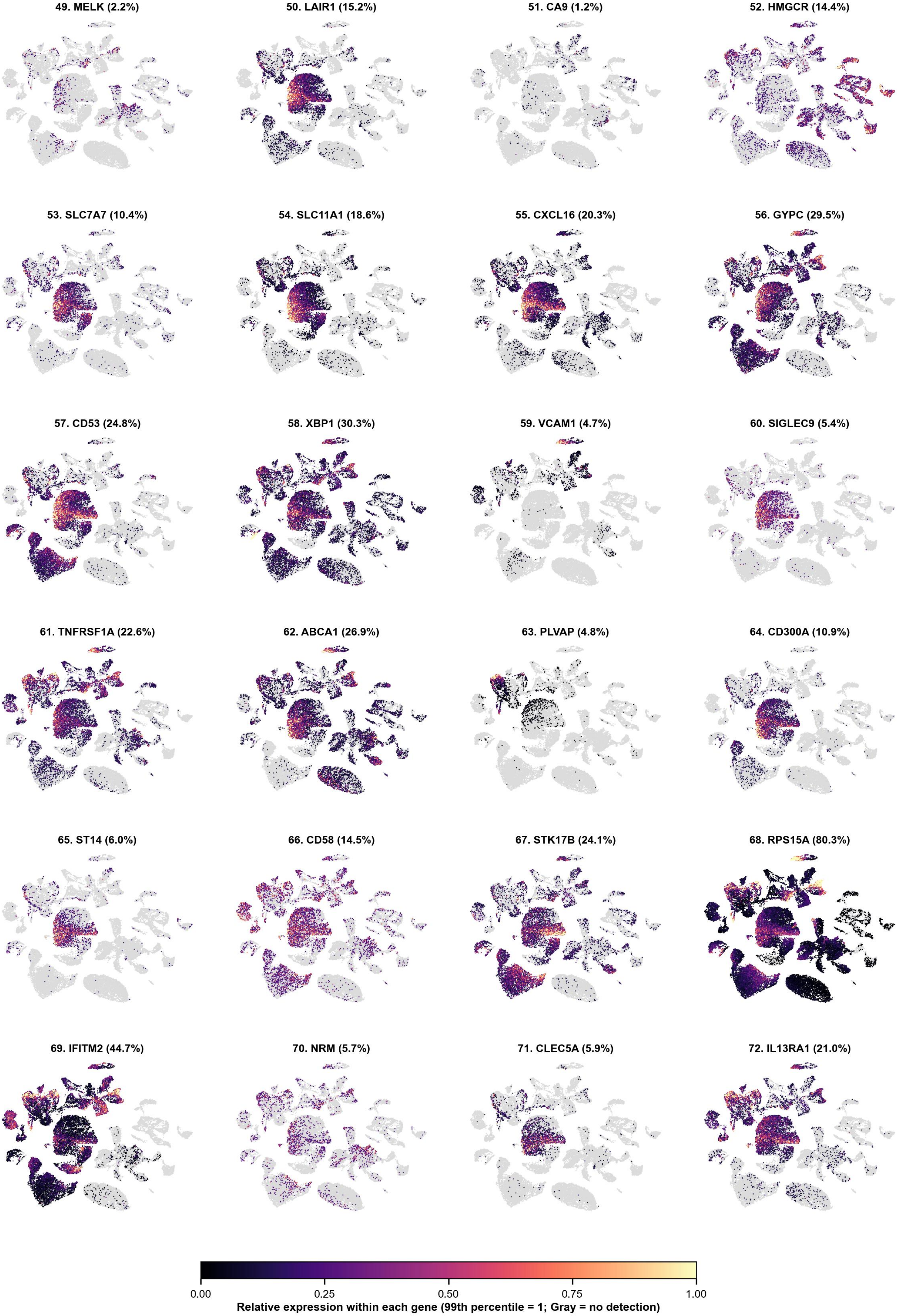

### Part 1: Single-Cell UMAP Expression — Candidates 73–96 of 132

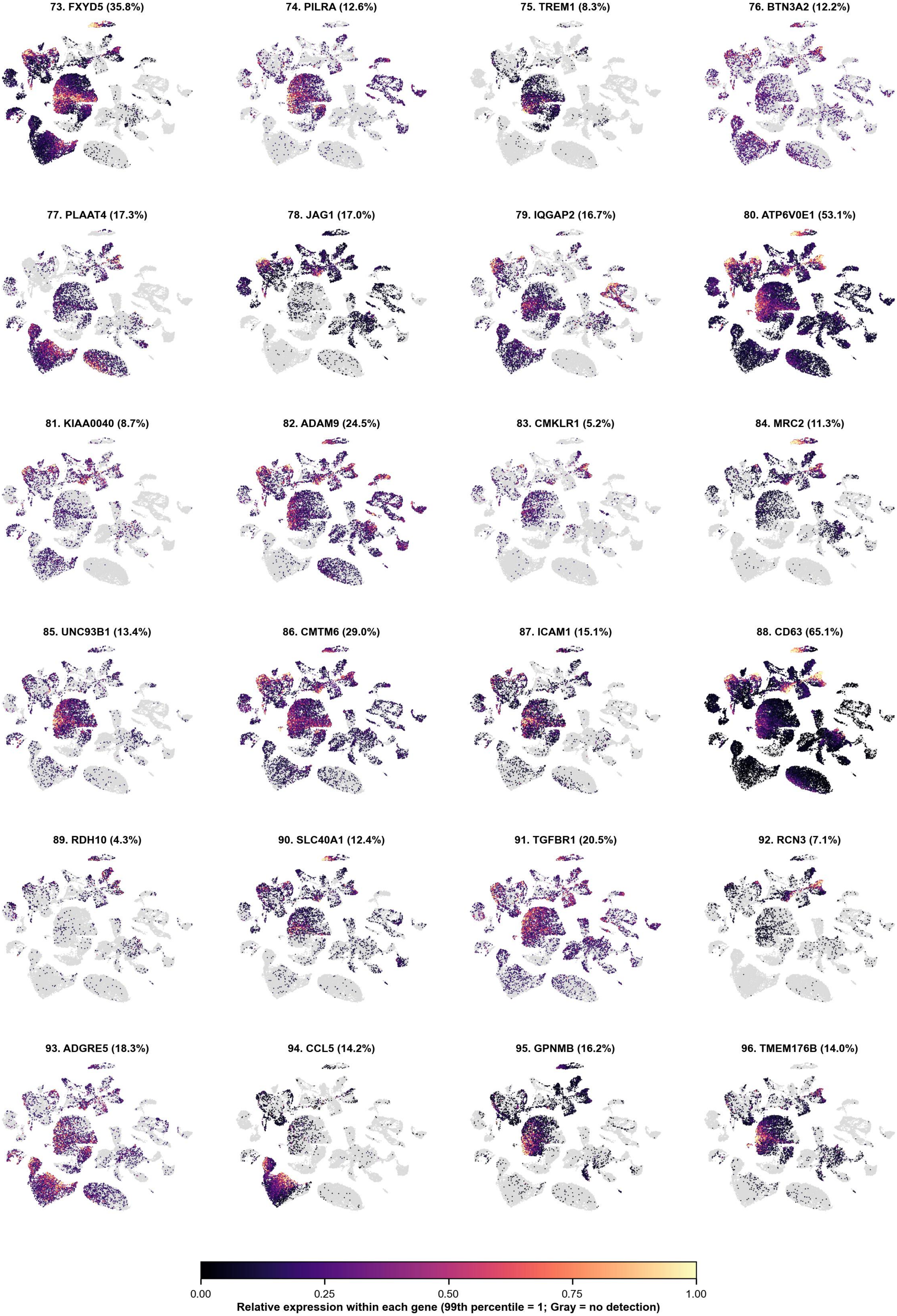

### Part 1: Single-Cell UMAP Expression — Candidates 97–120 of 132

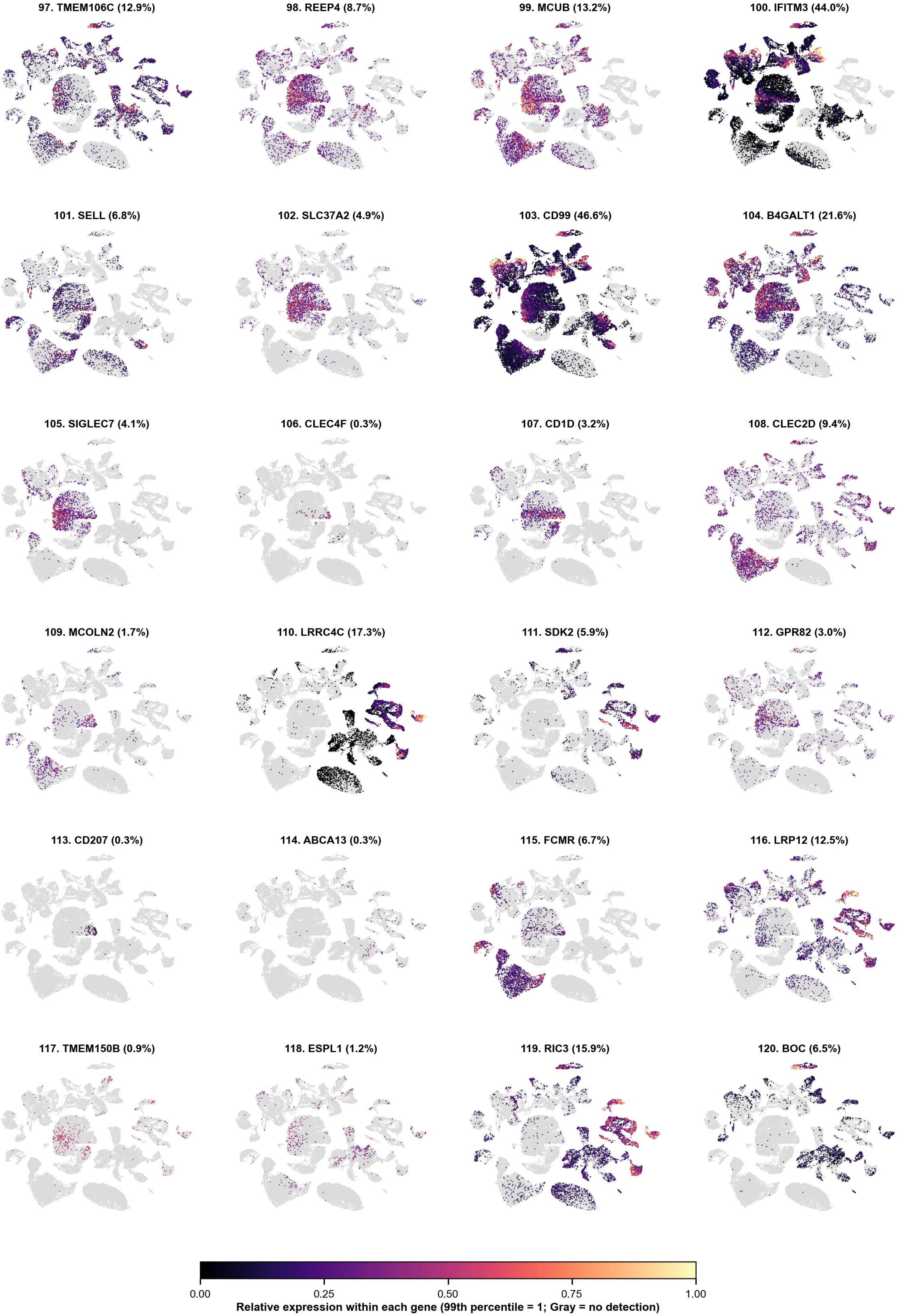

### Part 1: Single-Cell UMAP Expression — Candidates 121–132 of 132

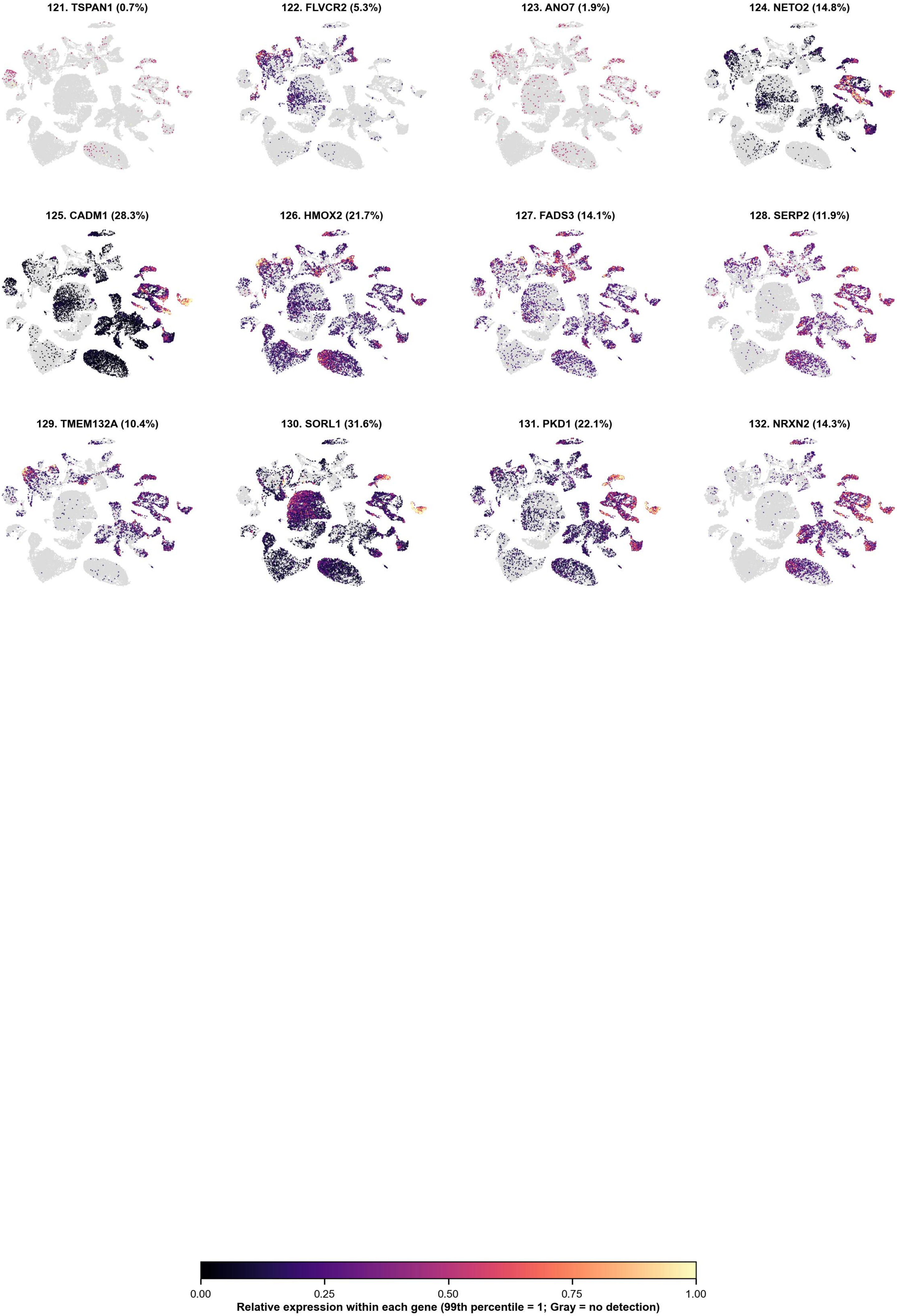

### Part 1: Single-Cell Population Expression — Candidates 1–66 of 132

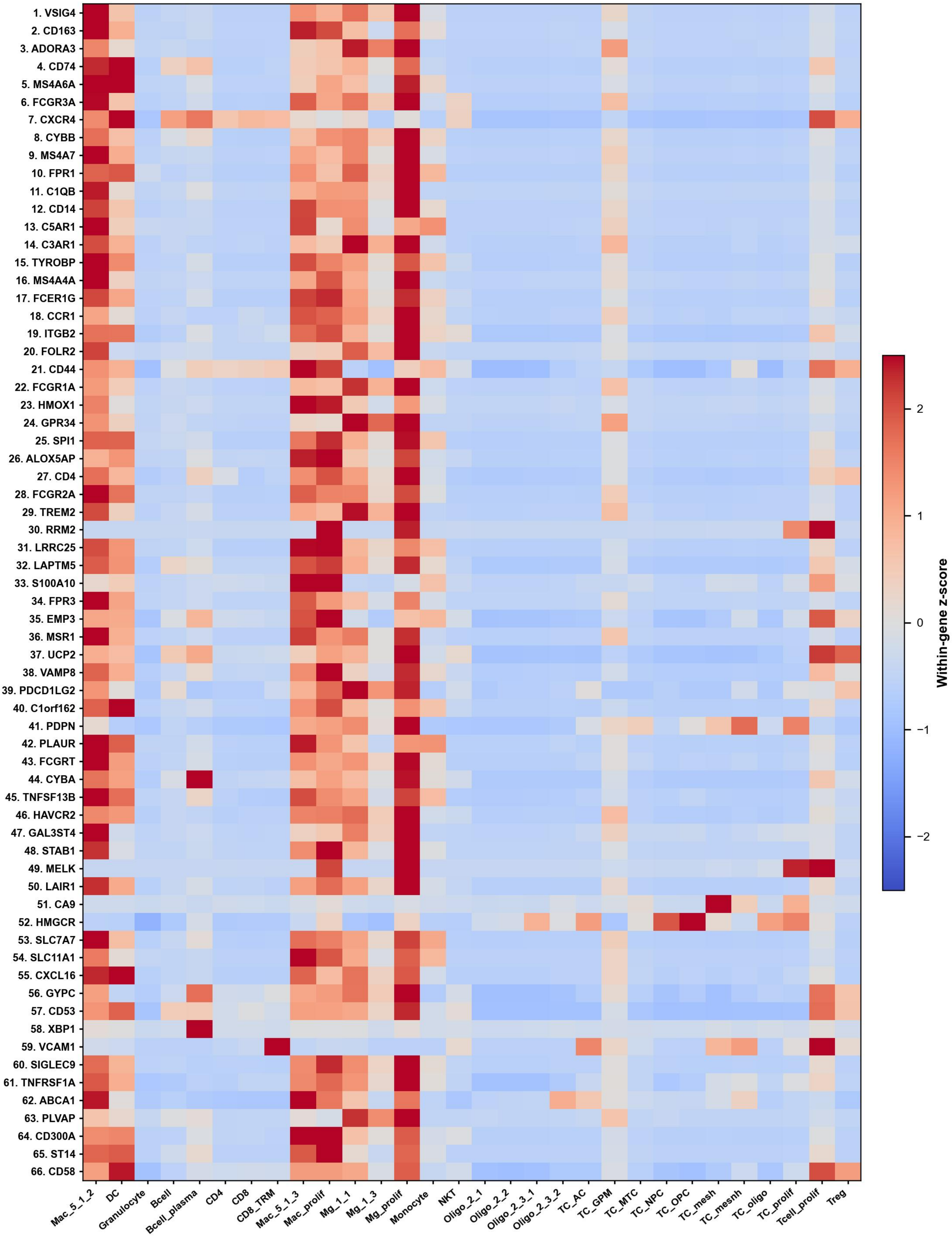

### Part 1: Single-Cell Population Expression — Candidates 67–132 of 132

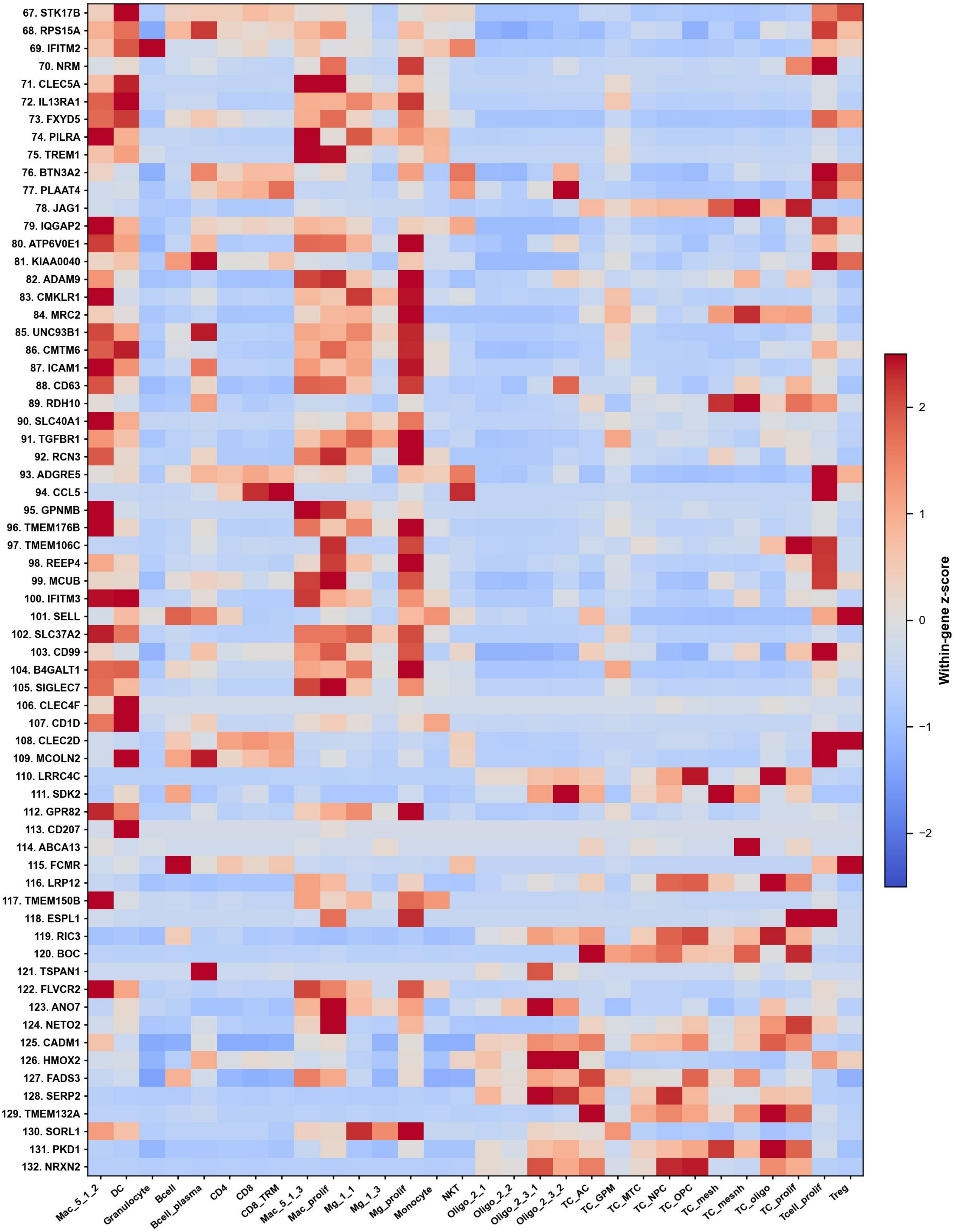

### Part 2: Spatial Visium Tissue Expression — Candidates 1–24 of 132

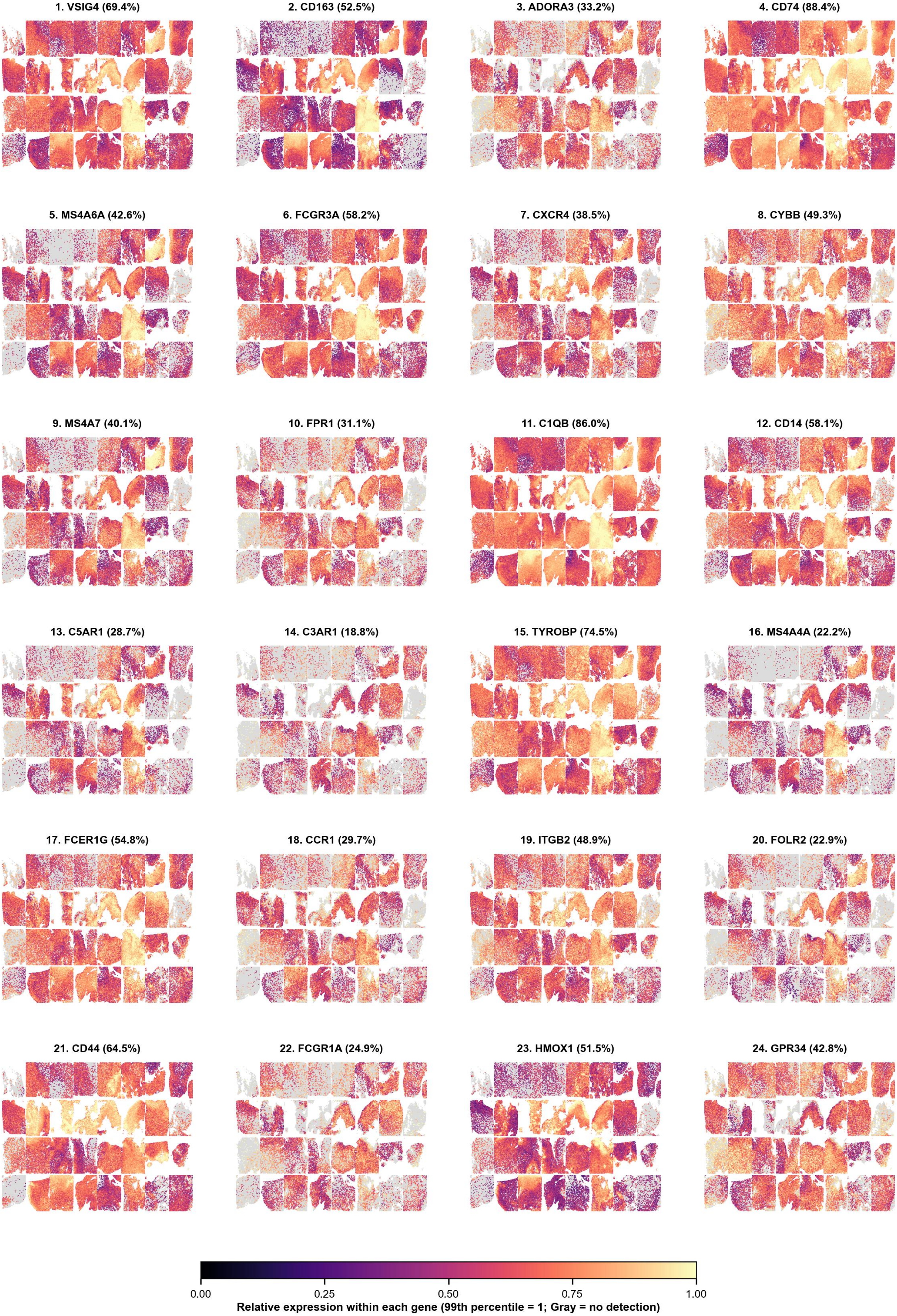

### Part 2: Spatial Visium Tissue Expression — Candidates 25–48 of 132

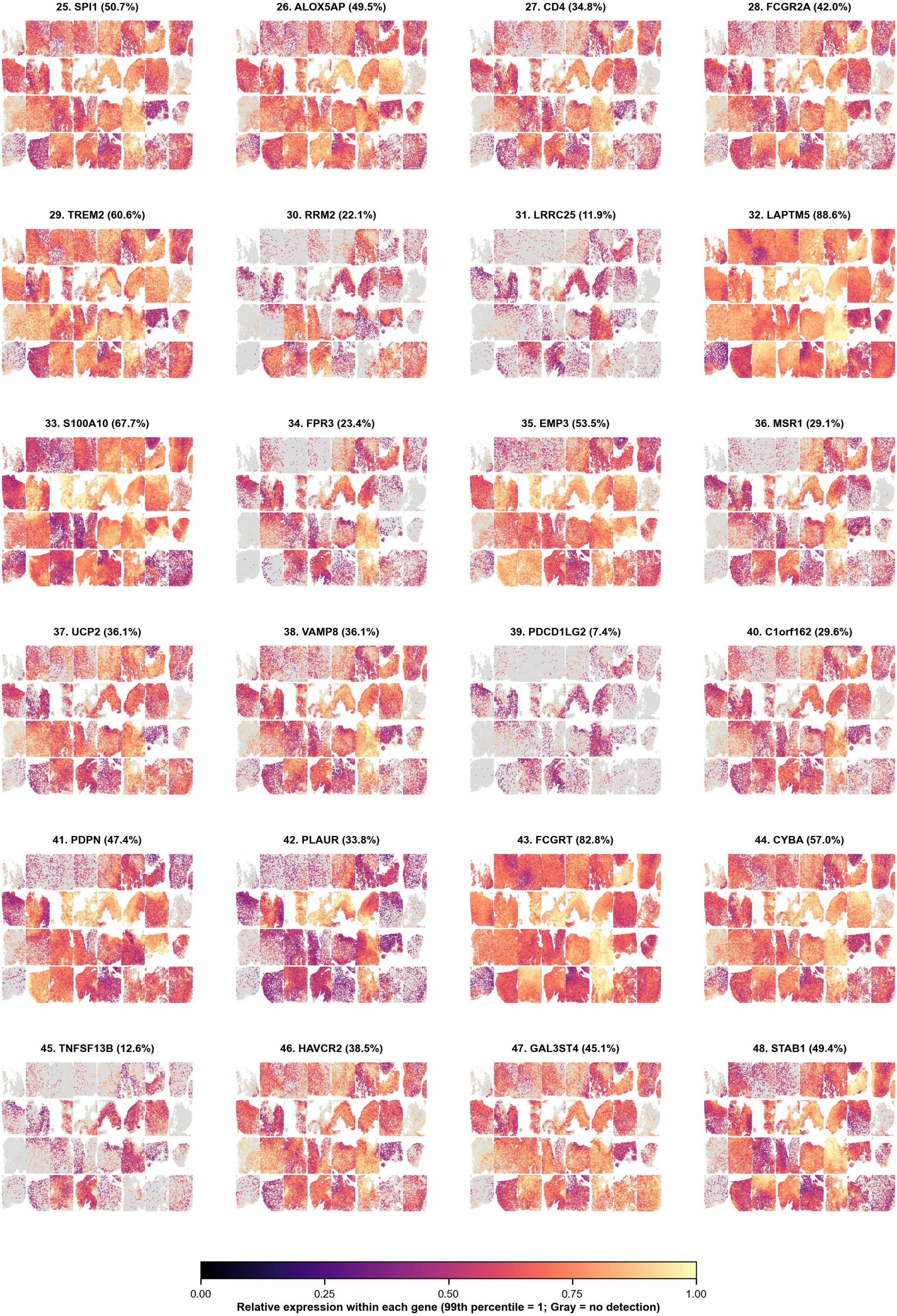

### Part 2: Spatial Visium Tissue Expression — Candidates 49–72 of 132

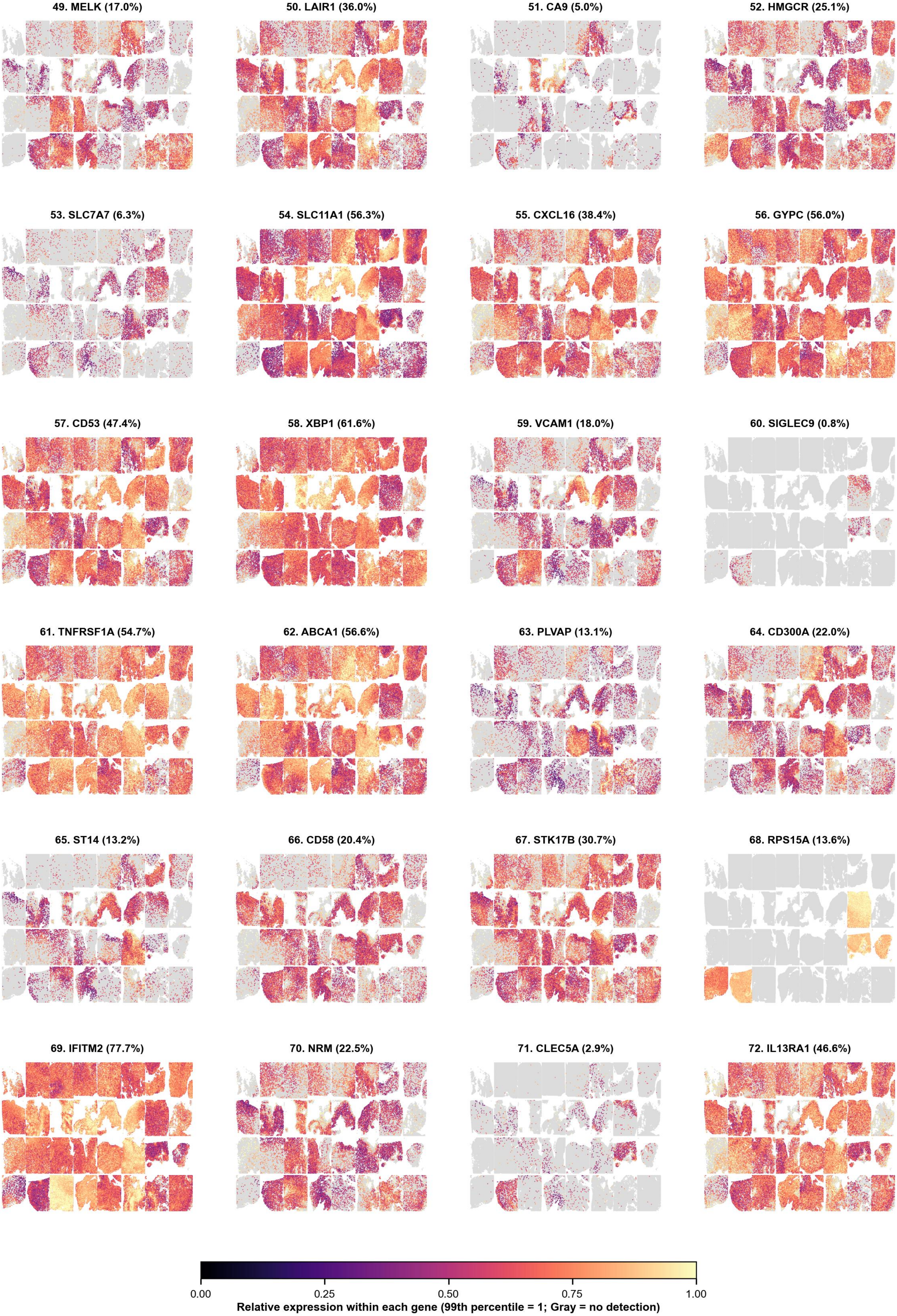

### Part 2: Spatial Visium Tissue Expression — Candidates 73–96 of 132

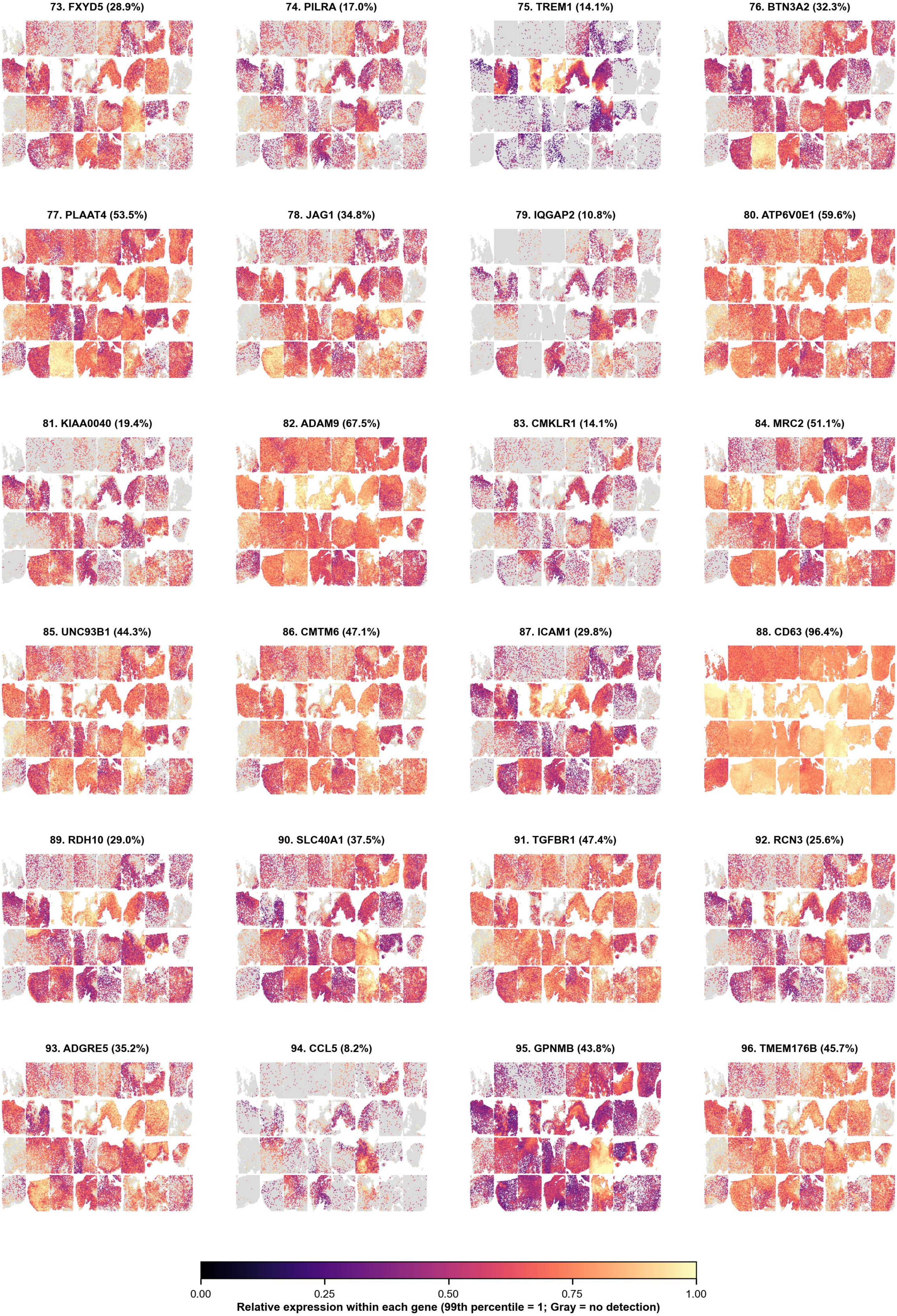

### Part 2: Spatial Visium Tissue Expression — Candidates 97–120 of 132

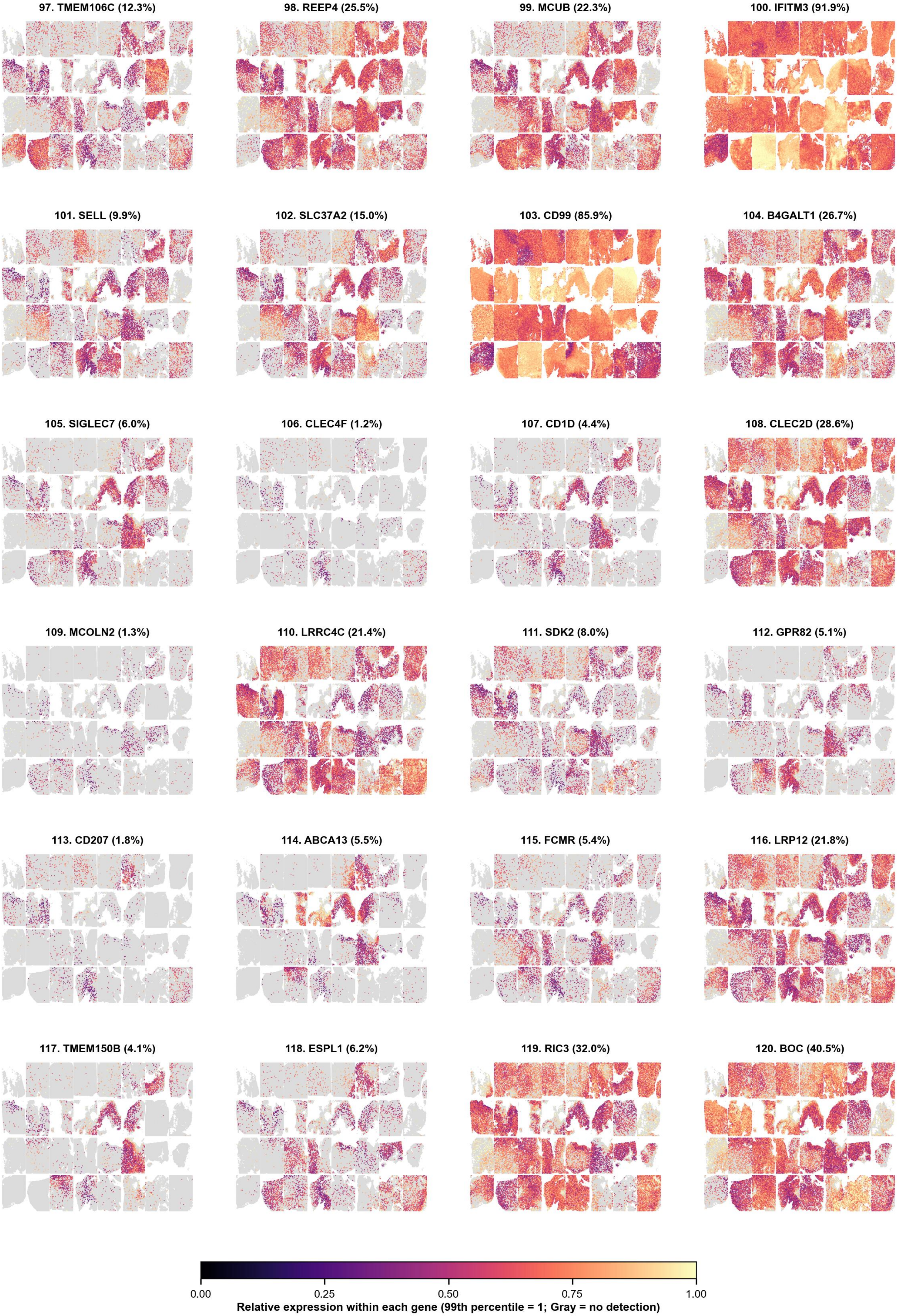

### Part 2: Spatial Visium Tissue Expression — Candidates 121–132 of 132

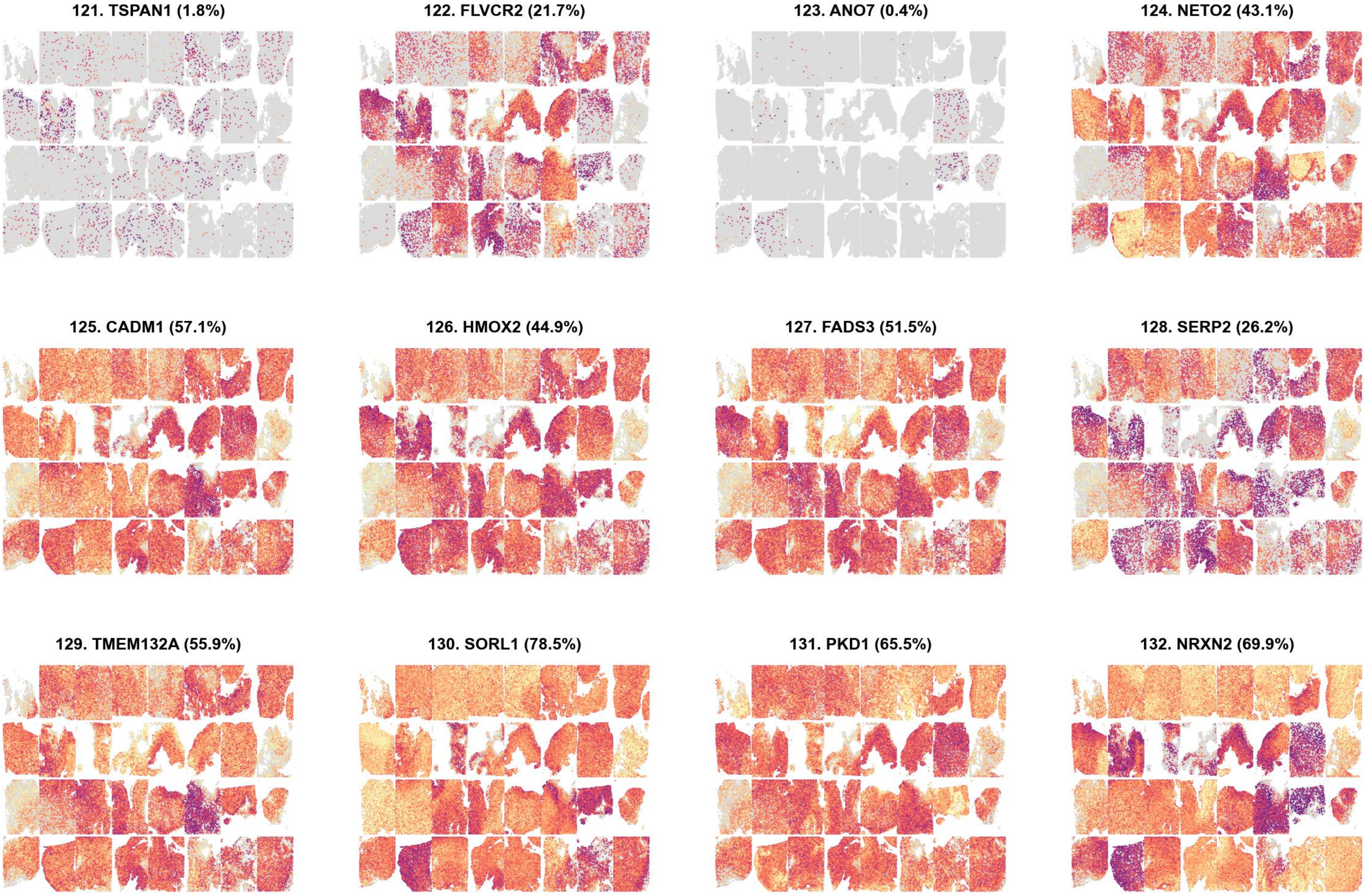


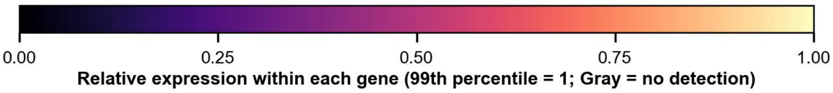
